# Revealing the hidden proteome with AlphaNovo

**DOI:** 10.64898/2026.12.17.774742

**Authors:** Mikhail Lebedev, Philip Hartout, Hanjun Lee, Maria Wahle, Tomáš Jelínek, Peter V. Treit, Michael Baggio Lorenz, Lukas T. Henneberg, Mohamed Kotb, Kathrin Korff, Anton M. Schüle, Georg Wallmann, Paolo Pellizzoni, Dexiong Chen, Johannes B. Müller-Reif, Stephen J. Elledge, Karsten Borgwardt, Matthias Mann

## Abstract

Proteins carry out most functions of life, but their abundance, modifications and processing cannot be read from genes alone. Mass spectrometry-based proteomics measures them by matching peptide spectra to a reference database [1]. Yet, more than half of spectra typically remain unidentified [2], partly because reference databases omit sequence diversity. Here we introduce AlphaNovo, a discovery engine coupling de novo sequencing to database search and expanding the database with peptides that the reference cannot explain. It doubles recall on non-tryptic peptides compared with current models [3–6], with more than eightfold improvement among high-confidence peptide–spectrum matches, and state-of-the-art performance on modified and tryptic peptides. In plasma, AlphaNovo more than triples distinct peptide identifications compared with standard workflows, revealing protein variants and antibody peptides supported by donor B-cell repertoires. In gut metaproteomics, it adds a third more distinct peptides to a catalogue search, including microbial and dietary sequences. In immunopeptidomes of tumour cell lines with few mutation-derived neoantigens, AlphaNovo discovers non-canonical peptides, 34 of which form HLA-I complexes in an orthogonal assay. AlphaNovo unlocks sequences beyond the reference in routine proteomics measurements, from personal antibody repertoires to tumour-presented candidate targets for vaccines and T-cell therapies.

## Introduction

In mass spectrometry-based proteomics, database search enables large-scale identification but cannot recover a sequence absent from its candidate space, leaving opportunities for biological discovery untapped [1, 7–9]. We call such unidentified sequences the hidden proteome. For example, antibody repertoires are shaped by recombination and somatic hypermutation [10], so they cannot be fully captured by conventional protein databases. Similarly, the gut harbours thousands of microbial species [11] whose proteins can be outside commonly used catalogues. Finally, in tumours, human leukocyte antigen class I (HLA-I) presents peptides translated from outside annotated open reading frames [12, 13]. In all three cases, specialized databases may capture these sequences, but building them requires additional experiments.

De novo sequencing avoids this requirement by inferring peptide sequences directly from fragmentation spectra. Spectrum-graph methods, neural networks and transformers have improved prediction accuracy [3, 4, 14, 15], and training on more peptides and modifications has extended their applicability [16–18]. Despite this progress, the application of de novo sequencing has been limited. Current models still fail to correctly sequence a substantial fraction of non-tryptic and modified peptides, limiting their use in immunopeptidomics, clinical proteomics and environmental metaproteomics [4, 17]. Even when a prediction is correct, claiming it as novel requires that the same spectrum is not explained by a reference sequence. Missing fragment ions can make a seemingly novel peptide prediction indistinguishable from a reference peptide [19], and masking low-confidence positions [20] relies on model confidence rather than on whether observed fragments distinguish the two.

AlphaNovo addresses these limitations in three distinct phases. First, it sequences each spectrum with a transformer-based model that outperforms existing tools on tryptic, non-tryptic, phospho-enriched and HLA peptide benchmarks. Second, it selectively adds novel peptides to the search database (Fig. 1). Third, this expanded search space is used within established search engines to identify and quantify those peptides. We then return to the three settings above, where expanding the reference proteome reveals the hidden proteome by recovering antibody, microbial and non-canonical HLA-I peptides.

**Fig. 1.**
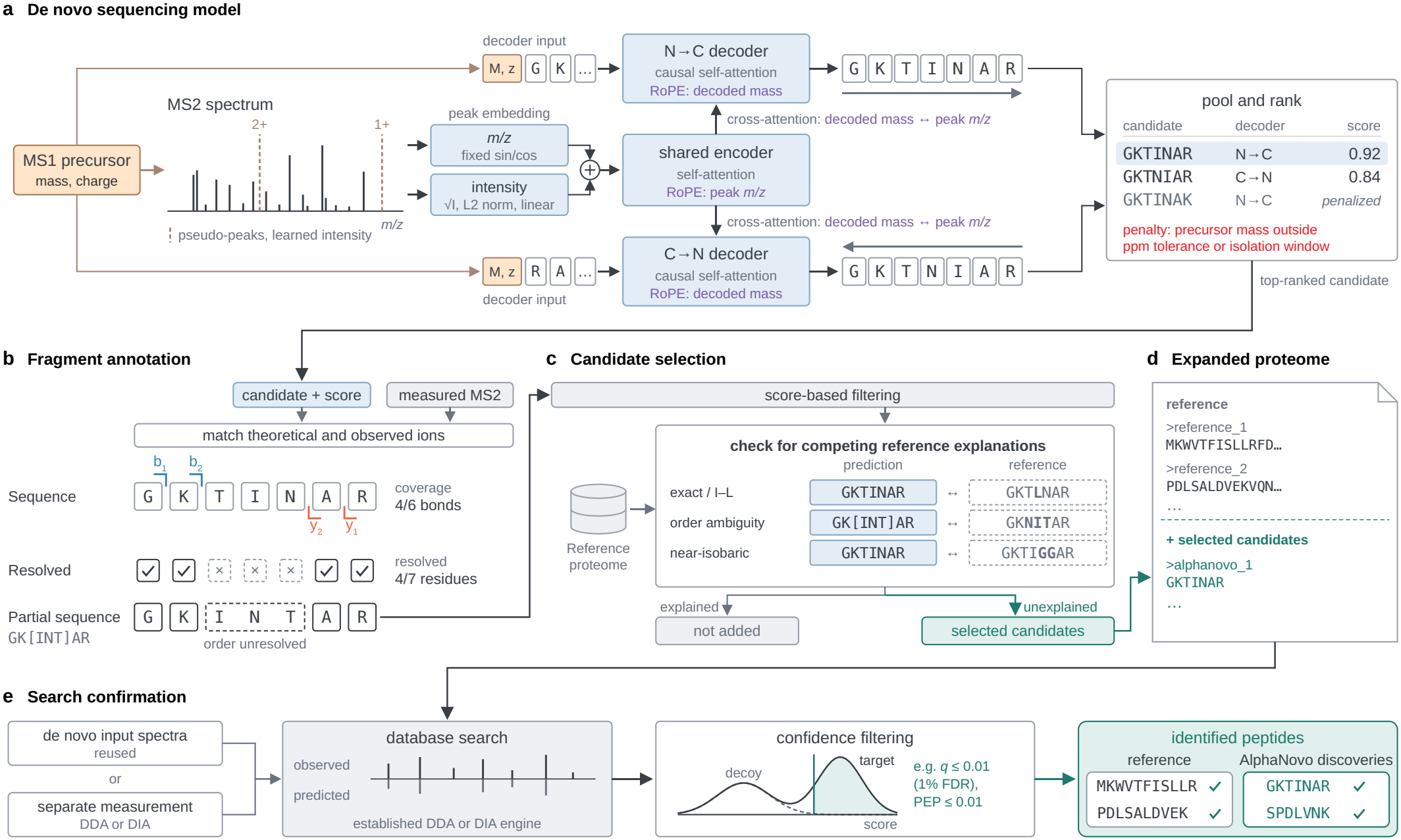
Overview of AlphaNovo’s discovery engine. **a**, A shared encoder embeds fragment peaks with virtual precursor pseudo-peaks, and two decoders generate candidates from the N and C termini of the peptide; attention uses peak *m*/ *z* and cumulative residue mass as rotary position coordinates (RoPE). Candidates are ranked by confidence, with a penalty for precursor mismatch. **b**, Fragment annotation of candidates identifies unresolved regions lacking spectral evidence, kept as an unordered multiset (brackets). **c**, High-confidence candidates are screened against the reference proteome, and a candidate is considered novel only if no reference sequence explains it exactly, allowing for I/L equivalence, reordering of unresolved residues and near-isobaric substitutions. **d**, Candidates that pass the filters in **c** are appended to the reference proteome. **e**, Established search engines evaluate the expanded database under analysis-specific confidence filters (Methods).

## Results

### Enabling peptide discovery

AlphaNovo encodes tandem mass spectra with a shared transformer encoder [3, 4] and generates peptides with separate N-to-C and C-to-N decoders [21] (Fig. 1a). Precursor pseudo-peaks are concatenated to the MS2 and passed to the encoder. Mass-based rotary positional embeddings (RoPE) [22] make attention sensitive to mass differences; auxiliary fragment-annotation and residue-composition objectives guide training. Candidates from both directions are pooled and ranked by sequence confidence and agreement with the precursor mass or recorded isolation window (Supplementary Fig. S1). Training and inference ablations show the large contribution of training corpus diversity derived from MetaPTCM [23]. Further gains come from model components like mass-based RoPE, retaining 800 peaks, and inference-time strategies like using an isolation-window based precursor tolerance, not removing low intensity peaks, and decoding in both directions (Supplementary Fig. S2; Methods).

Conventional search engines report peptides as identifications at a controlled false discovery rate (FDR), whereas de novo models assign each spectrum a confidence score with no associated error rate. Because the error rate at a given score varies between acquisitions, during benchmarking we follow InstaNovo [4] and compare predictions with a preliminary database search of each acquisition; the fraction of disagreeing predictions above a score cutoff is a pseudo-FDR, as it is measured only on spectra that the reference explains. All applications used the confidence head, which estimates the probability that each prediction is correct (Supplementary Fig. S3b), and accepted predictions in each acquisition while their mean estimated error stayed at or below 5% (Methods).

However, confidence filtering alone does not determine whether peptides are novel, because missing fragments or isobaric residue combinations can make predictions compatible with spectra already explained by reference peptides. Such predictions need to be considered as part of the reference search space to avoid inflating discovery yield. To address this, AlphaNovo annotates MS2 fragments associated with each prediction and represents unresolved segments as amino acid multisets (bags), preserving predicted composition without asserting residue order (Fig. 1b). Additionally, reference screening discards exact, order-ambiguous and near-isobaric matches against canonical and contaminant sequences (Fig. 1c; Supplementary Tables S3 and S21).

Finally, candidates from data-dependent acquisition (DDA) spectra that pass are appended to the reference database of established DDA and data-independent acquisition (DIA) search engines, where they must pass the same q-value and posterior error probability (PEP) thresholds as reference peptides (Fig. 1d,e; Methods). We refer to peptides identified only through these appended candidates as novel peptides. AlphaNovo also adds predicted reference peptides that are missing from the original spectral library because of the digestion settings or HLA-binding filters, so that the search can identify them. Together, the novel candidates and these reference peptides expand the searched peptidoform space by less than 1% in each of the three applications presented below (Supplementary Methods S1.10). Across these applications, 94.8–98.3% of novel DDA identifications came from unassigned spectra, and at most 1.38% of reference-identified spectra switched sequence (Supplementary Table S4).

### Sequencing accuracy across regimes

To evaluate sequencing accuracy across cleavage and modification regimes, we constructed a four-species benchmark with separate non-tryptic, phospho-enriched and tryptic test sets. All benchmark peptides and acquisition runs in Fig. 2 were withheld from training, and no evaluated backbone occurs in the training corpus, although close relatives do (Methods; Supplementary Fig. S11 and Supplementary Table S7). We compared AlphaNovo with 10 published models using released weights and recommended inference settings on the same spectra (Fig. 2a,b).

**Fig. 2.**
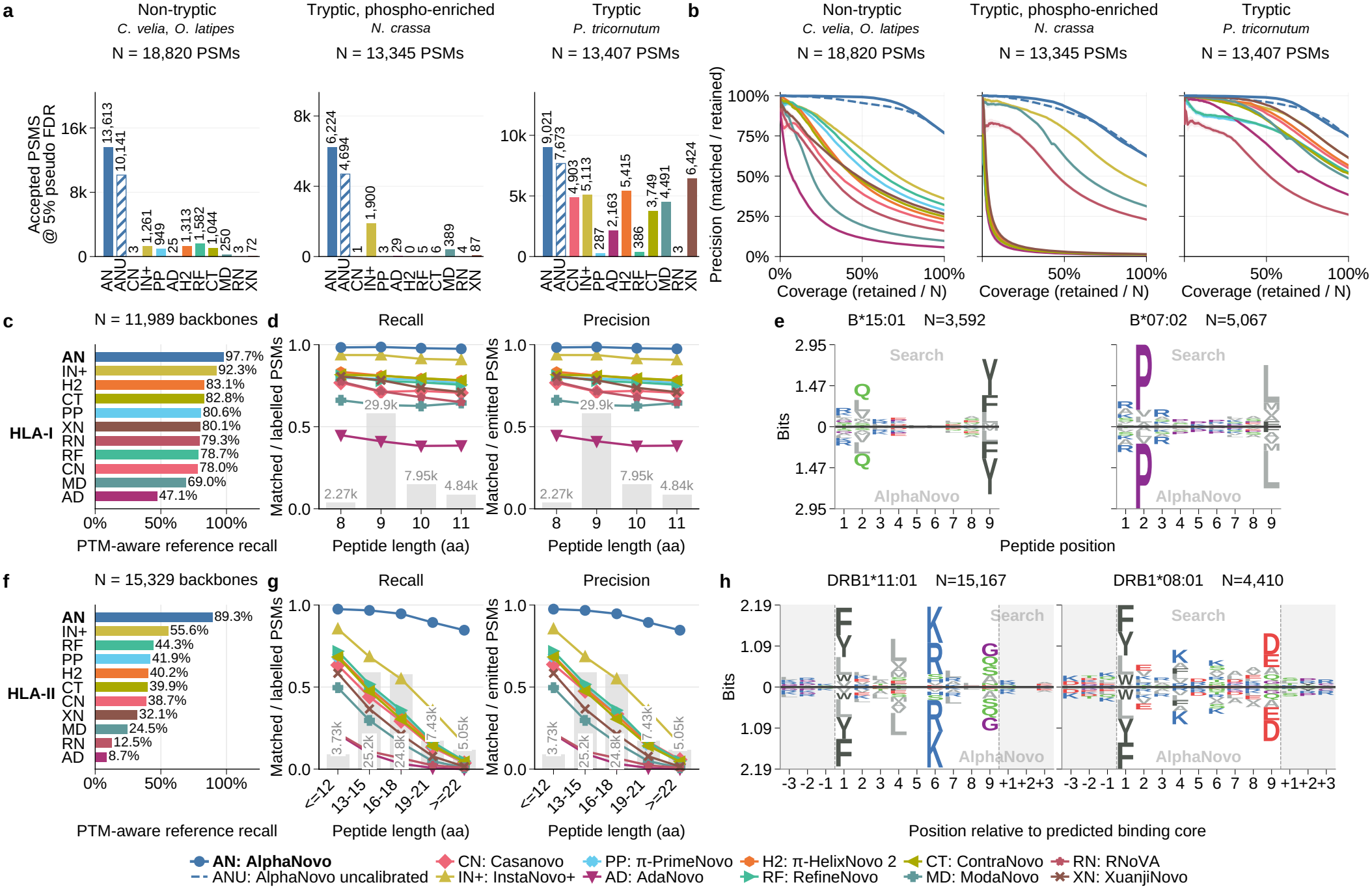
AlphaNovo leads across data regimes and in HLA de novo sequencing tasks. **a**,**b**, AlphaNovo and 10 published models on the four-species hold-out dataset; *N* , reference peptide–spectrum matches (PSMs). AN ranks predictions by the calibrated confidence head; ANU (hatched in **a**, dashed in **b**) by the uncalibrated beam score. **a**, Accepted PSMs at ≤ 5% empirical pseudo-FDR [4]. **b**, Precision–coverage curves across score thresholds. Shading shows pointwise 95% intervals from 5,000 PSM bootstraps. **c–h**, HLA class I (**c–e**) and class II (**f–h**) ligands from the held-out PXD006939 project. **c**,**f**, Peptide recall; class I, lengths 8–11 (*N* = 11,989); class II, all lengths (*N* = 15,329). **d**,**g**, PSM recall (matched/labelled) and precision (matched/emitted) by length; grey bars show labelled PSM counts. **e**,**h**, PSM-weighted motifs from paired search (top) and AlphaNovo (bottom) observations passing length, binding and core-alignment filters, without requiring sequence identity; *N* , retained pairs. Class I (**e**) shows nine-residue ligands; class II (**h**) shows nine-residue binding cores with up to three shaded flanking residues per side. Isoleucine is shown as leucine.

To test both accuracy and whether models rank correct predictions above incorrect ones, we counted the peptide–spectrum matches (PSMs) each model accepted at a 5% error rate using the database search results as a ground truth. Using this procedure, AlphaNovo accepted 8.6-fold more non-tryptic PSMs than the next-best model, RefineNovo (13,613 versus 1,582). It also accepted 3.3-fold more phospho-enriched PSMs than InstaNovo+ (6,224 versus 1,900) and 1.4-fold more tryptic PSMs than XuanjiNovo (9,021 versus 6,424), the next-best models in these regimes. AlphaNovo led across score thresholds in all three regimes (Fig. 2b and Supplementary Fig. S7), with recall and precision without a score cutoff shown in Supplementary Fig. S6. AlphaNovo was also the fastest model, processing 262 spectra per second on one H100 GPU, 74% more than the next-fastest model at optimal batch sizes, and 1,063 spectra per second with one beam per decoder at a recall cost of 0.2–0.4 percentage points (Supplementary Fig. S5).

AlphaNovo can predict 87 peptide modification types across 17 amino acids and both termini, compared with 4–12 for the other models that use a fixed modification vocabulary (Supplementary Table S6 and Supplementary Data 4). We evaluated 58 unique modifications with at least 200 labelled spectra each, of which the other fixed-vocabulary models could represent at most 11 (ModaNovo; Supplementary Figs. S8 and S9). AlphaNovo achieved a median peptide recall of 68.9% across these types and exceeded the best competing model for every type by a median of 52.1 percentage points (range 4.4–90.4), including RNoVA, which infers modifications from the data rather than using a fixed vocabulary. Recall correlated with each type’s training spectrum and backbone counts (Supplementary Fig. S10).

HLA class I and class II ligands are not restricted to tryptic cleavage sites and can include products of non-canonical translation [24, 25]. We therefore benchmarked AlphaNovo on HLA ligands from PXD006939 (Fig. 2c–h). AlphaNovo recovered 97.7% of distinct search-identified class I backbones of length 8–11 and 89.3% of class II backbones, compared with 92.3% and 55.6% for InstaNovo+, the next-best model in both classes (Fig. 2c,f). Predicted sequences preserved allele-specific motifs among the retained paired observations of class I and class II alleles (weighted Spearman *ρ* = 0.99–1.00; Fig. 2e,h).

On the nine-species benchmark, AlphaNovo achieved the highest peptide recall, although there is substantial overlap with the training set (Supplementary Fig. S12). AlphaNovo also led the ProteoBench DDA-HCD benchmark [26] in peptide mass recall and area under the precision–coverage curve (Supplementary Fig. S13 and Supplementary Table S8). In both benchmarks, leakage could not be prevented, as doing so only left low quality spectra.

### Entrapment analysis and DIA evidence

AlphaNovo expands the search space with candidates predicted from the sample, raising the question of whether the search engines’ nominal 1% false discovery rate (FDR) also holds for the added candidates. For each of nine tryptically digested species, we accepted DDA candidates at 5% predicted error from the confidence head described above, then evaluated them in the paired DIA acquisition (Methods). We estimated the false discovery proportion (FDP) among additional identifications by adding, as ordinary targets, a comparable number of entrapment sequences that resemble the candidates but are expected to be absent from the sample, and applying the combined estimator of Wen et al. [27] (Fig. 3a–e). *Foreign* entrapment peptides were score-matched AlphaNovo predictions from another species; *shuffled* entrapment peptides permuted each candidate’s residues, preserving composition, length and C terminus to give a control of equal precursor mass (Methods).

**Fig. 3.**
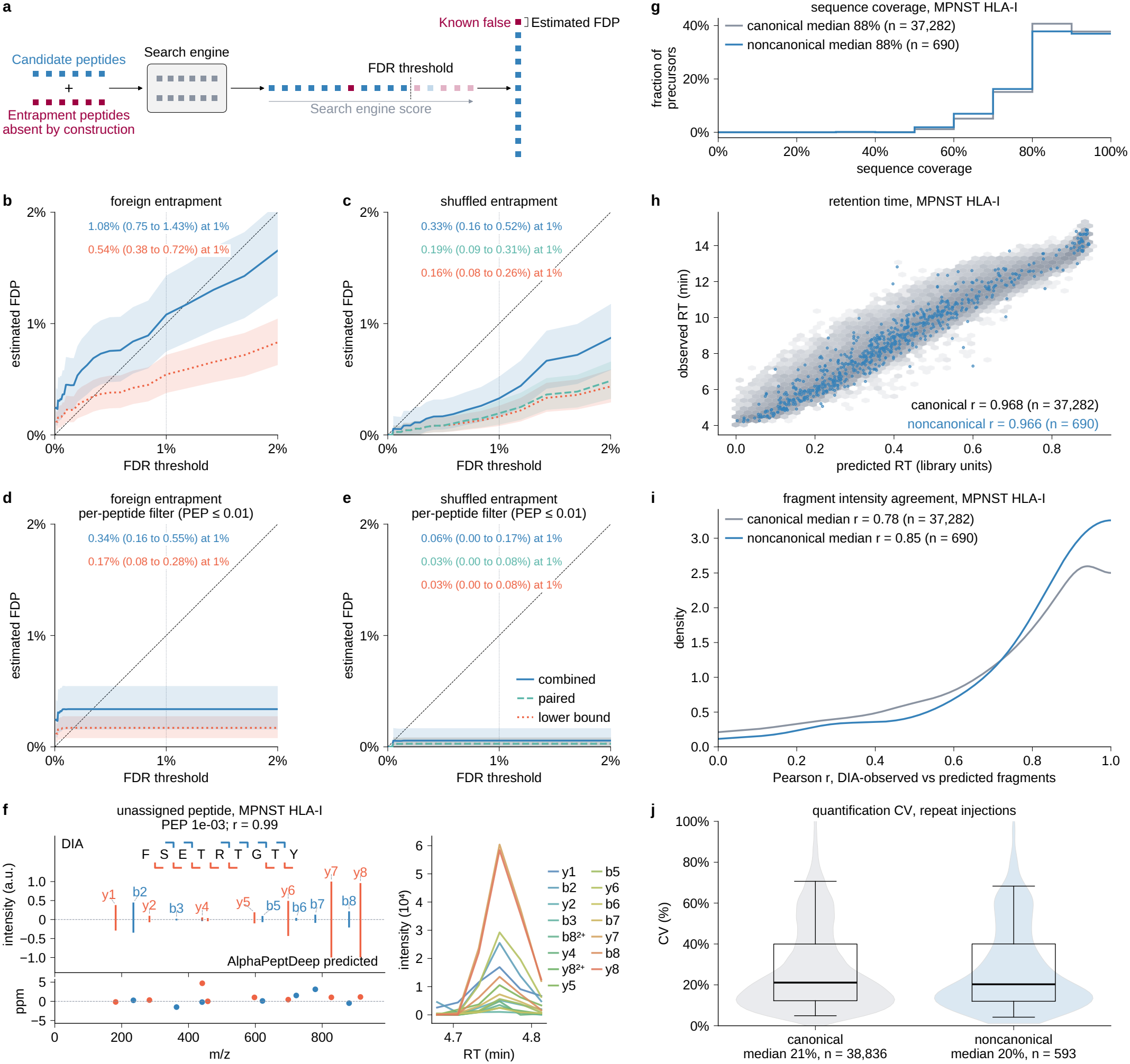
Search engine entrapment analysis and DIA evidence for novel AlphaNovo identifications. **a**, For every AlphaNovo candidate not mapping to the reference, we generate an entrapment sequence entering the target search space to estimate the false discovery proportion (FDP). **b**,**c**, Foreign and shuffled entrapment estimates, averaged over nine separate species searched with DIA-NN [9]. Shaded bands show 95% within-search bootstrap intervals of the mean over the nine searches, with the limits at 1% in parentheses (Methods). Combined, paired and lower-bound estimates follow Wen et al. [27]. Paired estimates use the shuffled candidate–control pairs (**c**,**e**). **d**,**e**, The same evaluation with precursor detections also filtered at posterior error probability (PEP) ≤ 0.01. Dashed diagonals indicate equality with the nominal threshold, and vertical dotted lines mark 1%. **f**, DIA evidence for FSETRTGTY (2+): fragment intensities mirrored against AlphaPeptDeep predictions, fragment mass errors and co-elution. **g–j**, The 23 MPNST DIA runs and peptide populations of Fig. 6, retained at PEP ≤ 0.01 and length ≥ 9 (*n* = 690 non-canonical and 37,282 canonical precursors in **g–i**). **g**, Backbone coverage per precursor. **h**, Median observed retention time across accepted runs versus the library prediction. **i**, Kernel density of Pearson correlation (*r*) between predicted and observed fragment intensities. **j**, Coefficient of variation (CV) of normalized precursor quantity across at least three runs within a cell-line and treatment condition (*n* = 593 non-canonical and 38,836 canonical precursor–condition combinations). Violins show distributions and boxes show medians and interquartile ranges, with whiskers at the 5th and 95th percentiles.

At the nominal 1% FDR threshold, DIA-NN searches gave mean combined FDP estimates of 1.08% for foreign and 0.33% for shuffled entrapment. FragPipe searches of the same DDA runs used to predict the candidates gave corresponding estimates of 0.50% and 0.67% at 1% peptide FDR. Individual species exceeded the nominal threshold in both acquisition modes, as expected when q-value thresholds apply to the whole accepted set, where many confident identifications can admit weak additions (Methods; Supplementary Tables S9 and S10). We therefore applied an additional filter based on each detection’s estimated error, namely posterior error probability (PEP) ≤ 0.01 in DIA and PSM probability ≥ 0.99 in DDA. Filtering reduced the foreign and shuffled estimates to 0.34% and 0.06% in DIA, retaining 96% of additional identifications (Supplementary Fig. S14), and to 0.003% and 0.02% in DDA, retaining 97% (Supplementary Fig. S15). In both modes, a single per-detection filter kept estimated error well below 1% at the cost of around 4% of identifications; we apply it in the applications below. Each application search also contained a paired shuffled entrapment control for each eligible appended candidate (Methods), and after PEP filtering the combined FDP estimate for appended candidates was 0% in the plasma, stool and malignant peripheral nerve sheath tumour (MPNST) searches (Supplementary Tables S11 and S12; Supplementary Data 1). Estimates for the reference peptides that AlphaNovo added to the library are in Supplementary Methods S3.1.

For the retained MPNST identifications (Fig. 6), novel and reference peptides had the same median backbone coverage (88%) and similar median replicate coefficients of variation (20% and 21%), and their retention times and fragment intensities agreed with library predictions (Fig. 3f–j). Overall, these findings show that novel identifications from AlphaNovo have similar PSM quality metrics to reference identifications.

### AlphaNovo uncovers plasma antibodies

Around 76% of the 247 million tandem mass spectra searched in the 2021 Human Plasma PeptideAtlas lacked peptide assignments [28]; these unassigned spectra are hypothesized to reflect unexpected post-translational modifications or antibody sequences missing from reference databases, such as those of serum antibodies [29]. To elucidate the nature of plasma-derived spectra, we applied AlphaNovo to neat plasma (unenriched and unfractionated) from 18 healthy donors.

More than half of the tandem mass spectra from the 18 DDA runs (55.7%) contained a ladder of at least seven fragment peaks spaced by amino acid masses, indicating peptide fragmentation; adding AlphaNovo candidates from the same runs to the human UniProt and contaminant reference increased the fraction of these spectra with an accepted match 1.8-fold, from 13.8% to 25.2% (Supplementary Table S14).

In the paired DIA runs, adding DDA-derived AlphaNovo candidates selected at 5% predicted error to the reference increased the number of distinct peptides 3.6-fold (Fig. 4a). Among these peptides, 42% matched reference entries, including 1,954 non-tryptic or modified peptides that the original spectral library lacked (Fig. 4a; Supplementary Data 1). Of the 8,307 peptides attributed to AlphaNovo, 65% matched antibody sequences directly, mostly B-cell receptor (BCR) sequences from the donors, and 42 matched other human proteins in NCBI (Fig. 4b). AlphaNovo also discovered 63 peptides from benign variants and isoforms of reference proteins, for example variants of SERPINA1, transferrin and apolipoprotein A-IV (Fig. 4b).

**Fig. 4.**
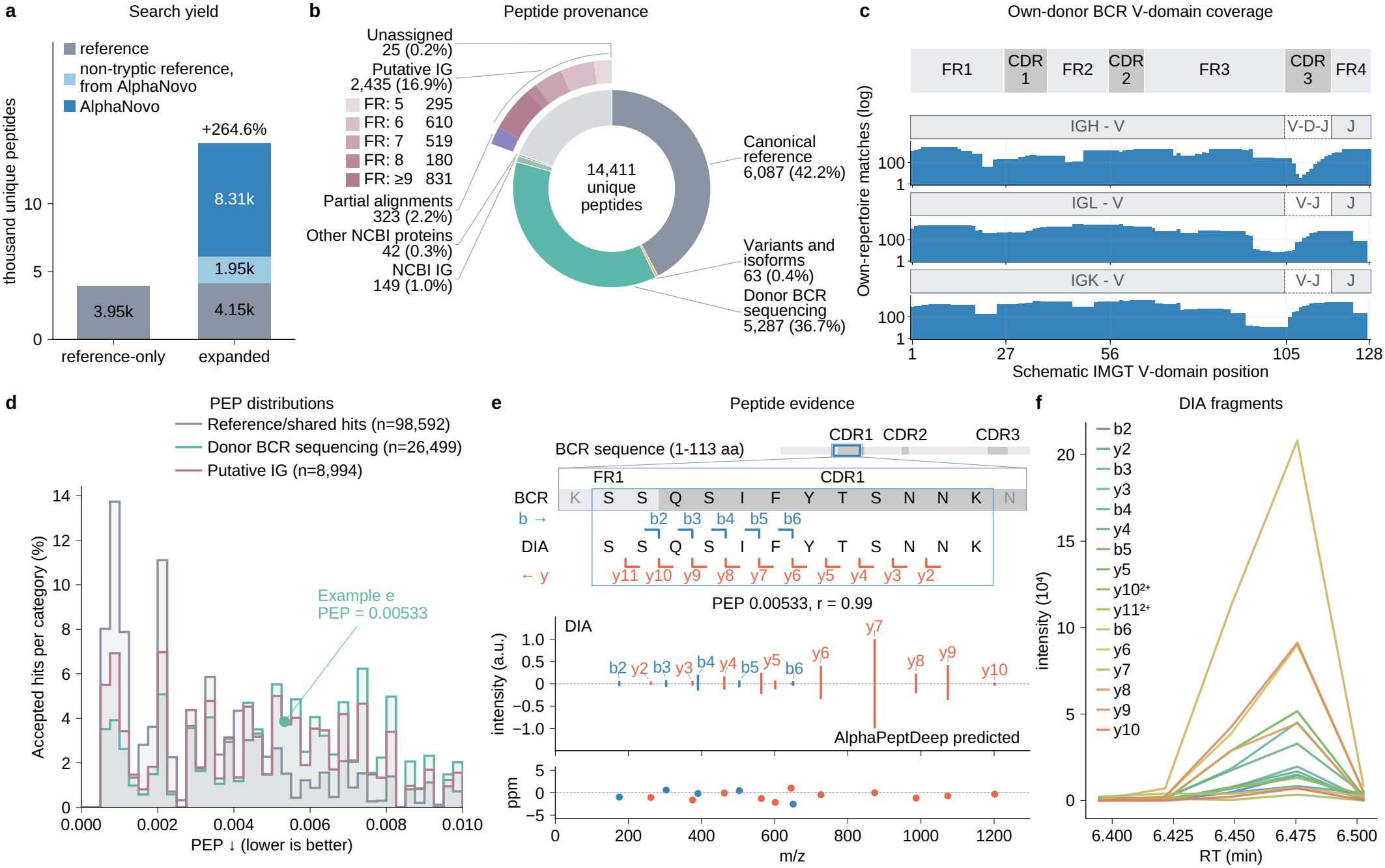
AlphaNovo uncovers antibody peptides missing from plasma reference searches. **a**, Distinct peptides across 18 donors, searched against human UniProt and contaminants with or without AlphaNovo candidates at q value and PEP ≤ 0.01 and length ≥9. Grey, reference or shared assignments; light blue, reference peptides identified only in non-tryptic or modified forms added by AlphaNovo; blue, assignments only to appended AlphaNovo entries. **b**, Source of the 14,411 peptides, each assigned to its first supported category. Inner sectors show direct matches to reference entries, recorded variants and isoforms of reference proteins, B-cell receptor (BCR) sequences from the 18 donors (Donor BCR sequencing) and NCBI human immunoglobulin (IG) or other proteins. Outer sectors show partial alignments to NCBI or UniRef90, putative IG peptides grouped by the largest number of resolved residues matching an antibody framework region (FR; 5 to ≥9), and unassigned peptides. **c**, Peptide matches to each donor’s own BCR repertoire, counted per schematic IMGT V-domain position for heavy (IGH), λ (IGL) and κ (IGK) chains. CDR, complementarity-determining region. **d**, PEP distributions of accepted observations by category, as percentages within each category. The marker shows an example near the median in **e**,**f. e**, SSQSIFYTSNNK from donor 17, spanning FR1 and CDR1 of an IGK chain: position and alignment in the donor’s BCR sequence with b and y ions (top), observed DIA fragment intensities mirrored against AlphaPeptDeep predictions (middle) and fragment mass errors from the same scan (bottom). **f**, Extracted-ion chromatograms of the co-eluting fragment ions in **e**.

For peptides without a direct match, we aligned them to NCBI and UniRef90 for partial sequence assignments. This resulted in 323 hits assigned to human immunoglobulins and other mammalian proteins, including fibrinogen and serum albumin (Supplementary Methods S4.2). After alignment, 2,460 peptides (17.1% of the total unique peptides) identified in the expanded DIA search remained unassigned.

We reasoned that plasma contains antibodies secreted by tissue-resident plasma cells, so sequencing circulating B cells captures only part of the secreted repertoire [10, 30]. We therefore examined these unassigned peptides for evidence of an antibody framework sequence. Of the 2,460 peptides still unassigned after alignment, 99.0% (2,435) shared at least five resolved residues with the relatively conserved antibody frameworks flanking complementarity-determining regions (CDRs), making antibodies a possible source for these peptides (Supplementary Fig. S16 and Supplementary Table S15). Short overlaps could also occur by chance, but 831 peptides (34.1%) matched at least nine resolved framework residues in the pooled donor repertoires or NCBI sequences (Fig. 4b), and shuffled peptides matched each donor’s own repertoire and NCBI framework regions at this threshold at only 1.78% of the observed rate (Supplementary Fig. S18 and Supplementary Table S16).

Peptides matching a donor’s own BCR repertoire mapped to variable regions of heavy chains and of κ and λ light chains, including the CDRs (Fig. 4c), at PEP similar to reference hits (Fig. 4d–f). Some peptides were detected in only one donor’s plasma and matched only that donor’s repertoire (Supplementary Fig. S17).

Adding AlphaNovo candidates to the reference yielded nearly five times as many distinct plasma peptides as adding pooled BCR sequences from all 18 donors (Supplementary Table S13), consistent with much of the secreted repertoire originating from IG-producing cells that blood draws do not sample [30].

### Expanding the gut metaproteome

Clustered gut protein catalogues such as UHGP-90 [11] can omit sequence variation, yet exhaustive catalogue searches can be intractable, while sample-specific databases require matched metagenomes or iterative searching [31, 32].

To test whether the additional identifications reproduce, we generated candidates from only 8 of 12 technical injections of one stool digest and counted unique novel peptides in the remaining four. In three splits, these candidates yielded 90.1–91.6% as many such peptides as candidates from all 12, compared with 90.5–91.4% repeat identification of held-out peptides in the pooled reference-only search (Fig. 5a). Most of the incomplete recovery is therefore consistent with stochastic DDA sampling between technical reinjections.

**Fig. 5.**
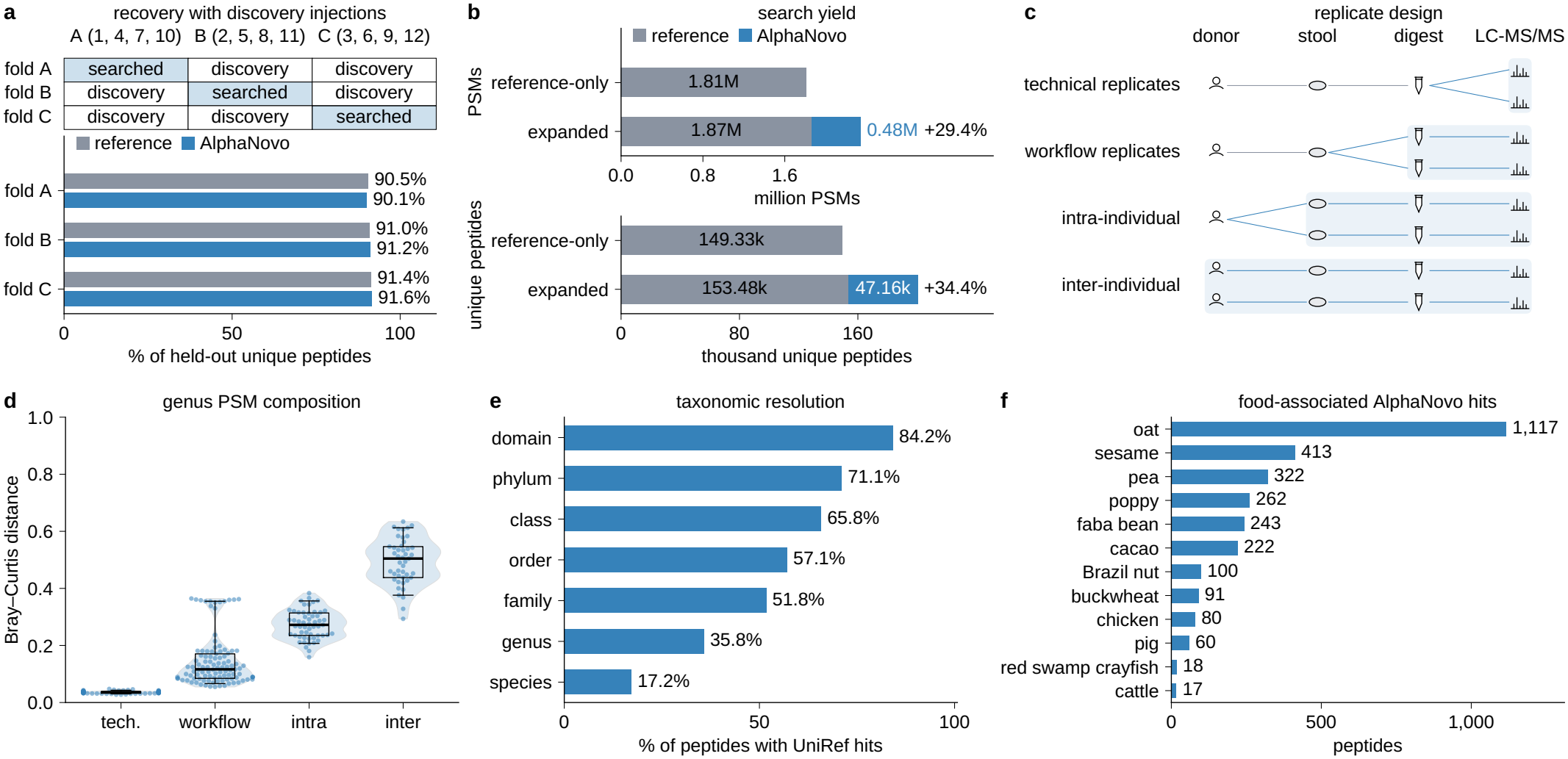
AlphaNovo consistently expands the observable gut metaproteome. **a**, In each of three folds, 4 of 12 technical replicates of one digest are searched against a proteome expanded with de novo candidates from the other eight. Blue bars show unique peptides assigned only to AlphaNovo in the four searched injections, as a percentage of those obtained when candidates come from all 12 injections. As a baseline for run-to-run technical noise, we show the percentage of re-identified unique peptides from the pooled reference-only search as grey bars. **b**, Accepted PSMs and unique peptides (distinct sequences after I/L normalization) across 48 runs searched with UHGP-90, human and contaminant protein databases and in the expanded search with AlphaNovo candidates appended. **c**, Replicate design: 12 technical replicates, 15 workflow replicates, 11 intra-individual and 10 inter-individual acquisitions. **d**, Pairwise Bray–Curtis distances between genus profiles within each series, normalized to each acquisition’s genus-assigned PSMs (16.7–28.9% of accepted PSMs). Points show acquisition pairs, violins show distributions and boxes show medians and interquartile ranges, with whiskers at the 5th and 95th percentiles. **e**, Percentage of 158,811 peptides with UniRef100 hits assigned at each resolution. **f**, The 12 species with the highest number of unique peptides derived from AlphaNovo entries among 16 food-associated species. Across the full curated set of food-associated taxa, AlphaNovo-derived peptides mapped to 66 plant species (3,704 peptides) and 23 animal species (229 peptides).

We then compared pooled searches of UHGP-90, human and contaminant proteins with and without AlphaNovo candidates across 48 stool DDA runs spanning technical reinjections, independent preparations, longitudinal sampling and different individuals (Fig. 5c). Supplementing the reference with AlphaNovo candidates increased accepted PSMs by 29.4% (1,810,891 to 2,343,579) and unique peptides by 34.4% (149,326 to 200,638; Fig. 5b). Genus-level PSM profiles in the expanded search differed little between technical reinjections (median Bray–Curtis distance 0.04) and diverged progressively across workflow replicates (0.12), longitudinal samples (0.27) and different individuals (0.50; Fig. 5d).

We mapped identified peptides to UniRef100 for taxonomic interpretation. Among 158,811 peptides with complete comparisons and valid taxonomic annotations, 35.8% and 17.2% resolved to genus and species, respectively (Fig. 5e). Within a manually curated subset of food-associated taxa, novel peptides mapped to 66 plant and 23 animal species, including 1,117 oat, 413 sesame and 80 chicken peptides (Fig. 5f). Novel peptides assigned at phylum level spanned 49 phyla, 597 genera and 788 species (Supplementary Fig. S19).

Of the 47,160 novel peptides in the expanded search, 31,798 (67.4%) matched a known protein sequence. Most of these (27,564) mapped to UniRef100 proteins but had no compatible match in the searched UHGP-90, human or contaminant references, so they come from known proteins missing from the searched catalogue. Clustering explains part of this loss: 9,189 novel peptides had an exact match in UHGP-100. Aligning each UHGP-100 protein carrying such a peptide with its UHGP-90 representative surfaced almost always a substitution, for 4,392 of them (47.8%; Supplementary Fig. S20c–e). Therefore, AlphaNovo’s additions in stool are mostly known sequences missing from the searched catalogue, either variants removed by clustering or food and microbial proteins outside its scope.

### Revealing non-canonical tumour peptides

Cancers with low or intermediate mutation burdens can offer fewer mutation-derived neoantigens and tend to respond less well to immune checkpoint blockade [33, 34]. Non-canonical antigens, including translation products of non-canonical ORFs, provide an alternative source of potential targets for cancer vaccines and T-cell therapies [12, 13]. MPNSTs can arise in patients with neurofibromatosis type 1 (NF1), a hereditary syndrome caused by germline loss-of-function variants in the *NF1* tumour suppressor gene, and generally exhibit low somatic mutation burdens [35]. We therefore examined HLA class I immunopeptidomes from four NF1-associated MPNST cell lines for non-canonical peptides.

In total, the AlphaNovo-extended DIA search identified 33,730 distinct peptides across MPNST cell lines and conditions, of which 32,910 (97.6%) mapped to the canonical human reference. Among remaining peptides, two S462 peptides matched firefly luciferase, uncovering an unannotated legacy reporter from a transduction more than a decade earlier that was absent from human references and cell-line records and confirmed only after aligning whole-genome sequencing reads to the plasmid. Peptides from other cell lines matched bacterial contaminants known from DNA and RNA sequencing [36, 37] or bovine proteins from the fetal bovine serum in the cell media. Excluding these 177 peptides left 643 candidate non-canonical peptides (Fig. 6a–d). Among those peptides, 340 matched annotated databases of non-canonical ORFs and 15 were explained by single-nucleotide variation detected by whole-genome sequencing of the corresponding cell line (Fig. 6a). The ORF-matched peptides included 102 from 98 ORFs in the GENCODE phase-1 Ribo-seq catalogue [25], whose translation is independently supported by ribosome profiling (Fig. 6b). Of the remaining 288 peptides, 59 matched a six-frame translation of the reference genome or a three-frame translation of annotated transcripts, compared with a mean of 7.8 in composition-preserving shuffled controls. The remaining 229 peptides lacked a source assignment (Supplementary Table S23). Genes assigned to canonical and non-canonical peptides had higher median RNA expression than the full set of expressed genes in the MPNST cell lines (Fig. 6e), as expected for peptides derived from transcribed loci.

**Fig. 6.**
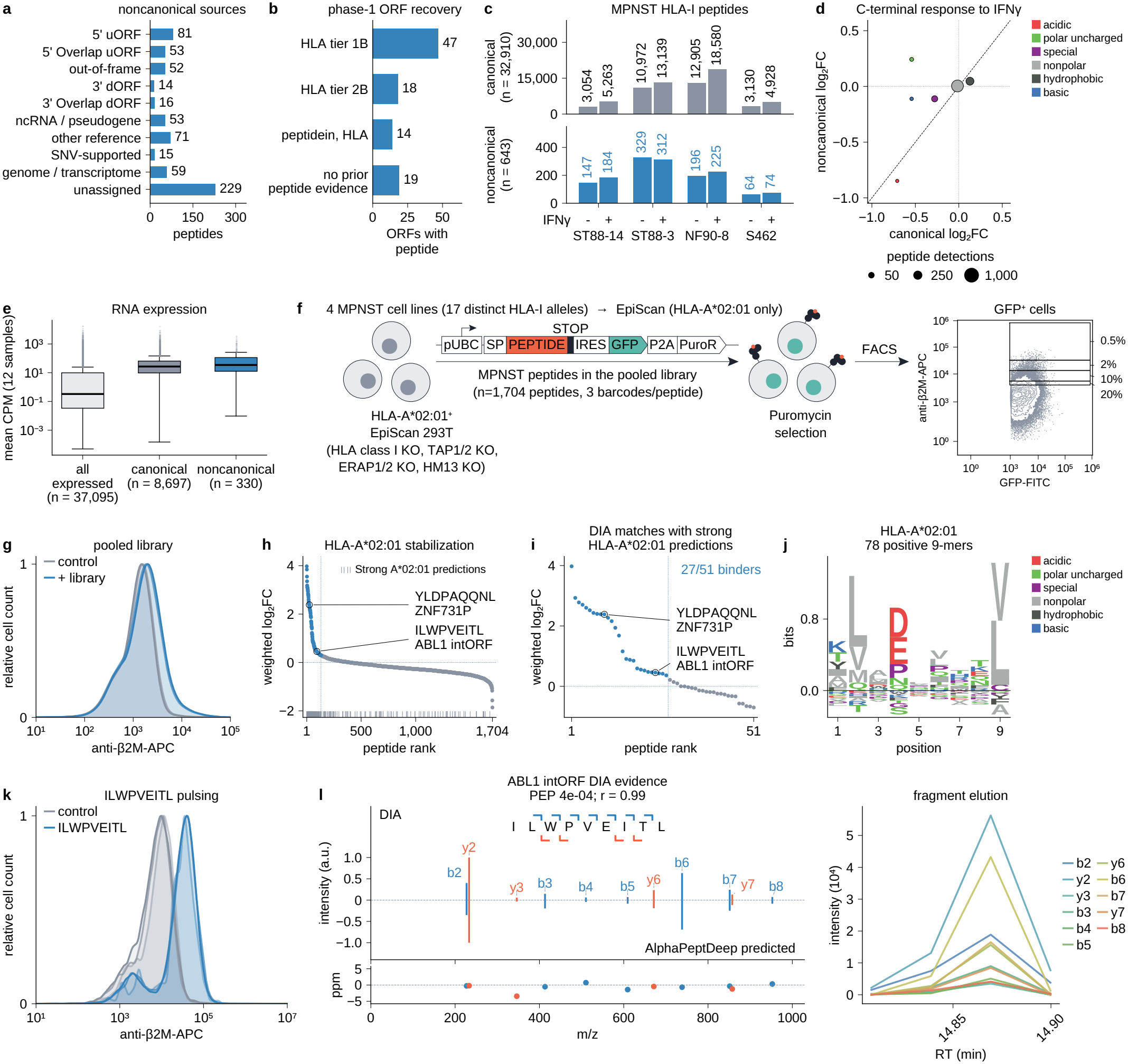
AlphaNovo expands the non-canonical tumour immunopeptidome. **a**, Source categories of 643 candidate non-canonical peptides. **b**, Matched GENCODE phase-1 Ribo-seq ORFs [25]. **c**, Canonical and non-canonical unique peptides per cell line without (−) and with (+) IFN-γ (100 ng/ml, 48 h). **d**, Changes in C-terminal residue type after IFN-γ treatment. Bubble size counts non-canonical peptide–condition detections across cell lines; dashed line, *y* = *x*. **e**, Mean RNA in counts per million (CPM) across MPNST cell lines for all expressed genes, canonical and source-assigned non-canonical peptide-producing genes. Boxes show medians and interquartile ranges, whiskers show the 1.5 interquartile ranges, and points show outliers. **f**, EpiScan [40] screen of peptides from an earlier AlphaNovo checkpoint. **g**, Surface β2-microglobulin (β2M) with and without library transduction. **h**, Of the 1,704 MPNST peptides screened, 131 were enriched in bins with high surface β2M. Ticks mark strong HLA-A*02:01 predictions (NetMHCpan eluted-ligand rank *<* 0.5%). **i**, EpiScan screen of 51 non-canonical peptides predicted as strong HLA-A*02:01 binders. In **h**,**i**, mean weighted log_2_ fold change (FC) across two biological replicates determines rank. Vertical lines separate hits (blue, mean *>* 0.3) from non-hits (grey). Open circles highlight `YLDPAQQNL` and `ILWPVEITL`. **j**, Logo plot of amino acid residues associated with 78 EpiScan 9-mer hits relative to pooled frequencies across all 1,704 peptides. **k**, Surface β2M after `ILWPVEITL` pulsing (100 µM, 24 h) versus untreated controls. Shading distinguishes biological replicates (two per condition in **g**, three in **k**). **l**, `ILWPVEITL` DIA fragment intensities compared with predictions, fragment mass errors and chromatograms. RT, retention time.

IFN-γ treatment increases surface HLA and induces alternative proteasomal catalytic subunits with distinct cleavage preferences, changing the peptides available for presentation [38]. To test whether AlphaNovo recovers these well-characterized effects when given no information about the treatment, we compared untreated and IFN-γ-treated cells. Consistent with increased surface HLA, AlphaNovo identified more peptides in all cell lines upon IFN-γ treatment (Fig. 6c). It also detected the anticipated change in cleavage specificity as illustrated by the relative increase in frequency of hydrophobic C-termini (F, W, Y) among canonical peptides (Fig. 6d), in line with the increased chymotrypsin-like cleavage by IFN-γ-induced immunoproteasomes containing LMP7 (β5i) [38, 39].

To assess HLA binding among the retained candidates, we used an EpiScan screen in TAP-deficient, HLA-A*02:01-expressing 293T cells [40]. We built a genetic library of peptides nominated by an earlier AlphaNovo checkpoint from the same MPNST samples, fused to an N-terminal signal peptide for delivery to the endoplasmic reticulum that bypasses TAP (Fig. 6f,g). Peptides stabilizing peptide–HLA complexes increase surface HLA levels, measured by staining for β2-microglobulin [40]. Of the 1,704 peptides screened, 338 matched the retained non-canonical DIA identifications, and 34 of those were enriched in bins corresponding to high surface levels of β2-microglobulin (Supplementary Table S26). These EpiScan enrichment hits had a median predicted HLA-A*02:01 eluted-ligand (EL) rank of 0.055%, compared with 14.6% for peptides that lacked enrichment, consistent with allele-specific stabilization (Supplementary Fig. S22). EpiScan 9-mer hits carried canonical anchor residues consistent with HLA-A*02:01-specific presentation (Fig. 6j).

Two example peptides highlight the implications of using AlphaNovo to uncover the dark immunopeptidome (Fig. 6h,i). `YLDPAQQNL`, assigned here to *ZNF731P*, a pseudogene of the zinc-finger protein gene *ZNF682*, was a positive hit in the EpiScan screen and was previously shown to be naturally presented by HLA-A*02:01 and recognized by an alloreactive CD8^+^ T-cell clone [41]. `ILWPVEITL`, attributed to an internal ORF within *ABL1*, was further tested in a peptide-pulsing experiment that supported HLA-A*02:01 binding in the engineered assay (Fig. 6k,l). This orthogonally supported set of non-canonical candidates suggests that AlphaNovo can help discover candidates for T-cell recognition and tumour restriction.

## Discussion

Taken together, our results show that AlphaNovo complements database search by expanding canonical references with sample-specific peptides predicted from measured spectra. Its sequencing accuracy across tryptic, non-tryptic and modified peptides supports applications beyond conventional tryptic proteomes. The predictions given by the de novo model are evaluated against the reference proteome using the available spectral evidence, limiting the expanded candidate set to novel peptides. This set of peptides makes up less than 1% of the canonical search space, and rarely competes with the already identified spectra. In many settings, this alleviates the need for matched genomes, metagenomes or immune repertoires. AlphaNovo extracts more from data that researchers already acquire and guides the design of new experiments by surfacing unanticipated peptides beyond the original biological question.

Although AlphaNovo recovers novel peptides, sequence assignment is limited by the information present in tandem mass spectra. First, peptides rarely fragment at every backbone bond in tandem mass spectrometry, leaving the order of residues between observed cleavages unresolved [19]. Second, chimeric spectra, which contain fragments of more than one co-isolated peptide, and noise peaks add signals that can match the fragments of an incorrect sequence. An error at such a position is invisible in the reported sequence yet can change its interpretation, for example by turning a predicted HLA binder into a non-binder when it falls on an anchor position, or by changing the expected affinity of a reconstructed antibody when it falls in a CDR. AlphaNovo mitigates many of these cases through fragment-aware reference screening and per-detection error filtering, yet some sequences remain indistinguishable from standard fragmentation spectra alone.

In plasma, about three quarters of spectra lack peptide assignments, partly because antibody sequences are absent from reference databases [28, 29]. Without additional experiments, the expanded search recovered antibody peptides from the secreted repertoire, which is not fully captured by circulating BCR sequencing [30]. In MPNST cell lines, it yielded non-canonical HLA-I peptides that are candidates for testing T-cell recognition and tumour restriction [12, 13]. Sequence variants and modified peptides entered each search without a variant database or an open modification search. De novo predictions can also guide the choice of reference: FastaLake uses exact de novo peptide matches to select compact databases from large sequence collections [42]. In stool, AlphaNovo recovered known sequence variants absent from the UHGP-90 cluster representatives. Overall, 67.4% of the novel stool peptides matched a known protein sequence in the queried resources.

Because recall for individual modifications tracked their prevalence in the training data, larger and more diverse training sets may improve recall for rare modifications. Further work on inferring arbitrary mass shifts from the data would enable the discovery of new PTMs [18]. Direct DIA sequencing or reconstruction of DDA-like spectra from DIA [22, 43] would mitigate the bias of DDA towards abundant precursors and sample the peptide population more deeply. Each of these advances can be added to the discovery engine without altering the rest of the workflow, because candidates are appended to the reference and identified by established search engines. AlphaNovo therefore offers a practical and lasting path for sequence discovery to become routine in workflows that biologists already trust.

## Methods

### Model architecture

#### Architecture and spectrum representation

AlphaNovo uses a shared spectrum encoder and two independently parameterized decoders that generate a sequence from the N to the C terminus and from the C to the N terminus [21, 44] (Supplementary Fig. S1). The model has 134.1 million parameters during training and 132.8 million at inference because the auxiliary fragment and composition heads are discarded.

A peak with *m* / *z x* and normalized intensity *I* is embedded as *φ (x)* + *I***w**, where *φ* is a 512-channel sinusoidal encoding and **w** is a learned vector [3]. Two virtual peaks at the singly and doubly charged precursor *m* / *z*, each learned intensity, are embedded in the same way and are concatenated to the MS2 (Supplementary Methods S1.2).

#### Mass rotary embeddings and vocabulary

Attention uses rotary positional embeddings [45] in which token indices are replaced by mass as the position [22]: peak *m* / *z* in the encoder and cumulative residue mass in the decoders. Queries and keys are rotated by angles proportional to these masses, so that attention scores depend on mass differences between positions (Supplementary Methods S1.1).

AlphaNovo’s vocabulary contains 187 tokens: four special tokens (padding, start-of-sequence, end-of-sequence and mask), 20 amino acids and 163 distinct modification tokens across 87 modifications (Supplementary Table S6).

#### Spectra preprocessing and augmentation

We retained peaks with an *m*/ *z* between 50–2,500 Th, removed peaks within 2 Th of the precursor and below 1% of the remaining base peak, and retained the 800 strongest peaks in *m* / *z* order. The square root of each intensity was taken before *L*_2_ normalization. Online augmentation used peak dropout, intensity noise, mass jitter and replacement of the monoisotopic precursor *m*/ *z* with the isolation-window centre in 25% of training spectra (Supplementary Methods S1.2).

#### Training corpus

Training on MetaPTCM v0.10 [23] excluded a 10% peptide pool normalized for I/L equivalence for calibration, PXD006939 and a predefined pool for the modification benchmark. Peptide holdouts excluded backbones across modifications and charges, and matching spectrum records were removed.

Beyond MetaPTCM, training used spectra from 589 additional public deposits that we re-searched with FragPipe/MSFragger or DIA-NN, using each deposit’s sequence database, enzyme and modifications (Supplementary Data 5; Supplementary Methods S1.2).

#### Optimization

Teacher forcing [46] minimized the cross-entropies 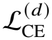 of decoders *d* ∈ {N→C, C→N} together with auxiliary fragment and composition objectives:

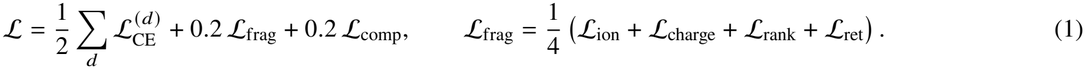

Each term is defined in Supplementary Methods S1.3. We trained AlphaNovo using Muon and AdamW as optimizers and selected the last checkpoint of the training run (Supplementary Methods S1.2).

### Inference and decoding

Unless otherwise stated, AlphaNovo read the monoisotopic precursor *m* / *z* recorded by the instrument, or the isolation-window centre where none was recorded, and candidate precursor *m* / *z* bounds came from each spectrum’s recorded isolation window (Supplementary Methods S1.7). We used 10 beams per decoder direction and saved 20 pooled candidates per spectrum. The sequence score is derived from the exponential of the mean log probability of selected tokens over all non-padding generated positions [4, 6]. Completed candidates outside either the ppm tolerance bounds or the isolation window had 1.0 subtracted from their confidence score.

#### Confidence head

The confidence head estimates the probability *p* that each prediction is correct [47]. It reads both decoders over the best of at most 20 candidates and was fitted on 202,115 labelled spectra whose peptide backbones were held out from model training (Supplementary Methods S1.5). A second output estimates the probability that each residue is correct (Supplementary Fig. S4).

Treating 1 − *p* as a posterior error probability in each acquisition, we accepted the highest-*p* top predictions whose average error probability was at most 5%, as q values are estimated from posterior error probabilities [47]. The entrapment experiments and all applications selected predictions in this way, which we refer to as 5% predicted error.

### Postprocessing and search integration

#### Reference screening

AlphaBase annotation assigned peaks to theoretical fragments using the ion types and tolerances in Supplementary Methods S1.8. Coverage is calculated as the fraction of the *L*− 1 backbone bonds supported by fragments. A residue is resolved when its adjacent bonds are supported, and at the termini only one bond is needed. Consecutive unresolved residues form multisets, which we also call bags (Fig. 1b), whose composition comes from the original unannotated prediction.

Reference screening used I/L-normalized unmodified sequences. The Aho–Corasick algorithm was used to match exact substrings [48]. A prediction with unresolved regions matched a reference sequence when its anchors, the contiguous substrings for which fragments were observed, appeared identically at their predicted peptide positions and each bag spanned a reference segment of the same length and composition, regardless of residue order. Near-isobaric matching enumerated substitutions involving one or two residues differing by *<* 0.02 Da and alternatives replacing carbamidomethylated C with `CG` or `GC` (Supplementary Methods S1.10).

A prediction with an exact, anchor or near-isobaric match is explained by the reference and, unless stated otherwise, was not appended to a search as a candidate. In the plasma, entrapment and MPNST DIA searches, reference peptides that explained predictions were added to the spectral library in the predicted forms that the reference library lacked, which in tryptic libraries are non-tryptic or modified peptides.

#### Library prediction and database search

AlphaPeptDeep predicted retention times and fragment intensities, which were stored in spectral libraries and used by DIA-NN 2.3.2 [9, 49]. DIA libraries contained appended candidates and entrapment sequences intact, in the supported modified forms predicted by AlphaNovo. Metaproteome and entrapment DDA searches used FragPipe/MSFragger, which digested appended sequences together with the reference proteins [8, 50–52] (Supplementary Methods S1.9).

Unless stated otherwise, DIA searches accepted non-decoy precursor detections at q value and PEP ≤ 0.01 and sequence length ≥ 9. DDA searches were filtered at 1% FDR at the PSM, peptide and ion levels, and only target PSMs with a Percolator probability ≥ 0.99 (PEP ≤ 0.01) were counted. Unique peptides are distinct unmodified sequences after I/L normalization.

### Validation

#### Sequencing benchmarks and comparators

The four-species evaluation comprised 45,572 reference PSMs from non-tryptic *C. velia* and *O. latipes*, phospho-enriched *N. crassa* and tryptic *P. tricornutum* (Supplementary Methods S2). Reference PSMs were search identifications without a decoy flag and with a search probability of at least 0.99. Every model received only spectrum peaks and the precursor *m* / *z* and charge recovered from the original acquisition file, without search-assigned values (Supplementary Methods S2). We did not verify whether the training corpora of the models we compared contained sequences in our test set; however, we excluded any sequences used to train AlphaNovo from this set.

Peptides were considered a match based on isobaric matching, following the logic first introduced by Novor and reused in subsequent de novo models [3, 4, 53]. With *N* reference PSMs, recall divides completely matched predictions by *N*, including abstentions (e.g. when Casanovo does not receive enough input peaks) and predictions with missing scores; precision divides them by the PSMs for which the model emitted a prediction. In score-ranked curves, precision at a threshold divides matched predictions retained at or above it by all predictions retained at or above it, and ranked coverage divides retained predictions above the threshold by *N*.

Figure 2 compares AlphaNovo with Casanovo, InstaNovo+, *π*-PrimeNovo, *π*-HelixNovo 2, AdaNovo, ContraNovo, ModaNovo, RefineNovo, RNoVA and XuanjiNovo [3–6, 16, 18, 21, 54–56], run with their recommended settings and native scoring policies (Supplementary Methods S2). Of the two InstaNovo checkpoints, InstaNovo+ was more accurate than InstaNovo-P on every benchmark and is the one shown (Supplementary Table S5).

#### Further benchmarks and ablations

We evaluated AlphaNovo on ProteoBench DDA-HCD [26] and compared its native metrics with XuanjiNovo, scored in the same way, and seven public submissions (Supplementary Methods S2.5).

We compared 12 training variants and 12 inference settings, each changing one factor, with the benchmark checkpoint on 9,109 held-out *M. domestica* validation spectra and four held-out species (82,993 spectra in total; Supplementary Fig. S2; Supplementary Methods S1.4).

The modification benchmark is described in Supplementary Methods S2.1.

#### HLA benchmarks and motifs

Filtered PXD006939 references [57] comprised 49,444 class I PSMs from 31 runs and 66,139 class II PSMs from 39 runs, whose I/L-normalized backbones were absent from the extended training corpus. Motif construction and motif agreement are described in Supplementary Methods S2.2.

#### Entrapment experiments

Tryptic digests of nine organisms from a previous study [58] were purified on SDB-RPS StageTips and measured once each by DDA and DIA on an Evosep Eno coupled to an Orbitrap Astral [59–61] with the 60-samples-per-day method (Supplementary Methods S3).

Entrapment sequences were expected to be absent from the samples and were searched as targets. The entrapment experiments used AlphaNovo predictions from each species’ DDA run at 5% predicted error that passed complete fragment coverage and reference screening. Foreign entrapments were score-matched predictions from an absent species, and shuffled entrapments preserved composition and C termini.

For accepted additional candidates *N*_*T*_ , entrapments *N*_*E*_ and entrapment:candidate ratio *r* after screening, normalization and the common length restriction, the Wen et al. [27] estimates are

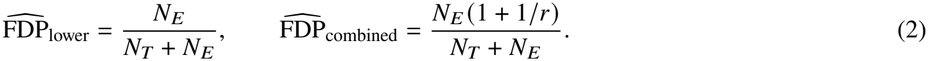

The implemented *r* counts screened parent sequences (1 for shuffles and 0.949–1.049 for foreign panels). The paired estimate is

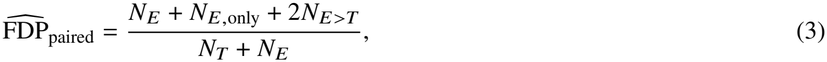

where *N*_*E*,only_ counts accepted entrapments with unaccepted partners and *N*_*E>T*_ counts accepted entrapments with a strictly lower minimum accepted PEP than their accepted partners. Search settings, counting rules and bootstrap intervals are in Supplementary Methods S3, and per-species counts are in Supplementary Tables S9 and S10.

Stool, plasma and MPNST searches added one paired shuffled control per retained candidate, constructed and screened as above, and estimated FDP over accepted candidate-plus-control sequences with *r* = 1 (Supplementary Tables S11 and S12; Supplementary Methods S3.1).

### Plasma antibody repertoires

#### Plasma samples and repertoire data

Blood was collected from 18 healthy adult donors (11 male and 7 female donors) mostly aged 25–39 years after written informed consent under approval of the Ethics Committee of the Max Planck Society for the Advancement of Science (Reg. No. 2025_48). All experiments conformed to the principles of the WMA Declaration of Helsinki and the US Department of Health and Human Services Belmont Report. Plasma was separated by centrifugation and stored at −80 °C, and CD19-positive B cells were isolated from matched blood using Dynabeads CD19 Pan B for RNA extraction (Supplementary Methods S4).

Receptor libraries prepared with the NEBNext Immune Sequencing Kit (Human) were sequenced on an Element Biosciences AVITI system with paired-end 300-nt reads. Read pairs were assembled and quality-filtered with pRESTO 0.7.9 [62]. IgBLAST 1.22.0 [63] annotated the assembled sequences against human IMGT/GENE-DB germline references [64] to assign V(D)J genes and identify framework and complementarity-determining regions.

Neat plasma was reduced and alkylated with TCEP and chloroacetamide, digested with trypsin and Lys-C for 16 h, and loaded on Evotips. Paired DDA and DIA measurements used an Evosep Eno coupled to an Orbitrap Astral, with the 60- and 100-samples-per-day methods, respectively (Supplementary Methods S4).

#### Plasma search and repertoire analysis

Predictions accepted from the paired DDA acquisitions of the same 18 donors were used to extend UniProt human UP000005640, cRAP and universal contaminants for searches of 18 neat plasma DIA runs. Reference and library screening retained 16,564 candidates (Supplementary Table S3; Supplementary Methods S4.1).

Plasma unique peptides were counted with isoleucine and leucine kept distinct. Source assignments of plasma peptides prioritized reference evidence, followed by variants recorded as benign in UniProt [65] and isoforms of reference proteins, direct BCR matches, NCBI human proteins, partial NCBI/UniRef90 alignments, putative immunoglobulin framework matches and unassigned peptides (Supplementary Methods S4.2).

### Gut metaproteomics

#### Metaproteome samples and acquisition

Stool samples were collected from 10 healthy volunteers aged 20–33 years (five female and five male) in the Department of Proteomics and Signal Transduction after informed consent and with institutional permission from the Max Planck Institute of Biochemistry. The analysis comprised 48 DDA LC–MS/MS runs from the four bulk series of the FastaLake healthy stool series [42]: 12 reinjections of one prepared sample, 15 independent preparations from one stool specimen, 11 daily samples from one donor over two weeks and one sample from each of 10 individuals.

Samples were lysed in PreOmics LYSE buffer, digested overnight with trypsin and Lys-C and purified on SDB-RPS StageTips. Approximately 200 ng of peptides was separated on an EASY-nLC system using a 150-min program and analysed on Q Exactive HF-X mass spectrometers (Thermo Fisher Scientific) using top-15 DDA (Supplementary Methods S5).

#### Metaproteome search and yield comparison

The reference concatenated UHGP-90 v2.0.2 [11], UniProt human UP000005640 and cRAP totalling 13,958,866 protein entries. Accepted predictions became candidates if they were at least nine residues long and had at least nine resolved residues to minimize spurious matches in the downstream analysis. Candidates that the reference did not explain (see ‘Reference screening’ section) were appended to it as individual protein entries, which we call an extension. Pooling all 48 acquisitions gave 295,959 candidates, of which 56,905 were retained (Supplementary Tables S3, S17 and S18). A PSM is an appended PSM if every target protein it maps to is an appended entry, and a reference PSM otherwise (Supplementary Table S19).

To test whether appended candidates are identified in injections that did not contribute to their discovery, we split the 12 reinjections of one prepared sample into three folds, each with four held-out and eight discovery injections. Yield is the number of appended peptides in the union of the four held-out injections using the extension built from the discovery injections, as a percentage of the corresponding number using the extension from all 12 injections (Supplementary Fig. S20a; Supplementary Methods S5).

#### Taxonomy, food and catalogue omissions

We assigned taxonomy to all 200,638 distinct I/L-normalized peptides accepted in the expanded search. Each peptide was matched against UniRef100 and assigned the lowest common ancestor of its matches in the NCBI taxonomy. 158,811 peptides had a valid hit, and the fraction resolved at each rank is reported relative to this set. For each acquisition, we counted the accepted PSMs of the 56,864 peptides resolved to a named genus (527,874 PSMs in total) and converted the counts to proportions, then computed the Bray–Curtis distance [66] between every pair of acquisitions within each of the four series. Finally, appended peptides resolved to species were matched against a manually curated list of food-associated plant and animal taxa (Supplementary Methods S5.2).

The analysis of catalogue omissions is described in Supplementary Methods S5.2 (Supplementary Fig. S20c–e).

### MPNST tumour immunopeptidomics

### Cell lines, HLA isolation and LC–MS

NF1-associated MPNST cell lines ST88-14, ST88-3, NF90-8 and S462 were gifts from the Karen Cichowski laboratory (Brigham and Women’s Hospital). Whole-genome sequencing variant calls confirmed the identity of all four cell lines, and all were negative for mycoplasma contamination as assessed from the RNA-seq data. The supplied S462 stock carried the pLenti CMV Puro LUC firefly luciferase construct (Addgene #17477) [67]. Cells were grown in complete DMEM, either untreated or treated for 48 h with 100 ng/ml IFN-γ (Supplementary Methods S6).

HLA class I complexes were isolated from lysate corresponding to 2 × 10^6^ cells per sample using vendor-biotinylated W6/32 antibody (InVivo BioTech Services GmbH, AK3603P) and streptavidin magnetic beads. Bound peptides were divided equally for DDA and DIA acquisition and analysed intact, without reduction or alkylation. They were separated on an Evosep Eno system using the Whisper method for 80 samples per day, and spectra were acquired on an Orbitrap Astral mass spectrometer (Thermo Fisher Scientific) with a FAIMS Pro Duo interface (Supplementary Methods S6).

#### Genome and transcriptome sequencing

Whole-genome sequencing of each MPNST cell line supplied Mutect2 variant calls and OptiType HLA class I alleles. RNA sequencing of untreated cells used three biological replicates per cell line, and RSEM 1.3.1 supplied gene abundance estimates normalized as counts per million (CPM; Supplementary Methods S6).

#### MPNST candidate selection

Eight DDA samples represented four MPNST cell lines without and with IFN-γ and gave 45,311 accepted predictions. Accepted predictions were screened against a reference of canonical and non-canonical human proteins, cRAP and universal contaminants (‘Reference screening’ section). A spectrum with a canonical or contaminant explanation in any of the beams was not considered novel. Of the remaining predictions, those explained by a non-canonical reference were appended to the search FASTA, and unexplained sequences were appended if at least one of their predicted forms resolved every residue by fragment evidence. The searched FASTA contained 1,607 appended sequences. Supplementary Table S21 compares exact matching alone and exact matching with bag and isobaric matching, and search settings are in Supplementary Methods S3.2.

#### Non-canonical peptide attribution

Retained identifications were combined across repeat injections for each cell line and treatment. Identifications whose sequence matched a canonical protein under the isobaric matching rules were counted as canonical, and those matching only contaminant proteins were excluded. We also excluded peptides matching bacterial contaminants, bovine proteins from the fetal bovine serum in the culture medium and firefly luciferase (Supplementary Methods S6.1). The remaining identifications on appended entries formed the candidate non-canonical population, together with reference-only identifications supported by an accepted AlphaNovo prediction. MPNST evidence analyses used 643 non-canonical and 32,910 canonical peptides (Supplementary Methods S3.4). Protein-reference, variant and genome/transcriptome explanations, including GENCODE phase-1 ORF matches with up to two substitutions, annotated this population without changing MS acceptance (Supplementary Methods S6.2).

#### RNA abundance of peptide-producing genes

Each gene was summarized by its mean CPM across all 12 untreated samples, including only genes with mean CPM *>* 0. Gene attribution covered 32,067 of 32,910 canonical peptides and 339 of 643 non-canonical peptides. The comparison was descriptive, with no significance tests (Supplementary Table S24; Supplementary Methods S6.3).

#### EpiScan screen

EpiScan delivers peptides through a fusion with a signal peptide and measures surface HLA stabilization [40]. The assay used HLA-A*02:01-expressing EpiScan 293T cells lacking endogenous HLA class I, TAP1/2, ERAP1/2 and HM13. These cells and Lenti-X 293T packaging cells (Takara Bio, 632180) were not independently authenticated beyond their originating-laboratory or supplier provenance and tested negative for mycoplasma (Lonza MycoAlert Detection Kit, LT07-218). The 1,704 MPNST peptides (three barcodes each), selected from an earlier DDA analysis augmented with AlphaNovo predictions, were screened as part of a pooled 10,625-peptide lentiviral library. Two biological replicates were generated by independent lentiviral transductions at a multiplicity of infection of 0.3, maintaining at least 400-fold library coverage per replicate, and were cultured, selected with puromycin, sorted and sequenced separately. Cells were stained with anti-β2-microglobulin–APC (BioLegend, 316312) and sorted into four populations by surface β2-microglobulin signal (Fig. 6f). A mean of the two replicate weighted log_2_ fold changes greater than 0.3 defined a positive response (Supplementary Methods S6.4).

Of the screened sequences, 338 matched the retained DIA identifications after I/L normalization and up to two isobaric substitutions (Supplementary Table S26). HLA-A*02:01 binding predictions with NetMHCpan 4.2b [68], sequence logos and pulsing with synthetic `ILWPVEITL` are described in Supplementary Methods S6.4. Flow cytometry gating, compensation, transformations and density displays followed Supplementary Methods S6.4 (Supplementary Fig. S21). Gated event totals are reported in Supplementary Table S27.

### Statistics and reproducibility

Benchmark estimates weighted each spectrum equally. Bar intervals used bootstrap resampling of peptide backbones with their associated spectra, and confidence curves used spectrum resampling within each species (Supplementary Methods S2). Training associations, motif and cohort contrasts are descriptive.

For MPNST HLA immunopeptidomics, the DIA runs within each cell-line and IFN-γ condition were repeated measurements of the same sample, and quantitative reproducibility was measured across these repeat injections. We did not exclude valid MPNST HLA acquisitions. The first DIA run failed for both ST88-14 and both ST88-3 samples, and we repeated it for all of them except untreated ST88-14, which therefore has two DIA runs.

## Acknowledgements

We thank R.H. Kim and the NGS core facility for BCR sequencing (RRID:SCR_025746). We thank J. Reichert for blood sample collection and all volunteers who donated samples for this study. This work was supported by the Max Planck Society for the Advancement of Science. We acknowledge EuroHPC JU for awarding the project ID EHPC-REG-2026R01-042 access to Arrhenius hosted at NAISS, Sweden. We acknowledge EuroHPC JU for awarding the project ID EHPC-DEV-2026D03-073 access to MareNostrum5 hosted at BSC, Spain. S.J.E. acknowledges Yosemite-American Cancer Society for awarding project ID YACS-25-1522168-01-YACS and the MATCHMAKERS team supported by the Cancer Grand Challenges partnership funded by Cancer Research UK (CGCATF-2023/100007), the National Cancer Institute (OT2CA297383) and The Mark Foundation for Cancer Research. S.J.E. is an investigator with the Howard Hughes Medical Institute (HHMI). H.L. is a Landry Cancer Biology Fellow at Harvard Medical School.

## Data availability

The mass spectrometry data generated for this study are available through the PRIDE repository under accession PXD089198 (https://doi.org/10.6019/PXD089198). This dataset includes the neat plasma acquisitions of the 18 donors, the raw files and reference searches of *C. velia, O. latipes, M. domestica* and *N. crassa*, and the sequence databases, spectral libraries and search engine outputs of the entrapment, plasma, stool, MPNST and HLA benchmark searches. The *P. tricornutum* raw files and reference search are available through ProteomeXchange under accession PXD014877. The stool raw files are available with the FastaLake study [42] under PRIDE accession PXD085291. The public HLA benchmark data are available through ProteomeXchange under accession PXD006939 (https://www.ebi.ac.uk/pride/archive/projects/PXD006939). The MPNST whole-genome sequencing and RNA sequencing datasets are being deposited in the NCBI Gene Expression Omnibus and dbGaP. The B-cell receptor repertoire sequencing data of the 18 donors are available through the NCBI Gene Expression Omnibus under accession GSE361135. Public datasets used for training are listed in Supplementary Data 5 with their accessions and associated publications, and the MetaPTCM projects are described in ref. [23]. Supplementary Data 1 provides plasma peptide source assignments, variant and isoform peptides, framework sequences and associations, per-donor counts of framework sequences and flank pairs searched, per-donor plasma detection and repertoire support, framework match and chance-hit rates, and pooled entrapment counts. Per-barcode EpiScan read counts and library-normalized frequencies for all 1,704 screened MPNST peptides, together with per-sequence EpiScan responses, NetMHCpan predictions and DIA sequence correspondences for the 338 DIA-compatible sequences, are provided in Supplementary Data 2. The ProteoBench DDA-HCD resource is available through the [official module documentation](https://proteobench.readthedocs.io/en/latest/modules/dda/denovo-dda-hcd/), with the underlying nine-species release at https://doi.org/10.5281/zenodo.13685813. ProteoBench comparison metrics and plotted precision–coverage data are provided in Supplementary Data 3. Benchmark source data are provided in Supplementary Data 4.

## Code availability

The AlphaNovo software source is licensed under the Apache License, version 2.0. The repository with the latest version of the software is available at https://github.com/MannLabs/alphanovo. The weights of the model used in this work are available under the same license at https://huggingface.co/MannLabs/alphanovo. The `darkprofiler` package (MIT license), used for three-frame GENCODE transcript alignment in the earlier MPNST library nomination, is available on PyPI (https://pypi.org/project/darkprofiler/) and Bioconda (https://bioconda.github.io/recipes/darkprofiler/README.html).

## Author contributions

M.L., P.H., K.B. and M.M. conceived the study. P.H. and M.L. developed the AlphaNovo model and analysis pipeline, with input from P.P. and D.C. T.J. designed the calibration head. M.K. and G.W. collected training data for MetaPTCM with help from J.B.M.R. M.W. and M.B.L. acquired the HLA immunopeptidomics data. P.V.T. acquired the metaproteomics data. K.K., L.T.H. and A.M.S. acquired the plasma proteomics and BCR data. J.B.M.R. acquired the mass spectrometry data for the entrapment species. H.L. and S.J.E. designed the MPNST experiments and H.L. performed cell-based orthogonal assays. P.H., M.L., P.V.T., J.B.M.R., M.W., H.L. and M.B.L. analysed the data. P.H., M.L. and H.L. drafted the manuscript with input from T.J., which S.J.E., M.M. and K.B. edited. K.B. and M.M. jointly supervised the study and secured funding.

## Supplementary Information

### S1 AlphaNovo model and discovery workflow

#### S1.1 Architecture and mass rotary embeddings

The encoder and decoders each have nine layers, dimension 512, eight attention heads, feedforward dimension 2,048, SwiGLU and dropout 0.1, with layer normalization before each attention or feedforward operation and separate input and output embeddings for each decoder. There is no final normalization.

Mass coordinates for special and precursor tokens are zero. In each attention head the rotation is applied to 32 of the 64 query and key channels, and the remaining 32 are left unrotated. Channel pair *i* rotates by *φ*_*i*_ (*x*) = *x* / exp (*a*_*i*_) . Initialization used *a*_*i*_ = log [(10^4^ / 2*π*) (10^−9^)^2*i*/32^] for *i* = 0, … , 15.

In self-attention, query rotation signs alternate across heads, and keys use positive mass values. Cross-attention uses two heads per query and key input pair: (+*c, m*/*z*), (+*c*, 2*m*/*z*), (−*c, m*/*z*) and (−*c*, 2*m*/*z*), where *c* is cumulative decoded mass. The 2*m*/*z* inputs double measured peak *m*/*z*, including proton mass.

Encoder and decoder bases are separate: packed training used the encoder basis for *m*/*z* keys and decoder bases for queries and 2*m*/*z* keys, whereas cached decoding used decoder bases throughout.

#### S1.2 Spectrum representation and training

Peak embeddings combine sinusoidal *m* / *z* encoding (512 channels, wavelengths 0.001–10^4^) and an intensity projection without bias [S1]. A learned spectrum token and synthetic peaks with learned intensities at *M + m*_H_ and (*M +* 2*m*_H_)/ 2 precede measured peaks, where *M* is neutral precursor mass and *m*_H_ proton mass. Decoders receive sinusoidal embeddings of precursor mass and learned embeddings of charge (clamped to 1–10) and position; retention time and acquisition context are excluded.

Deamidated asparagine and glutamine share tokens with aspartic acid and glutamic acid, respectively, because the resulting residues are identical, whereas isoleucine and leucine remain separate. Names and masses follow AlphaBase (https://github.com/MannLabs/alphabase) and Unimod [S2]. Maximum decoding length is 100 tokens.

The split contained 117,801,015 records in 2,048 shards, counting repeated spectra: 103,823,847 observed PSMs and 13,977,168 augmentation records with predicted backbones. Of these, 29,892,203 records carried modifications, covering 85 modification types at 160 modification–site combinations (a modification on a given amino acid or peptide terminus). To avoid model bias towards overrepresented sequences, the training set was capped at 20 PSMs per modified sequence and charge, selected by search score while keeping activation-type diversity. Groups with C termini other than K/R and fewer than five PSMs were supplemented towards five records using observed background and AlphaPeptDeep fragments conditioned on acquisition context [S3] (seed 13). Simulation contexts were fitted by project, partition and raw file. Records were shuffled through a buffer of one million and partitioned across devices.

Transformer matrices used Muon [S4]: learning rate 10^−3^, momentum 0.95, Nesterov updates, five Newton–Schulz iterations, weight decay 0.1 and update magnitude matched to AdamW. Other parameters used AdamW at 3 × 10^−4^, *β* = (0.9, 0.999), *ε* = 10^−8^ and weight decay 10^−5^. Linear warm-up over 1,000 steps preceded cosine decay to zero. The final checkpoint had 115,000 optimizer steps.

##### Re-searched public deposits

Grouped by search settings and deposit descriptions, 129 deposits contributed HLA class I ligands, 77 HLA class II ligands, 158 non-tryptic peptides outside HLA and 321 tryptic peptide datasets; 95 deposits contributed to more than one group. Data-dependent acquisitions were searched with MSFragger in FragPipe, using each deposit’s sequence database, enzyme, peptide length range and modifications. Philosopher filtered PSMs and peptides at 1% FDR, and some searches also filtered proteins at 1% FDR (Supplementary Data 5). HLA immunopeptidomes from 29 deposits were searched non-specifically at 8–15 residues and charges 1–4 for class I and 9–25 or 9–30 residues and charges 2–5 for class II, and filtered at 3% PSM FDR. Chimeric spectra of eight deposits were re-searched in MSFragger’s DDA+ mode at 1% PSM FDR. Data-independent acquisitions from 25 deposits were searched with DIA-NN 2.3.2 at 1% run-level precursor q value, using predicted libraries for tryptic and other enzymatic digests, a predicted HLA class I library and, for class II, a library built from the raw files with MSFragger-DIA. Chemically synthesized peptide pools of one deposit were searched against the sequences of their pool.

##### Training augmentation

Online augmentation used peak dropout based on annotations with expected retention 0.9, log-normal intensity noise with underlying normal standard deviation 0.1, Gaussian mass jitter of 5 ppm for fragments and 2.5 ppm for precursors, and replacement of the monoisotopic precursor *m*/ *z* with the isolation-window centre in 25% of training spectra. Online peak dropout removed peaks at random in each training step, keeping annotated fragments more often than unannotated peaks and strong peaks more often than weak ones, in relative intensity bins bounded by 10^−6^, 0.005, 0.01, 0.02, 0.05, 0.1, 0.2 and 0.5. Retention probabilities in ascending bins were (0.581, 0.581, 0.663, 0.738, 0.832, 0.905, 0.949, 0.978, 0.991) for annotated fragments and (0.184, 0.184,0.264, 0.338, 0.451, 0.572, 0.666, 0.751, 0.814) for unannotated peaks. Complementary dropout weights were rescaled to expected mean retention 0.9 per spectrum, capped at 1 with excess redistributed, retaining at least the five strongest peaks. Tables used eight shards of the uncapped MetaPTCM v0.10 training split (seed 0).

Offline augmentation attempted eight donors sharing the peptide and 32 sharing acquisition context, with context matching requiring precursor *m* / *z* within 100 Th and normalized collision energy within two units, using successive normalized retention time windows of 0.01, 0.025 and 0.05.

Background peaks from the original spectrum and the donor had retention probabilities of 0.25 and 1, respectively, before conflict removal, deduplication within 0.05 Da and downsampling. Requested unlabelled peak counts used a log-normal multiplier (normal standard deviation 0.25) clipped to 0.6–1.6 and then limited to 10–600. Downsampling used intensity weights with exponent 0.5. Backbone ion presence was sampled from calibration tables based on predicted intensities, separately for K/R and other termini.

Simulated backbone peaks were capped at the observed labelled backbone peak count and rescaled to the observed backbone intensity sum. Other labelled peaks and background were preserved subject to conflict removal.

#### S1.3 Training objectives

This section defines the auxiliary terms of the training objective (Methods) for decoders *d*∈ {N →C, C →N}. All terms were averaged within each minibatch of *B* spectra. The cross-entropies ignored padding, with label smoothing 0.01 and non-special input masking probability 0.2. Fragment and composition objectives each had weight 0.2 (Supplementary Fig. S1a), and fragment supervision equally weighted ion classification, charge classification, ranking of annotated peaks and attention retrieval of fragments corresponding to peptide prefixes.

For peak *p* of spectrum *σ*, a shared linear layer with GELU activation transformed the final encoder output, and linear heads gave probabilities *π*_*p*_(*f*) over ion series *f* ∈ *ℱ* = {a, b, c, x, y, z}, probabilities *ρ*_*p*_(*κ*) over fragment charges *κ* ∈ {1, 2} and a support score *s*_*p*_ ∈ ℝ. Annotated peaks *A*_σ_ have a series *f*_*p*_, with neutral-loss variants assigned to their parent series, a charge *κ*_*p*_ and an ion number *ν*_*p*_; *U*_σ_ contains the unannotated peaks, *A* pools annotated peaks across the minibatch and *S* contains the spectra with both annotated and unannotated peaks. The ion and charge terms classify annotated peaks, and the ranking term scores annotated peaks above unannotated ones:

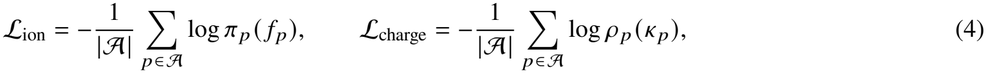

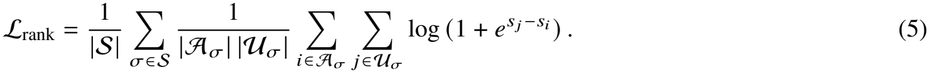

For a target with *n* non-special tokens, decoder position *t* has read the first *t* target tokens 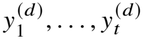 in the decoding order of *d*. The retrieval term trains the last cross-attention layer of each decoder to attend to the fragment peaks of the cleavage that follows these tokens; its eight heads form four pairs H_*g*_, one for each fragment group *g* = (*τ, κ*) ∈ {N, C} × {1, 2} of terminus and charge (Supplementary Methods S1.1). With 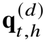 the query of position *t* and 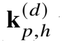 the key of peak *p* in head *h*, each with 64 channels after mass rotary embedding, the retrieval score combines the attention logits of group *g* with the probability of *g* from the fragment heads,

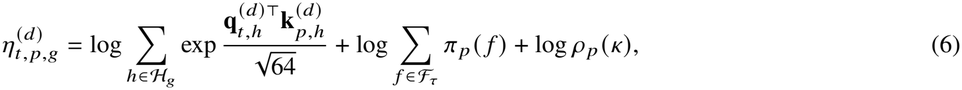

where F_N_ = {a, b, c} and F_C_ = {x, y, z}. For *t* ∈ {1, … , *n*−1}, the positive peaks 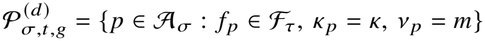 are the group-*g* fragments from cleavage after token *t*, with *m* = *t* when *τ* is the terminus at which *d* starts and *m* = *n* − *t* otherwise. Over the set Q^(*d*)^ of triples (*σ, t, g*) with at least one positive peak,

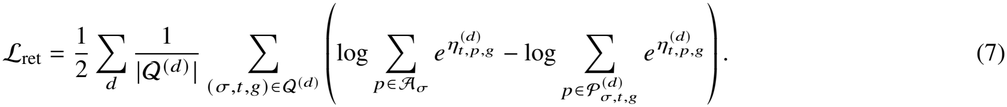

The composition term predicts token counts: for each target, **c** ∈ N^183^ counts the non-special vocabulary tokens, and 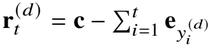 counts those remaining at position *t*, where **e**_*v*_ is the indicator vector of token *v*. Two-layer perceptrons with GELU activation predicted **ĉ** from the mean of non-padding encoder outputs and 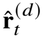 from the final hidden state of decoder *d* at positions *t* ∈ {0, … , *n* − 1}. With the smooth-*L*_1_ loss *l*(*x*) = *x*^2^/2 for |*x* | *<* 1 and |*x* | − 1/2 otherwise (*β* = 1), and *N* = ∑_*σ*_ *n*_*σ*_ positions in the minibatch,

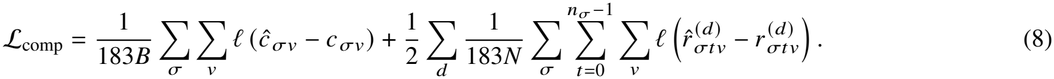

**Fig. S1.**
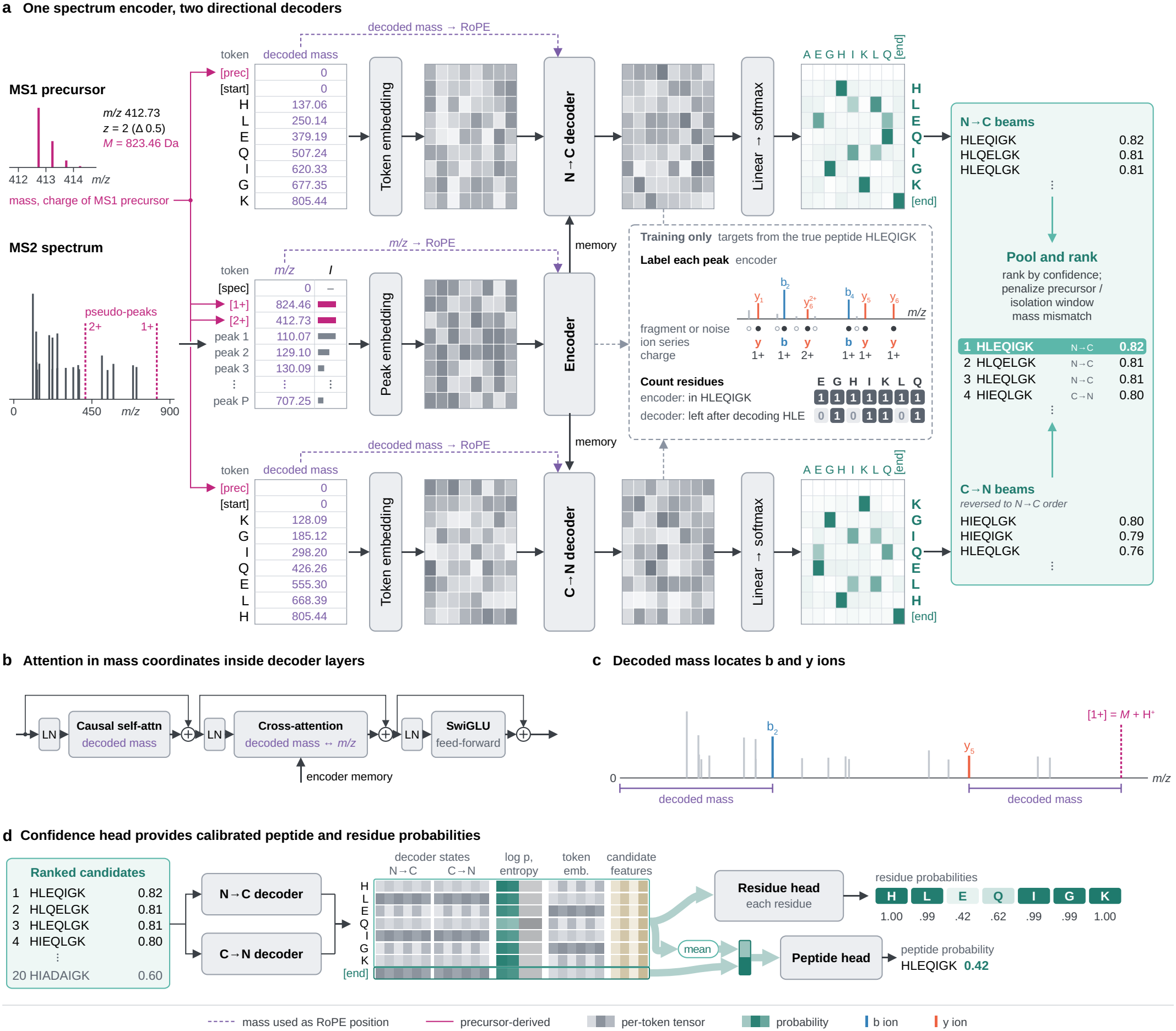
AlphaNovo architecture, mass coordinates and confidence head. **a**, Shared spectrum encoder and two directional decoders (N →C and C →N) with separate weights. Measured MS2 peaks and virtual precursor pseudo-peaks with charge 1 and 2 share the peak embedding, while precursor mass and charge enter both decoders alongside token embeddings and cumulative decoded-mass rotary positional embeddings (RoPE). Predictions from the C-to-N decoder are reversed to N-to-C order before pooling and ranking by confidence, with a penalty for precursor or isolation-window mass mismatch. The dashed box (‘Training only’) shows auxiliary fragment-annotation and residue-composition heads (full peptide counts from the encoder and remaining counts after a decoded prefix from the decoders) that are discarded at inference. **b**, Inside a decoder layer: pre-layer-normalization (LN) residual blocks for causal self-attention in decoded-mass coordinates, cross-attention between decoded mass and encoder peak *m* / *z* memory, and a SwiGLU feed-forward block. Dashed purple arrows mark mass inputs used as RoPE positions, orange paths mark precursor-derived signals and grey grids denote per-token tensors. **c**, Cumulative decoded mass locates backbone b ions from zero and y ions relative to the singly charged precursor pseudo-peak ([1+] = *M*+ H^+^). **d**, Confidence head: both decoders re-read up to the top 20 ranked candidates to combine decoder hidden states, token log-probabilities and entropies, token embeddings and candidate features (Supplementary Table S1). A residue head predicts per-position correctness probabilities, and a peptide head combines the mean token representation and the [end] token state to predict calibrated whole-peptide correctness probability.

### S1.4 Training and inference ablations

The training variants each changed one factor of the checkpoint used in the rest of this work and kept its seed 3407, 8,192 spectra per update, 1,000 warm-up updates, cosine decay and budget of 115,000 updates. The variants removed mass RoPE, precursor pseudo-peaks or both, used the cross-entropy loss alone, trained on observed spectra without the simulated corpus expansion, trained without the isolation-centre swap, used 50% or 25% of the training data, half the model width, six encoder and six decoder layers, or the 200 rather than 800 strongest peaks, or trained on a de-leaked MassIVE-KB derivative with the observed precursor *m* /*z* and no isolation-centre swap (a subset of the training set of e.g. Casanovo [S1]). Each inference setting changed one choice of the reference pipeline, which used 10 beams per decoder, recorded isolation-window matching, isotope errors of zero or one and a minimum peptide length of six, without residue constraints or an intensity cutoff. Five decoding settings used only the N-to-C or only the C-to-N decoder, 2 or 20 beams per decoder, or greedy decoding. Three matching settings replaced the isolation window with a tolerance of 50, 20 or 10 ppm around the reported precursor *m* /*z*. One setting allowed no isotope error and another read the isolation-window centre in place of the recorded monoisotopic precursor *m* /*z*. One added residue constraints, under which beam search could not end a peptide before six tokens, place a terminal modification away from its terminus or add a token that took the candidate above the upper precursor *m* /*z* bound. The last added an intensity cutoff and removed peaks below 1% of the remaining base peak, as in training.

**Fig. S2.**
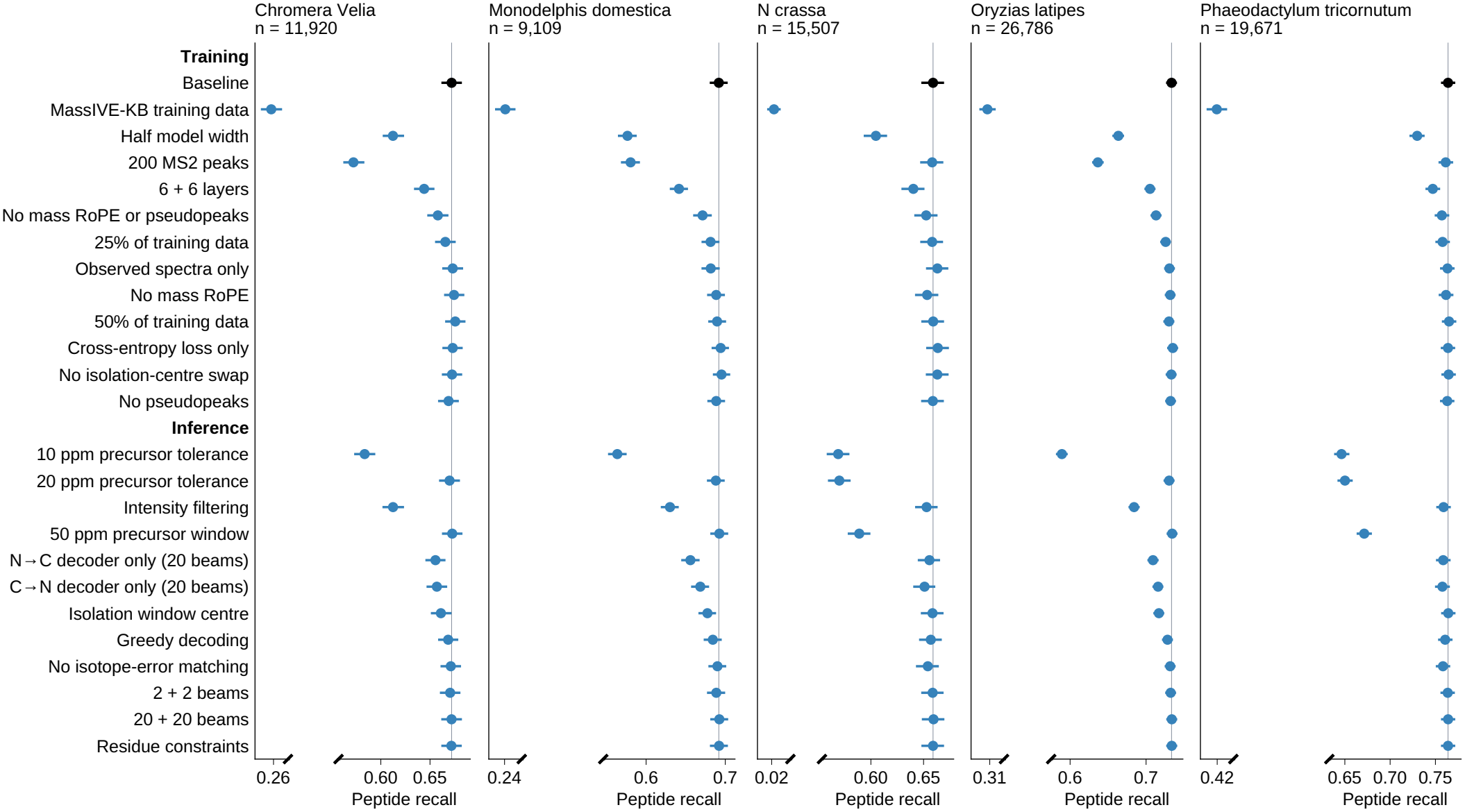
Training and inference ablations of AlphaNovo. Absolute peptide recall on the primary validation cohort and four held-out species, one column per cohort. Black points and vertical lines show the reference, the benchmark checkpoint decoded with 10 beams per decoder (20 total) and recorded isolation-window matching. Blue points show 12 training variants, each changing one factor of the training recipe, and 12 inference settings applied to the reference. Training variants are decoded with the reference settings. Single-decoder rows rank the candidates of one decoder from the run with 20 beams per decoder, and greedy decoding uses one beam per decoder. MassIVE-KB denotes the reference architecture trained on an evaluation-disjoint MassIVE-KB derivative in place of the expanded MetaPTCM corpus, with the observed precursor *m* / *z* and no isolation-centre swap. Variants were trained for 115,000 updates, except ‘Observed spectra only’ (114,075) and MassIVE-KB (evaluated after 100,625). The horizontal axis of each cohort is broken where rows fall far below the others. Recall is the fraction of labelled spectra with a correct peptide mass match and a non-negative recorded score. Each point represents one trained checkpoint; horizontal bars show pointwise 95% intervals as in Supplementary Methods S2 with 2,000 paired bootstrap replicates; *n* denotes labelled spectra. Intervals reflect evaluation-sample uncertainty without training-seed variability. RoPE, rotary positional embeddings. Training budgets and evaluation settings are described in Supplementary Methods S1.4.

### S1.5 Confidence head

A score can select predictions only if it separates correct from incorrect ones, but the beam score is high for both: on the four-species benchmark its median is 0.88–0.91 for incorrect predictions and 0.97–0.98 for correct ones (Supplementary Fig. S3a). The confidence head replaces it with an estimate of the probability that a prediction is correct; it is a network of 1.4 million parameters fitted after training on the frozen model and stored in the checkpoint. For each spectrum, both decoders read the best 20 candidates again with teacher forcing, whichever decoder generated them, and the head combines this per-token evidence with 25 features of each candidate (Supplementary Table S1). The token representations are averaged over residues and taken at the end-of-sequence token, where both decoders have read the whole candidate. A two-layer perceptron then maps them to a correction of the beam score whose sigmoid is the probability *p* that the candidate is correct. A second output estimates the probability that each residue is correct (Supplementary Fig. S4). A candidate was labelled correct when it had as many residues as the reference peptide and every residue matched within 0.001 Da. We minimized the binary cross-entropy of candidates and residues with AdamW (learning rate 10^−3^, batches of 256 spectra, four epochs, cosine decay) on the spectra of four in five peptides, chosen by sequence hash, held out the remaining peptides for validation and kept the final weights. The confidence head gives incorrect predictions a median of 0.14–0.29 and correct ones 0.94–0.99. Predictions accepted in each acquisition at 5% predicted error disagreed with the reference in 5.3% of non-tryptic, 4.8% of phospho-enriched and 4.5% of tryptic PSMs. On spectra that the reference search identified, 96.2–99.2% (entrapment experiments) and 98.6–99.8% (MPNST) of accepted predictions agreed with the label.

**Supplementary Table S1.** Inputs of the confidence head. Token inputs describe each position of a candidate; the 25 candidate features describe the candidate as a whole and are standardized before use.

| Group | Inputs |
|---|---|
| *Token inputs* |  |
| Decoder states | Hidden states of both decoders at the position that predicts the token |
| Token identity | Learned token embedding |
| Token probabilities | Log-probability and entropy under each decoder |
| *Candidate features* |  |
| Beam score | Score *s* before the precursor-mismatch penalty, as is and as − log(− log *s*) |
| Precursor | Match flag, signed and absolute mass error at the nearest isotope, isotope offset |
| Length and rank | Number of residues, rank, whether ranked first |
| Both decoders | Mean and lowest token log-probability under each decoder |
| Generating decoder | Summed log-probability, three lowest token probabilities, fractions of tokens below 0.5, 0.9 and 0.99, mean and largest entropy |
| Candidate list | Share of the summed probability of all candidates, whether a lower-ranked candidate is a different peptide, score gap to that candidate |

Two candidates are different peptides when their residue masses differ by more than 0.1 Da at some position, so exchanging Ile and Leu does not make them different peptides.

**Fig. S3.**
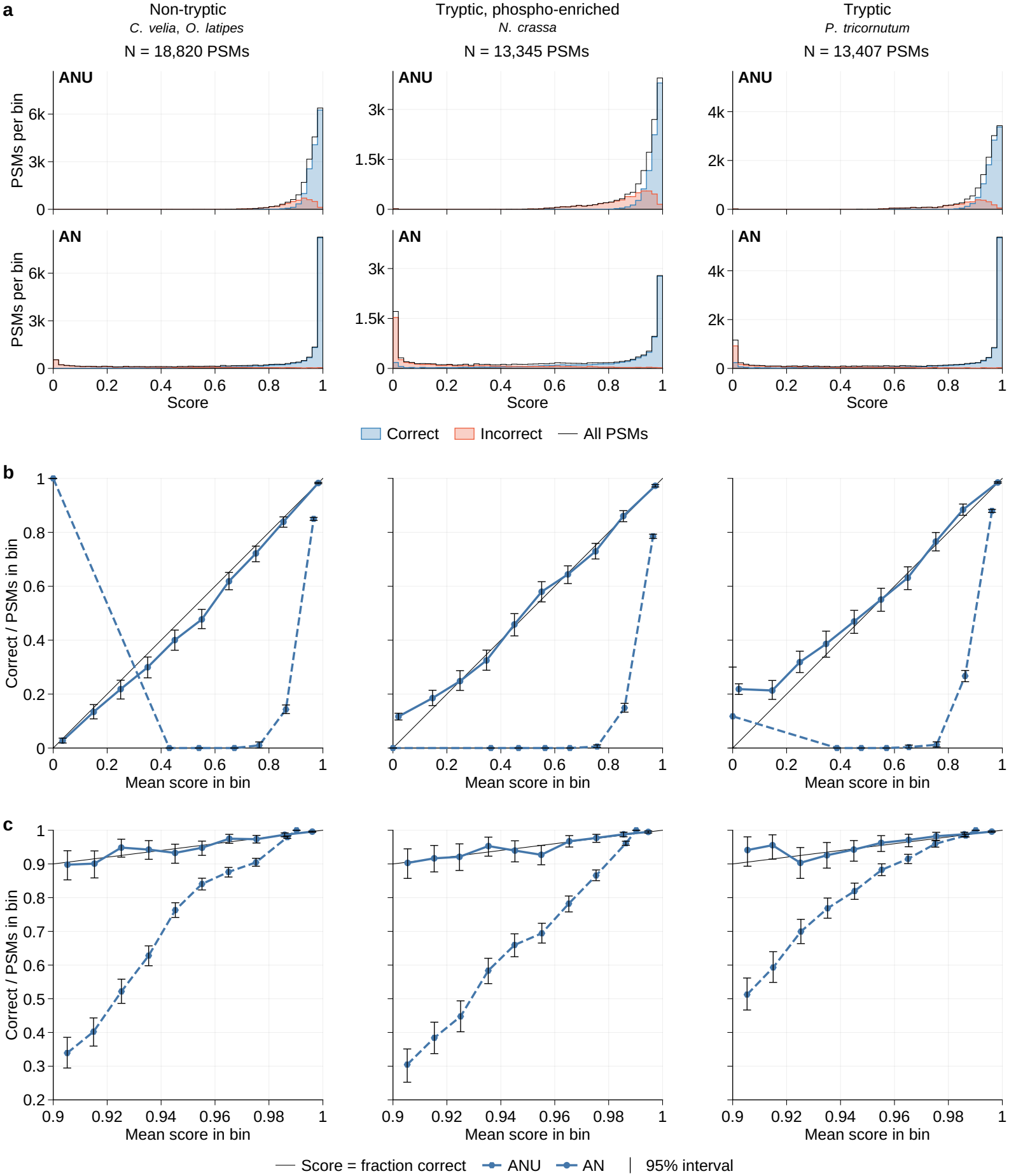
Calibration curves for the raw scores and confidence head peptide-level score. **a**, The AlphaNovo predictions of Fig. 2a,b on the four-species benchmark, scored by the uncalibrated beam score (ANU) and by the confidence head (AN); *N* , reference PSMs. Bins are 0.02 wide, and beam scores below 0 are counted in the first bin. The probability that a correct prediction outscores an incorrect one is 0.891, 0.904 and 0.909 for ANU and 0.947, 0.915 and 0.926 for AN in the non-tryptic, phospho-enriched and tryptic sets. **b**, Calibration of both scores. The PSMs of each set are divided into ten score bins of width 0.1, and each point shows the mean score of a bin and its fraction of correct predictions. **c**, As in **b** for scores of at least 0.9, in bins of width 0.01. Error bars show 95% intervals from 1,000 bootstrap resamples of PSMs within each species, as in Supplementary Methods S2.

**Fig. S4.**
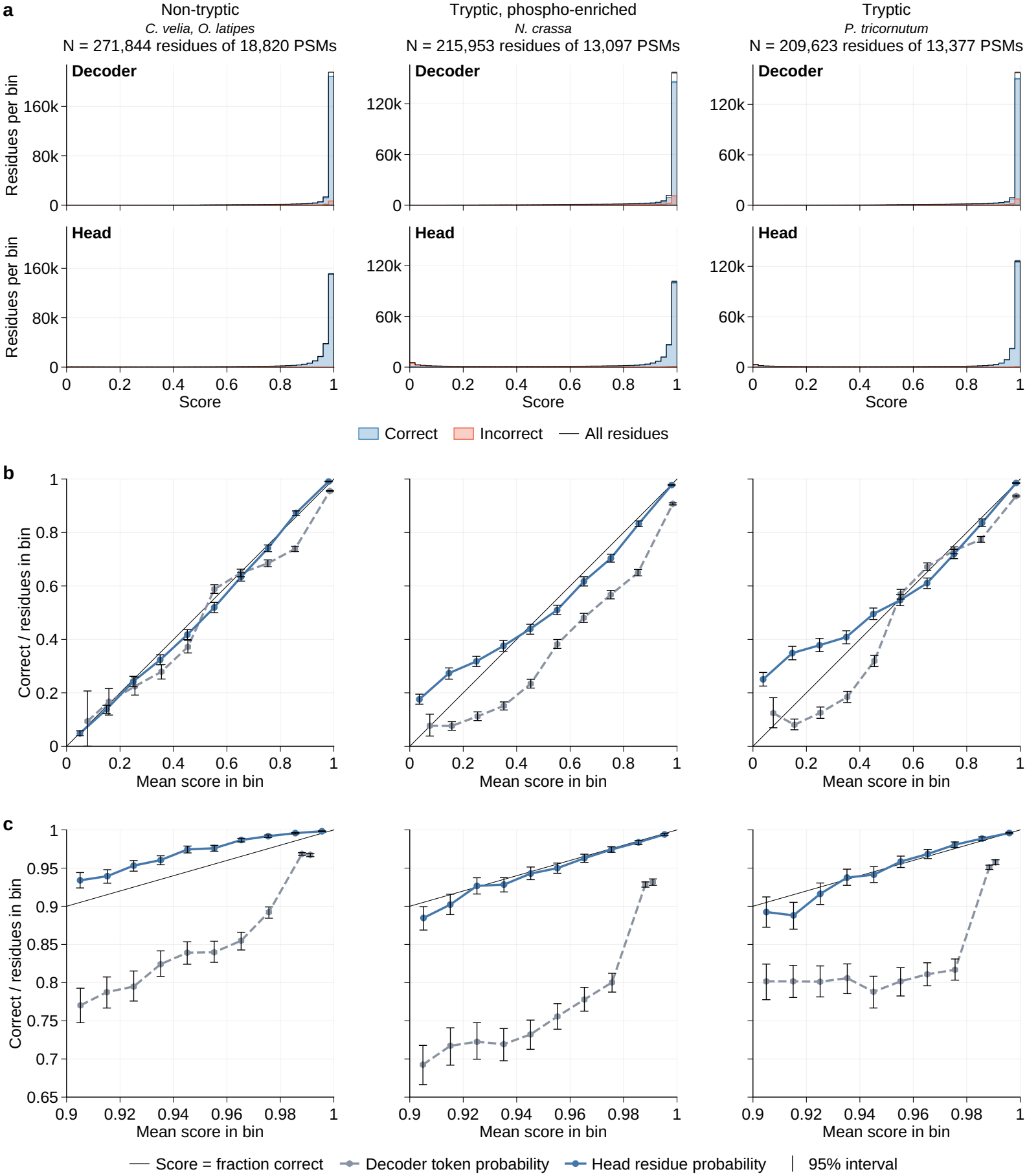
Residue-level calibration curves of the confidence head on the four-species benchmark. **a**, Residues of the top prediction of each reference PSM, scored by the token probability of the decoder that generated the prediction (decoder) and by the residue probability of the confidence head (head); *N* , residues and the PSMs that contain them. A residue is correct when it matches the reference residue at the same prefix mass. Bins are 0.02 wide. **b**, Calibration of both scores in ten score bins of width 0.1; each point shows the mean score of a bin and its fraction of correct residues. **c**, As in **b** for scores of at least 0.9, in bins of width 0.01. Bands in **a** and error bars in **b** and **c** show 95% intervals from 1,000 bootstrap resamples of spectra within each species, as in Supplementary Methods S2.

### S1.6 Inference throughput

We measured the throughput of AlphaNovo and 12 other models, on the four-species hold-out spectra (Fig. 2a,b) using one NVIDIA H100 PCIe GPU (80 GB), 19 CPU cores and 240 GB of host memory (Supplementary Fig. S5). Competitors used the recommended decoding settings and the latest checkpoints. AlphaNovo used the benchmark checkpoint with 1, 2, 3, 5 or 10 beams per decoder, returning min (20, 2*K)* candidates for *K* beams. Every model was timed across batch sizes and is reported at its fastest batch, which was bracketed by slower or failed batches in every case. At 10 beams per decoder, the benchmark setting, AlphaNovo processed 262 spectra per second, 74% more than the fastest other model (*π*-HelixNovo, 151 spectra per second) and 22 times InstaNovo+ (12 spectra per second). With one beam per decoder, throughput rose to 1,063 spectra per second and recall fell by 0.20–0.38 percentage points. AlphaNovo configurations formed the entire recall–throughput frontier in all four species.

Nested subsets of 2,500 and 12,000 spectra, drawn proportionally per species (seed 3407), were pooled across the four species into one input per model. After one discarded warm-up pass on the 2,500 spectra, we timed three interleaved pairs of 2,500- and 12,000-spectrum passes, each from process launch to the final write of its predictions; input staging, format conversion and scoring were excluded. To cancel fixed start-up costs, a pair’s throughput was the difference in spectrum count divided by the difference in wall time. We report the median and range of the three pairs and retained a configuration when all three agreed within 10% of their median; each batch size had to fill the 12,000 spectra at least twice. RNoVA runs as separate stages, so each stage was timed with the same differential and throughput was the reciprocal of the summed seconds per spectrum. Recall was peptide mass recall over all reference PSMs, as in Supplementary Fig. S6.

**Fig. S5.**
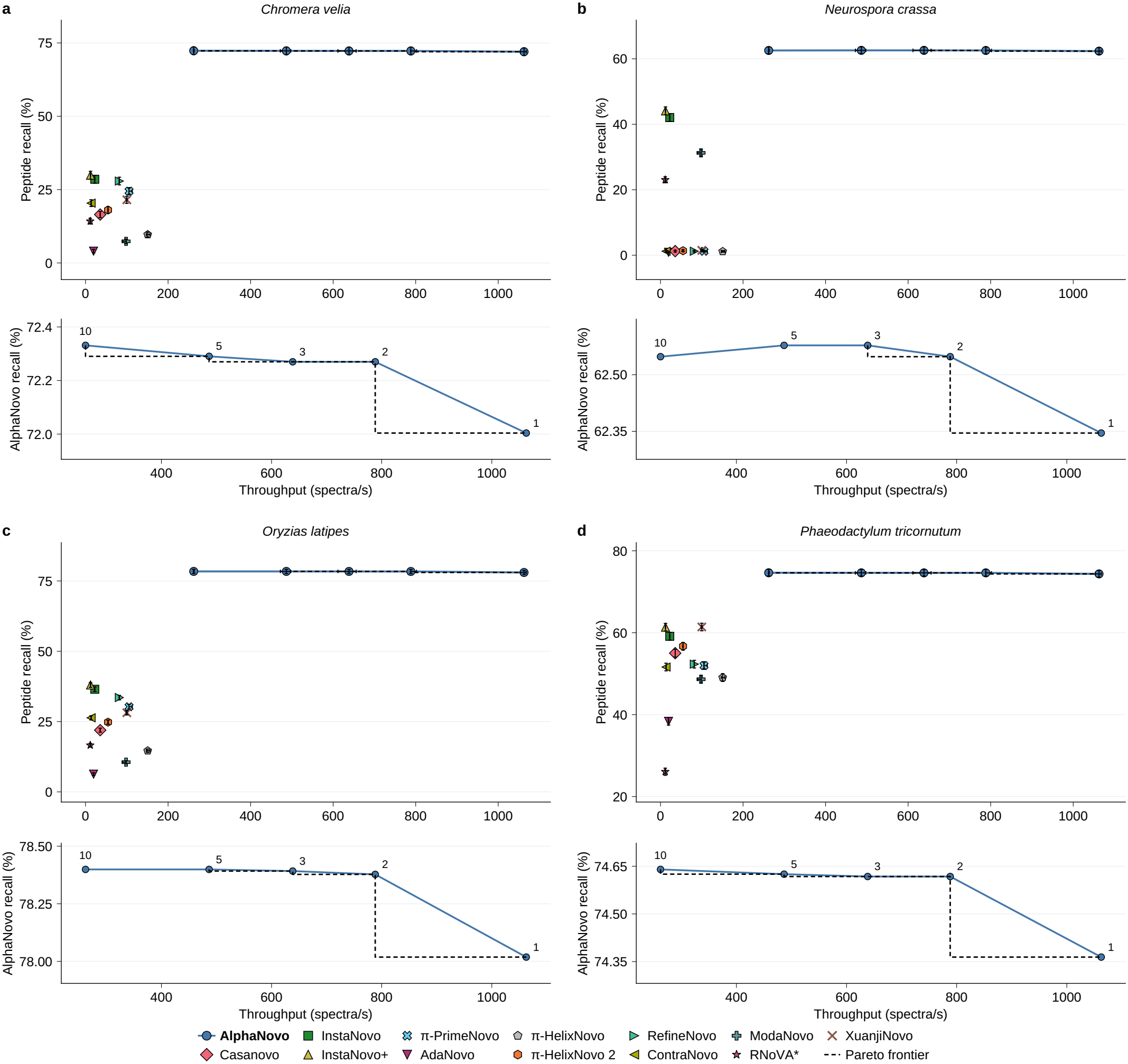
AlphaNovo is faster and more accurate than current de novo models. **a**–**d**, Peptide mass recall against end-to-end throughput on one H100 PCIe GPU for *C. velia* (**a**), *N. crassa* (**b**), *O. latipes* (**c**) and *P. tricornutum* (**d**); reference PSMs, 4,890, 13,345, 13,930 and 13,407. Upper panels show all plotted models and lower panels expand AlphaNovo with 1, 2, 3, 5 and 10 beams per decoder (labels); each configuration is shown at its fastest batch size. Each throughput pools all four species and is therefore shared across panels. The dashed step line marks the Pareto frontier of configurations not exceeded in both recall and throughput by any other, determined from point estimates. In the upper panels, horizontal bars show the range of three paired timings (omitted for RNoVA*, whose throughput combines per-stage timings) and vertical bars show 95% intervals as in Supplementary Methods S2. Timing and scoring are described in Supplementary Methods S1.6.

### S1.7 Isolation-window matching and reference-label generation

A de novo prediction can be correct only if its mass agrees with the precursor that was fragmented. De novo models usually check this with a tolerance of tens of ppm around the reported precursor *m* / *z*, allow for isotope errors and penalize predictions outside the tolerance [S1]. This convention only works while the reported value is correct. A wrong monoisotopic assignment or drift in mass calibration pushes the correct peptide outside the interval, but its precursor still lies inside the isolation window, which bounds the ions admitted for fragmentation. Isotope errors recover some of these misassignments, not mass drift, so AlphaNovo takes its precursor bounds from the recorded isolation window (Methods). The window is much wider than a ppm interval: it keeps a correct peptide even when the reported precursor is off, at the cost of more incorrect candidates.

Replacing the window with a ±50 ppm tolerance is one of the inference ablations (Supplementary Fig. S2). We ran the benchmark checkpoint on 82,993 labelled spectra from five species twice: once with recorded window bounds, once with ±50 ppm around the reported precursor *m* / *z* (Supplementary Table S2). At the pooled median precursor *m* / *z* of 617.29 and width of 1.4 Th, the window is 22.7 times as wide as the ppm interval. The model does not take the bounds as input, so one checkpoint served both runs. The bounds act through the precursor-mismatch penalty, changing how candidates rank and which one is scored. Everything else was identical in both runs: 10 beams per decoder, 20 candidates returned per spectrum with the first one scored, isotope errors [0, 1] , minimum peptide length six, up to 800 peaks, no residue constraints and no intensity cutoff.

AlphaNovo subtracts 1 from the confidence score of a prediction whose mass falls outside the bounds, so a precursor-mass filter (confidence score ≥ 0) drops it. With this filter, window bounds raised pooled recall from 67.88% to 71.34%, 3.46 percentage points or 2,873 peptide mass matches. The gain sits in the two MaxQuant/Andromeda cohorts, *N. crassa* (7.00 points) and *P. tricornutum* (9.25 points). In the three MSFragger cohorts, recall was 0.06–0.07 points lower with window bounds.

The cohort split follows the reference labels. A database-search label records an accepted assignment, not a measurement of the true precursor *m*/ *z*. A search confined to the reported precursor leaves spectra with precursor errors unlabelled, and these are exactly the spectra window matching rescues, so their absence understates its benefit. Mass recalibration, isotope correction or precursor reassignment can retain them. MaxQuant derives precursor features from MS1 isotope patterns and mass recalibration; Andromeda identifies co-isolated peptides [S5, S6]. MSFragger-DDA+ also searches the full isolation window [S7]. Both runs used the same label for each spectrum, but search-dependent inclusion changes the pooled difference, and with species, acquisition and search settings varying together across cohorts we cannot attribute it to the search engine or a co-isolation option.

**Supplementary Table S2.**
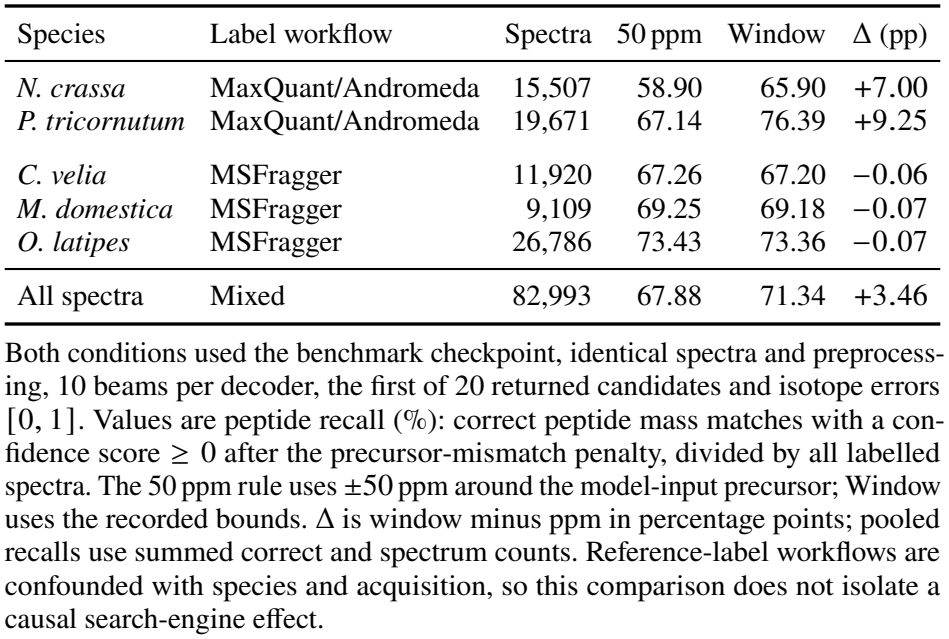
Effect of precursor matching bounds on peptide recall with precursor-mass filtering.

#### S1.8 Fragment annotation

AlphaBase dense annotation [S8] assigned peaks to the nearest theoretical fragment within 20 ppm: a/b/c/x/y/z ions, b/y−NH_3_, b/y−H_2_O, c−H and z+H, at charges 1–2 not exceeding precursor charge.

#### S1.9 Shared library and search settings

Libraries used AlphaPeptDeep (`peptdeep` 1.4.2) HLA or generic models and were searched with DIA-NN 2.3.2 [S3, S9]. Precursor/fragment ranges were 300–1,800/200–1,800 *m* / *z*, with relaxed protein inference. Tryptic libraries used one missed cleavage, lengths 7–30, charges 1–4, fixed carbamidomethylation and at most one oxidation or protein N-terminal acetylation. Appended candidates and entrapment sequences were retained intact.

Metaproteome DDA used FragPipe 22.0, MSFragger 4.1, MSBooster 1.2.31, Percolator 3.6.5 and Philosopher 5.1.1 [S10–S13].

#### S1.10 Reference screening attrition across applications

Reference screening removes predictions that a reference or contaminant sequence already explains, so that only unexplained sequences enter the search. To be matched against a reference, a prediction needed at least four resolved residues in total, including an anchor of three or more. MPNST, plasma and metaproteome discovery allowed two substitutions and deamidation reversions from D to N and E to Q. Supplementary Table S3 counts what each rule removed in the plasma and pooled stool builds, as distinct sequences after I/L normalization. MPNST selection works on spectra with several competing predictions, so its counts are reported separately (Supplementary Tables S21 and S22).

**Supplementary Table S3.** Ordered screening attrition of original plasma and stool candidate sequences. Counts are distinct I/L-normalized unmodified sequences, before spectral library charge and modification expansion.

| Stage | Plasma | Pooled stool |
|---|---|---|
| Eligible original sequences | 25,040 | 295,959 |
| Excluded by exact reference/contaminant match | 5,619 | 197,933 |
| Excluded by subsequent bag match | 4 | 3,044 |
| Excluded by unsearchable bag patterns | 2 | 3 |
| Excluded by subsequent mass-equivalent match | 2,805 | 38,074 |
| Retained candidates before library/control screening | 16,610 | 56,905 |

Exclusion rows are sequential and disjoint within each build. Eligibility and screening follow the ‘Confidence head’, ‘Reference screening’ and ‘Metaproteome search and yield comparison’ sections of the Methods; subsequent library and paired-control exclusions are reported below.

##### Search-space expansion

Appending sequences enlarges the search space, which can cost statistical power at a fixed false discovery threshold [S14]; AlphaNovo enlarged the searched peptidoform space by less than 1% in each application. We counted distinct peptide sequences with their site-localized modifications, collapsing across charge states. In plasma DIA (Fig. 4), AlphaNovo added 16,630 peptidoforms to 2,438,406 reference peptidoforms (0.6820%), excluding paired shuffled controls. AlphaNovo also added 7,197 peptidoforms of reference peptides that the original spectral library lacked because they were non-tryptic or modified (0.2952%), for 0.9772% in total. In pooled stool DDA (Fig. 5), it added 76,287 peptidoforms to the 491,539,477 in the deduplicated target digest (0.01552%), excluding paired shuffled controls. In MPNST HLA DIA (Fig. 6), candidates selected at 5% predicted error added 1,270 peptidoforms to 3,614,762 reference peptidoforms (0.03513%), excluding paired shuffled controls. AlphaNovo also added 8,720 peptidoforms of reference peptides that the original spectral library lacked because they were below the HLA-binding cutoff or modified (0.2412%), for 0.2764% in total.

##### Spectrum reassignment in expanded DDA searches

An appended candidate could take a spectrum from a reference peptide instead of explaining a spectrum that the reference search left unassigned. To measure how often this happened, we joined the accepted reference-only and AlphaNovo-extended DDA searches of all three applications by acquisition and native scan number (Supplementary Table S4). Both searches used the shared DDA acceptance rule: Philosopher 1% PSM, ion and peptide FDR, at least one non-decoy target protein, reported Percolator probability ≥ 0.99 and one highest-probability row per scan. Assignments were credited as in the ‘Metaproteome search and yield comparison’ section of the Methods; a sequence switch required an accepted match in both searches with a different I/L-normalized unmodified sequence. For MPNST, where the main application evaluated appended candidates in DIA, we ran matched FragPipe 22.0 non-specific HLA DDA searches (8–15 residues, 128 database slices, whole-sequence reversal decoys) on the eight DDA runs with the 626,602 reference targets alone and with the 1,607 appended candidates selected at 5% predicted error.

Across all three cohorts, 94.8–98.3% of AlphaNovo-only PSMs came from spectra left unassigned by the reference search, and sequence switches affected 0.002–0.272% of acquired MS2 spectra (0.049–1.38% of reference-identified spectra). All plasma and MPNST switches went to AlphaNovo-only peptides; in stool, 24,911 went to AlphaNovo-only peptides and 1 to a different reference peptide. Among switches to AlphaNovo-only sequences, one- or two-site N/D or Q/E substitutions and mass-equivalent or PTM-isobaric swaps accounted for 268 and 191 of 1,006 scans in plasma (547 distinct sequences), 2,421 and 876 of 24,911 in stool (21,614 distinct), and 0 and 1 of 9 in MPNST (8 distinct). In MPNST, 1,766 reference-identified scans (9.53%) fell below probability 0.99 in the extended search, separate from sequence switches.

**Supplementary Table S4.** Spectrum-level assignment transitions between reference-only (AN−) and AlphaNovo-extended (AN+) DDA searches across applications.

| Application (runs) | Native MS2 spectra | Accepted AN− | Accepted AN+ | AN-only from unassigned, *n* (%) | Sequence switches | Switches, % MS2 / % AN− | AN− lost, *n* (%) |
|---|---|---|---|---|---|---|---|
| Plasma (18) | 869,620 | 76,929 | 142,735 | 55,107 (98.21%) | 1,006 | 0.116% / 1.31% | 192 (0.25%) |
| Stool (48) | 9,147,406 | 1,810,891 | 2,343,579 | 451,740 (94.77%) | 24,912 | 0.272% / 1.38% | 5,947 (0.33%) |
| MPNST (8) | 504,388 | 18,525 | 19,696 | 508 (98.26%) | 9 | 0.002% / 0.049% | 1,766 (9.53%) |

All counts use native acquisition and scan pairs accepted as described above. AN-only totals are 56,113 (plasma), 476,651 (stool) and 517 (MPNST); the percentage in column five divides previously unassigned AN-only scans by total AN-only scans. Retained identical-sequence scans numbered 75,731 (plasma), 1,780,032 (stool) and 16,750 (MPNST); previously unassigned scans newly accepted as reference/shared numbered 10,891, 86,895 and 2,429.

### S2 Sequencing benchmarks

#### Four-species benchmark cohorts

The four-species evaluation comprised 45,572 reference PSMs from 45,562 unique spectra: *C. velia* (4,890 PSMs), *O. latipes* (13,930), *N. crassa* (13,345) and *P. tricornutum* (13,407). Reference PSMs were search identifications without a decoy flag and with a search probability of at least 0.99 (the FragPipe probability for *C. velia* and *O. latipes*, one minus the MaxQuant posterior error probability for *N. crassa* and *P. tricornutum*). *C. velia* and *O. latipes* were non-tryptic, with fewer than 50% of peptides ending in lysine or arginine; in *N. crassa*, 97.3% of reference PSMs carried at least one phosphorylation; and *P. tricornutum* was tryptic. AlphaNovo used 10 beams per decoder, evaluated the highest-ranked of 20 saved candidates per spectrum and retained its precursor-mismatch penalty in ranked curves. In the four- and nine-species comparisons, AN ranked candidates using the default calibrated probability of the confidence head and AlphaNovo uncalibrated (ANU) ranked them using the uncalibrated score derived from beams; recall and precision without a score cutoff do not depend on the ranking and are shown once as AN.

#### Acquisition-only benchmark inputs

A benchmark that gives models the precursor mass or charge assigned by the database search gives them information that a de novo run does not have. For Fig. 2, precursor *m* /*z* and charge therefore came from the original acquisitions alone: DDA metadata for Thermo RAW inputs, with the reader’s recorded isolation-centre fallback when monoisotopic *m* / *z* was absent, and selected-ion metadata for mzML inputs. Recorded isolation target *m*/ *z* and lower and upper offsets supplied AlphaNovo’s window bounds, which had to be complete and valid for every input spectrum. Spectra without a recorded charge were not given the search-assigned charge: they were left out of inference and scored as missing predictions in the full reference denominator. Reference annotations were used only for cohort selection and scoring.

#### RNoVA discovery and sequencing

RNoVA has no fixed modification vocabulary: it first discovers the modifications present in a dataset and then sequences with them [S15]. Using the authors’ released checkpoints, we applied 1% path FDR, Unimod annotation, discovery of the top 10 modifications and greedy SeqFiller decoding with batch size one. Discovery used each complete species dataset or HLA acquisition; the modification benchmark used one sequence-blind pool of 112,039 charge-known physical spectra, deduplicated across all 75 groups by original acquisition file and scan. The discovered modifications were fixed before scoring and used neither reference labels nor search-based spectrum calibration. SeqFiller’s named-token lookup was extended to read unmodified residue masses plus site-compatible deltas from the same Unimod catalogue, leaving discovery, candidate identities and order, and the authors’ molecular-formula table unchanged. We scored raw stage-five predictions without peptide-FDR filtering, using summed native token Q-scores for confidence ranking.

#### Benchmark statistics

Several spectra often come from one peptide, so bar intervals resample peptides rather than spectra. Unless stated otherwise, they are 95% percentile intervals from 5,000 bootstrap replicates (seed 42) of I/L-normalized backbones with all their spectra, with the same draws for every model. Non-tryptic species were pooled before resampling. Curve bands are pointwise 95% intervals from 5,000 bootstrap replicates of spectra or PSMs within each species, with seeds derived from base 42 for each model and panel; tails lacking full bootstrap support are not drawn.

Modification panels scored every prediction with the same matching as the species benchmark (see ‘Sequencing benchmarks and comparators’ section of the Methods) and the bootstrapping described above. Training associations were summarized by descriptive Spearman correlations over the overlapping modification groups.

**Fig. S6.**
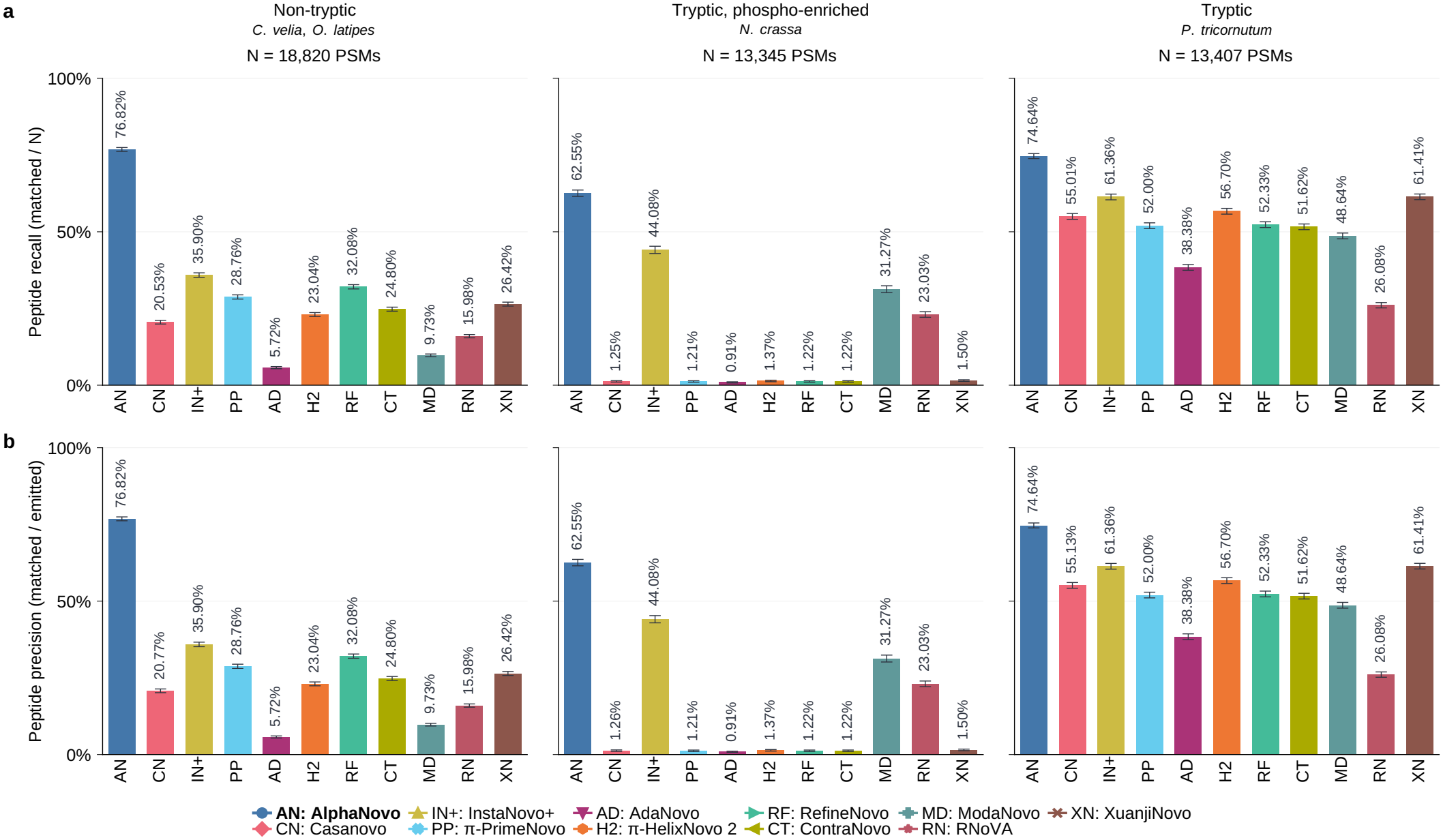
Four-species peptide sequencing accuracy. **a**, Peptide mass recall; **b**, peptide mass precision, computed against the search engine results as in the ‘Sequencing benchmarks and comparators’ section. The reference population (*N*) comprises 18,820 non-tryptic PSMs, 13,345 tryptic phospho-enriched PSMs and 13,407 tryptic PSMs, for a total of 45,572 PSMs from 45,562 distinct spectra. Error bars show 95% intervals as in Supplementary Methods S2. Recall and precision coincide when a model emits a prediction for every reference PSM. In column order, Casanovo abstained on 220, 50 and 30 PSMs, AdaNovo on 0, 0 and 2, and ModaNovo on 1, 0 and 0. The other eight models emitted predictions for every PSM.

**Fig. S7.**
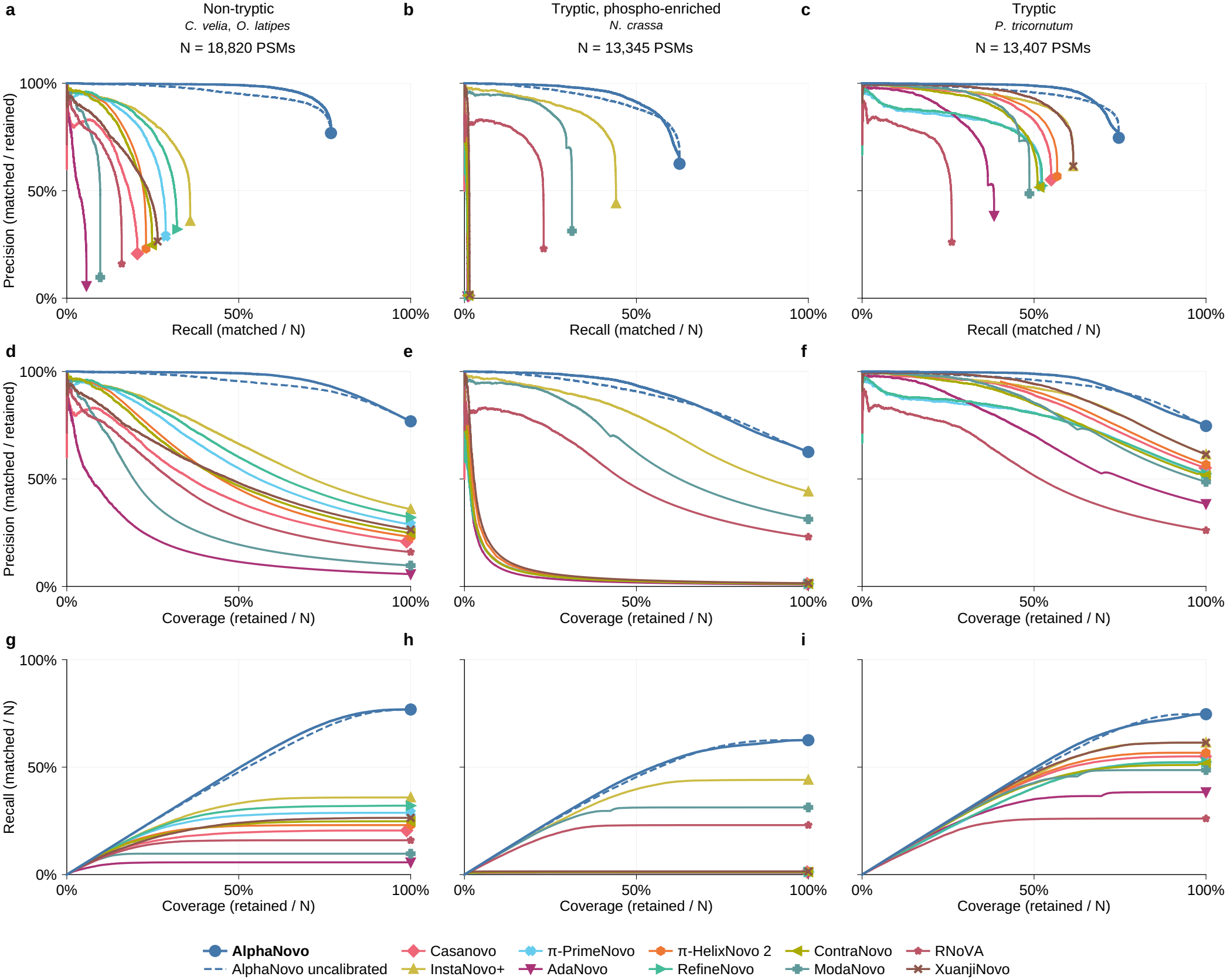
Four-species sequencing performance across all score thresholds. Peptide mass precision–recall (**a**–**c**), precision–coverage (**d**–**f**) and recall–coverage (**g**–**i**) curves for AlphaNovo ranked by its confidence head, AlphaNovo ranked by the uncalibrated beam score (dashed) and 10 published models. The columns show non-tryptic *C. velia* and *O. latipes*, tryptic phospho-enriched *N. crassa* and tryptic *P. tricornutum*. Recall, precision and coverage follow the ‘Sequencing benchmarks and comparators’ section. Curves show empirical estimates without confidence intervals.

**Supplementary Table S5.** Comparison of InstaNovo checkpoints across sequencing benchmarks. InstaNovo+ exceeded InstaNovo-P on every benchmark and is the InstaNovo variant in the main comparison.

| Benchmark | Checkpoint | Reference PSMs | Recall (%) [95% CI] | Precision (%) [95% CI] |
|---|---|---|---|---|
| Non-tryptic species (pooled) | InstaNovo+ | 38,706 | 31.09 [30.62, 31.58] | 31.09 [30.62, 31.58] |
|  | InstaNovo-P | 38,706 | 17.91 [17.52, 18.32] | 17.91 [17.52, 18.32] |
| *N. crassa* | InstaNovo+ | 15,507 | 43.35 [42.28, 44.41] | 43.35 [42.28, 44.41] |
|  | InstaNovo-P | 15,507 | 40.01 [38.93, 41.07] | 40.03 [38.95, 41.08] |
| Tryptic *P. tricornutum* | InstaNovo+ | 19,671 | 58.56 [57.81, 59.32] | 58.56 [57.81, 59.32] |
|  | InstaNovo-P | 19,671 | 49.12 [48.37, 49.87] | 49.15 [48.40, 49.90] |
| HLA class I (full) | InstaNovo+ | 615,133 | 91.62 [91.49, 91.75] | 91.62 [91.49, 91.75] |
|  | InstaNovo-P | 615,133 | 80.82 [80.62, 81.02] | 80.82 [80.62, 81.02] |
| HLA class I (deleaked) | InstaNovo+ | 49,444 | 91.75 [91.33, 92.17] | 91.75 [91.33, 92.17] |
|  | InstaNovo-P | 49,444 | 80.86 [80.13, 81.61] | 80.86 [80.13, 81.61] |
| HLA class II (full) | InstaNovo+ | 484,857 | 60.03 [59.58, 60.46] | 60.03 [59.58, 60.46] |
|  | InstaNovo-P | 484,857 | 35.97 [35.52, 36.41] | 35.97 [35.52, 36.41] |
| HLA class II (deleaked) | InstaNovo+ | 66,139 | 56.60 [55.49, 57.65] | 56.60 [55.49, 57.65] |
|  | InstaNovo-P | 66,139 | 33.21 [32.10, 34.29] | 33.21 [32.10, 34.29] |
| Nine species (full) | InstaNovo+ | 779,879 | 72.72 [72.29, 73.15] | 72.72 [72.29, 73.15] |
|  | InstaNovo-P | 779,879 | 61.94 [61.47, 62.40] | 61.94 [61.47, 62.40] |
| Nine species (strict subset) | InstaNovo+ | 7,169 | 17.25 [15.28, 19.52] | 17.25 [15.28, 19.52] |
|  | InstaNovo-P | 7,169 | 3.58 [2.95, 4.27] | 3.58 [2.95, 4.27] |

Recall and precision follow the ‘Sequencing benchmarks and comparators’ section. Counts represent reference PSMs and are repeated for the two checkpoints evaluated on the same spectra. This checkpoint comparison retains the original four-species cohorts, including the three *N. crassa* and four *P. tricornutum* duplicate PSMs and the PSMs with a decoy label or a search probability below 0.99 that Fig. 2 excludes. Bracketed values are absolute 95% intervals as in Supplementary Methods S2; rates remain weighted by spectra. The non-tryptic population pools *C. velia* and *O. latipes*; full and filtered benchmark conditions overlap. The 7,169-spectrum nine-species subset excludes unmodified I/L-equivalent sequences in the predefined union of recorded training and validation lists, including the InstaNovo phospho corpus. Phosphorylated S/T/Y groups are included in Supplementary Fig. S8 rather than duplicated here.

#### S2.1 Modification benchmarking

The holdout comprised 12,341 peptide backbones across modifications and charges; modification types were not withheld. Reference annotations comprised 75 overlapping modification groups of 3–5,000 labelled spectra each (58 with ≥200). The modification benchmark groups held-out spectra by the modifications of their reference peptide, excluding tokens equivalent to unmodified residues and merging modifications of equal mass to four decimals. Each group needed at least three labelled spectra and was capped at 5,000, sampled to preserve project and charge proportions by the largest-remainder method (seed 42).

Appearances from 11 acquisition files lacking isolation widths (177) were excluded for all models, and repeated labels of the same spectrum, peptide, modifications and sites within a group (2,638) were counted once. All 75 groups retained 137,527 spectrum appearances, including 706 with unknown acquisition charge scored as missing predictions; a spectrum can appear in more than one group. The 58 groups with at least 200 labelled spectra contained 136,618 spectrum appearances. AlphaNovo used the recorded isolation bounds for every charge-known spectrum appearance. No model saw the reference modifications, and every model received the same acquisition-derived precursor *m*/ *z* and charge. The displayed models were the 11 in Methods, plus InstaNovo-P and *π*-PrimeNovo-PTM. InstaNovo-P used the released phospho v1.0.0 weights with five-beam knapsack decoding and no diffusion refinement (seed 101) for this benchmark and the checkpoint comparison (Supplementary Table S5). Training representation was measured by counts of observed and augmented records and distinct backbones, counting each peptide once per modification type.

**Supplementary Table S6.** Modification vocabularies of the benchmarked sequencing models.

| Model | Vocabulary | Standard AAs | Mod. tokens | Site-specific entries | Named types |
|---|---|---|---|---|---|
| AlphaNovo | Fixed | 20 | 163 | 165 | 87 |
| Casanovo | Fixed | 19 | 8 | 8 | 6 |
| InstaNovo+ | Fixed | 20 | 10 | 7 | 7 |
| *π*-PrimeNovo | Fixed | 19 | 8 | 4 | 6 |
| AdaNovo | Fixed | 19 | 8 | 4 | 6 |
| *π*-HelixNovo 2 | Fixed | 19 | 8 | 4 | 6 |
| RefineNovo | Fixed | 19 | 8 | 4 | 6 |
| ContraNovo | Fixed | 19 | 8 | 4 | 6 |
| ModaNovo | Fixed | 19 | 20 | 20 | 12 |
| XuanjiNovo | Fixed | 19 | 8 | 4 | 6 |
| RNoVA | Open discovery | 20 | — | — | — |
| InstaNovo-P | Fixed | 20 | 7 | 7 | 4 |
| *π*-PrimeNovo-PTM | Fixed + mass-only | 19 | 9 | 4 | 6 |

Standard AAs count distinct unmodified amino acid tokens. Each modification token counts once, including compound and mass-only tokens. Site-specific entries specify a residue or terminus. Two of AlphaNovo’s entries, deamidated asparagine and glutamine, share tokens with aspartic acid and glutamic acid, respectively. Named types count single AlphaBase/Unimod modifications once across sites. Gln cyclization to pyroglutamate and ammonia loss count separately. The compound N-terminal carbamylation plus ammonia loss (+25.980 Da) and *π*-PrimeNovo-PTM’s site-unrestricted phosphorylation mass token B (+79.966331 Da) are excluded from named types. ModaNovo’s zero-mass stop token is excluded. Dashes indicate RNoVA’s dataset-dependent vocabulary, with up to 10 Unimod candidates selected per dataset or pool. Supplementary Data 4 lists checkpoints, site rules and individual tokens.

**Fig. S8.**
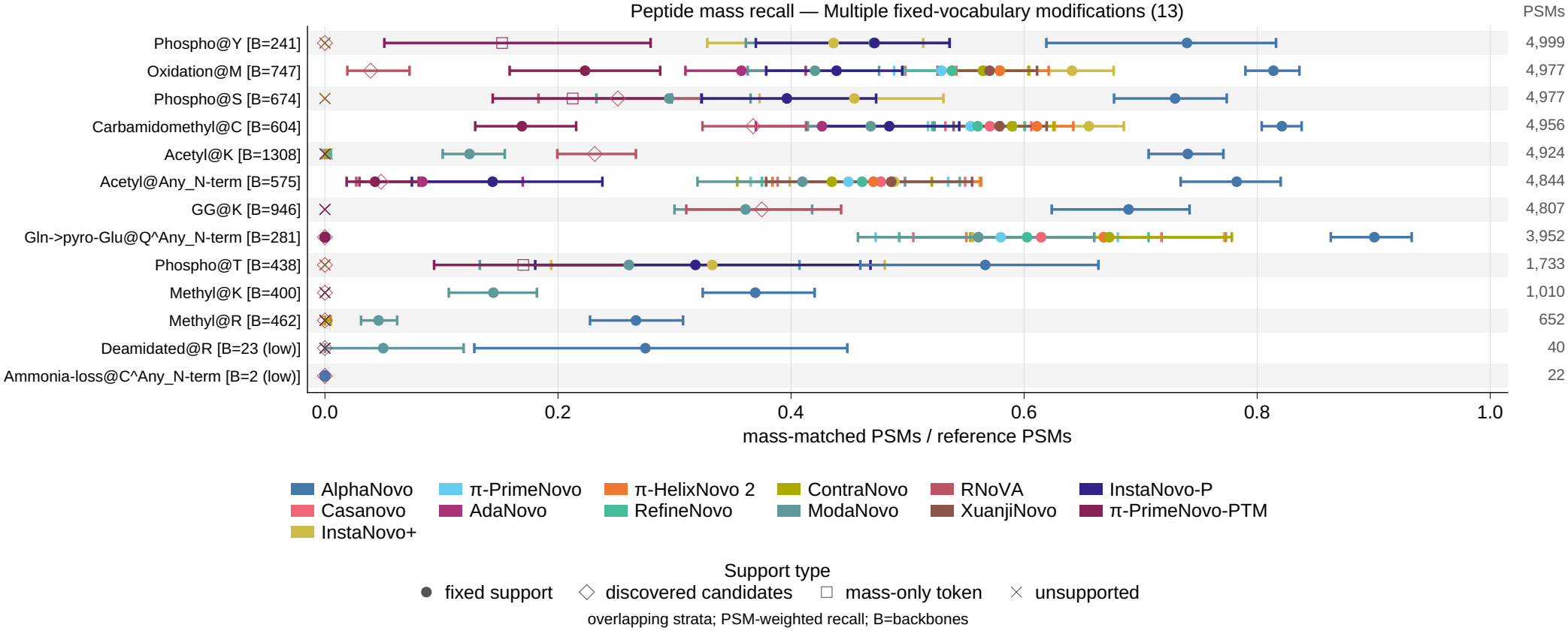
Peptide recall across modifications shared by multiple fixed vocabularies. Peptide mass recall for AlphaNovo and 12 other model variants across the 13 site-specific modifications represented by at least two fixed-vocabulary models on spectra withheld from training, including two groups with fewer than 200 labelled PSMs. Together with Supplementary Fig. S9, this covers all 75 overlapping modification groups (including 17 with fewer than 200 labelled PSMs). Filled circles denote fixed-vocabulary support, open squares mass-only token support, open diamonds open discovery and sequencing, and crosses unsupported modifications. These symbols describe model capabilities; peptide predictions are judged separately by mass matching. Recall follows the ‘Sequencing benchmarks and comparators’ section; peptide mass precision is reported in Supplementary Data 4. Error bars show 95% intervals as in Supplementary Methods S2, omitting degenerate intervals or those lacking full bootstrap support. Exact reference-PSM counts appear at right; B denotes distinct peptide backbones within each modification type, with ‘low’ marking fewer than 32 backbones. Rates for sparsely sampled groups are descriptive.

**Fig. S9.**
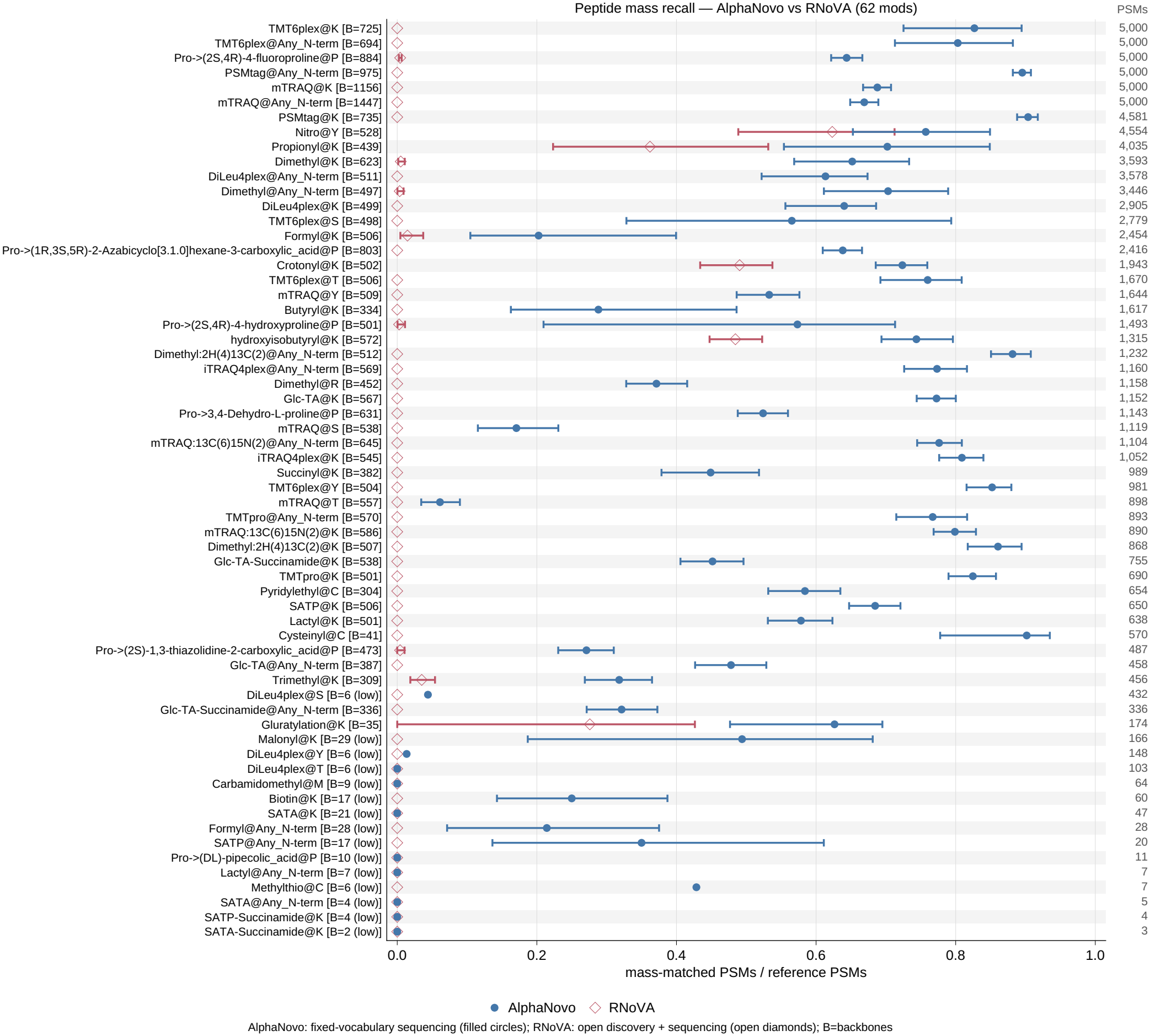
Peptide recall across modifications unique to AlphaNovo’s fixed vocabulary. Peptide mass recall for AlphaNovo (fixed-vocabulary sequencing, filled circles) and RNoVA (open discovery and sequencing, open diamonds) across the 62 site-specific modifications supported only by AlphaNovo’s fixed vocabulary, including 15 groups with fewer than 200 labelled PSMs. Chemical labels and synthetic modifications are included. Recall denominator, 95% paired backbone-bootstrap intervals, right-hand reference-PSM counts and backbone counts (B, with ‘low’ marking fewer than 32 backbones) follow Supplementary Fig. S8. Peptide mass precision and scores for all 13 model variants are provided in Supplementary Data 4; rates for sparsely sampled groups are descriptive.

**Fig. S10.**
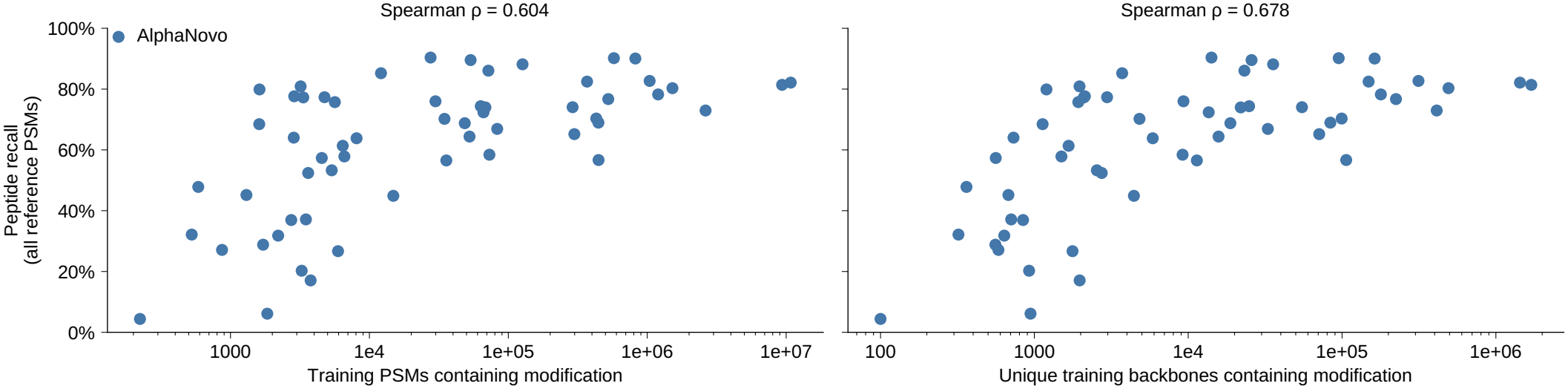
Peptide recall and training counts for each modification type. Each point represents one of the 58 site-specific modifications with at least 200 labelled spectra withheld from training. AlphaNovo peptide recall is plotted against the number of training spectrum records containing the modification (left) and distinct unmodified peptide backbones associated with it (right), with logarithmic horizontal axes. Counts use the 117,801,015 records of the evaluated checkpoint’s training split. Repeated sites within a peptide are counted once. Descriptive Spearman correlations are *ρ* = 0.604 and 0.678, respectively; no significance tests were performed because modification groups overlap.

#### S2.2 HLA benchmark search settings

HLA benchmark searches used lengths 8–30, charges 1–5, precursor masses 200–4,600 Da, precursor tolerance ±6 ppm and fragment tolerance 20 ppm with mass calibration and optimization. Variable modifications were methionine oxidation (at most two), protein N-terminal acetylation and cysteine carbamidomethylation, with at most three per peptide and none fixed. PSM, ion and peptide FDRs were each 1%; protein FDR was disabled.

##### HLA reference searches and motifs

PXD006939 [S16] was excluded from training, but its peptides can also occur in other training deposits. The evaluation therefore kept only reference PSMs with Percolator probability above 0.99 whose I/L-normalized backbones were absent from the extended corpus of 12,340,905 backbones, across 31 class I and 39 class II runs. None of the retained backbones occurs among the 14,344,118 training backbones of the evaluated AlphaNovo checkpoint. Both HLA classes compared the same 11 models. We deduplicated PSMs based on sequence, charges and modifications. The benchmarking panels of Fig. 2 subset class I lengths between 8 and 11 AAs (11,989 backbones) and used all class II lengths (15,329 backbones). Reference searches used FragPipe 23.1/MSFragger 4.3, MSBooster, Percolator and Philosopher 5.1.2 with 42,505 Swiss-Prot human entries/isoforms (2024_01), 230 contaminants, 27,664 HLA allele proteins (IPD-IMGT/HLA release 3.66.0 [S17]), 51,259 bovine proteins (UniProt reference proteome UP000009136 with isoforms), 12 mouse immunoglobulin constant chains, four *S. aureus* protein A sequences and reverse decoys. The added sequences cover the HLA chains, fetal bovine serum and the immunoaffinity reagents. Unspecific searches used the settings above.

Peptides of nine residues identified in the class I search were assigned by NetMHCpan-4.2 eluted ligand rank ≤2% [S18]; paired predictions required nine residues with binding filtering disabled. Class II cores used NetMHCIIpan-4.3 rank ≤5% independently for search/prediction [S19], requiring a unique contiguous core of nine residues and padding up to three flanking residues for display. Sequence identity filtering was disabled for both classes. Retained/eligible pairs were 3,592/3,597 (B*15:01), 5,067/5,074 (B*07:02), 15,167/15,287 (DRB1*11:01) and 4,410/4,477 (DRB1*08:01).

To build the motif mirror plots, for each allele we built two motifs from the same spectra, one from the peptides identified by database search and one from the sequences predicted for those spectra. Motif agreement is then calculated as the Spearman correlation between search-derived and predicted residue frequencies at each position, averaged across positions with weights given by the information content of the search-derived motif. Residue frequencies used PSM weights and zero pseudocounts. Motif agreement is

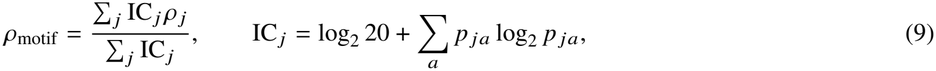

where *p* _*ja*_ is residue frequency derived from search identifications and *ρ* _*j*_ its Spearman correlation with predicted frequencies. Merging I/L gave 19 classes with the log_2_ 20 convention retained. Class II correlations used core positions; logos display I as L.

#### S2.3 Context of HLA benchmark performance

HLA ligands and non-tryptic digestion products both lack tryptic cleavage constraints, yet AlphaNovo was more accurate on the HLA benchmarks. To find out why, we compared the cohorts by their proximity to training sequences, peptide length and fragment evidence.

The comparison used the 49,444 class I and 66,139 class II reference PSMs of the HLA benchmark and the 18,820 non-tryptic PSMs of *C. velia* and *O. latipes*. For Supplementary Table S7 and Supplementary Fig. S11, saved AlphaNovo and InstaNovo+ predictions were scored with the benchmark’s mass-matching rule, retaining complete reference and predicted modifications, without a confidence threshold. Proximity to the 14,344,118 audited training backbones used overlapping categories of one edit, contiguous nesting covering ≥80% of the longer sequence and exact shared segments. For the length-weighted comparison, prevalence of training relatives was averaged equally over exact lengths 8–11 for class I and 12–18 for class II. Minimum edit distance used unit-cost insertions, deletions and substitutions after I/L normalization, with distances ≥5 pooled before computing rates and intervals. Spectrum overlap required matching raw file names and indices. The length-stratified accuracy analysis used the benchmark AlphaNovo predictions with exact I/L-equivalent backbone matching, ignoring modifications. Fragment evidence used 4,000 spectra per cohort (seed 20260917), matching reference b/y ions without neutral losses within 0.05 Da at charges 1 to min (2, max (1, *z* −1)) for precursor charge *z*. Intervals followed Supplementary Methods S2, resampling backbones with all their PSMs within each cohort and sharing draws between models and overlapping subsets.

The audited training corpus contained no evaluated backbone or recorded spectrum identity, but close relatives were more frequent in both HLA classes, and one-edit relatives remained more frequent after equal weighting of exact peptide lengths (Supplementary Table S7).

Peptides with a one-edit training relative were recalled more often than those without, and the difference was larger for class II (95.29% versus 85.48%) than for class I (98.68% versus 96.44%). Without any one-edit relative or shared exact eight-residue segment, class I recall was still 93.59% (95% interval, 91.65–95.37; 1,779 PSMs from 776 peptides). Peptide recall and precision for both models are shown across minimum training-sequence distance in Supplementary Fig. S11.

**Supplementary Table S7.**
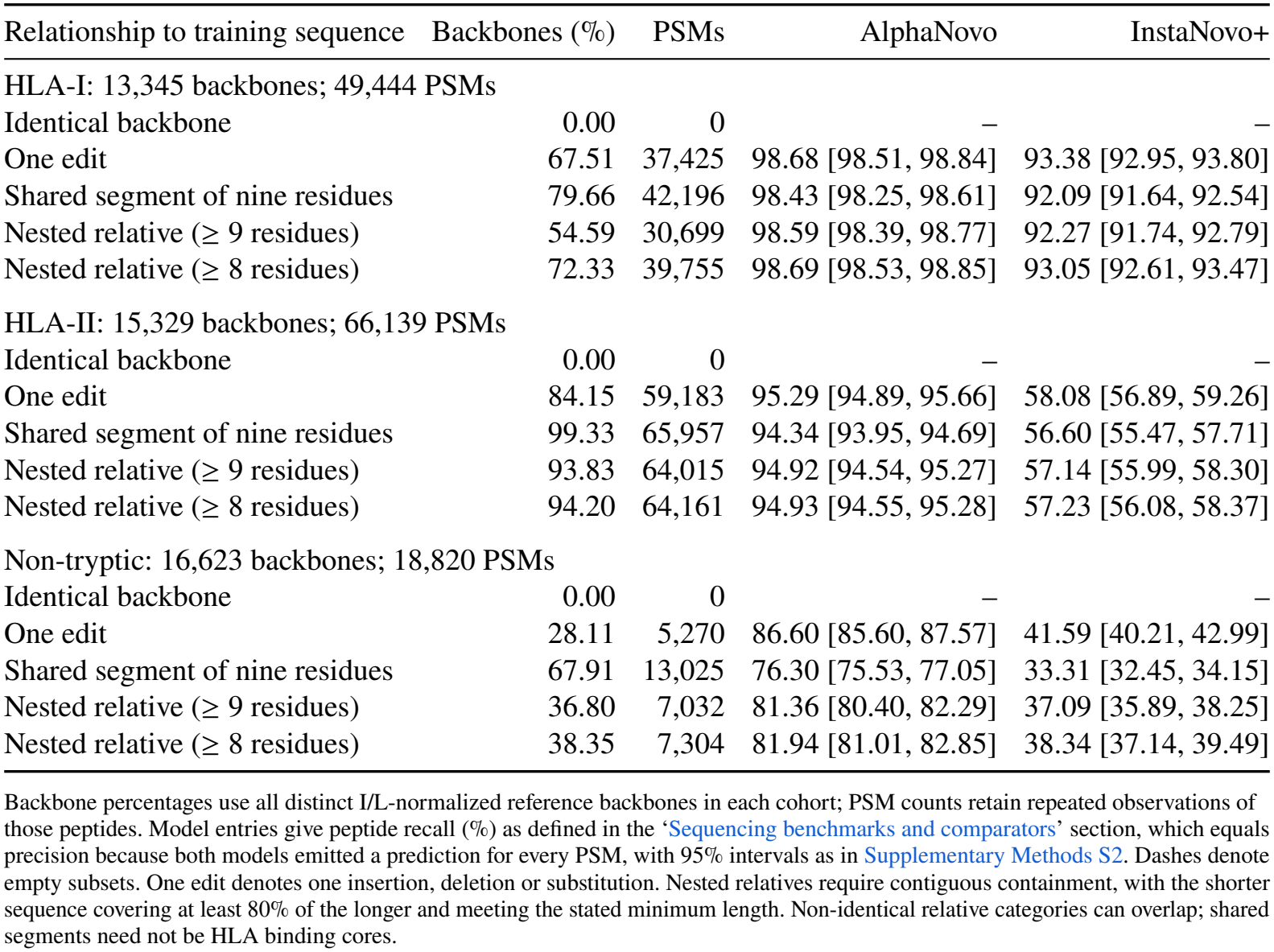
Training-relative prevalence and peptide recall and precision in the HLA and non-tryptic cohorts.

Length accounts for much of the class I difference: class I peptides were shorter than the non-tryptic peptides (median 9 versus 14 residues), and restricting both cohorts to 8–11 residues narrowed the accuracy gap from 21.90 to 4.77 percentage points under exact I/L-equivalent backbone matching. Both HLA classes also had more than twice the mean reference-matched b/y-ion intensity fraction of non-tryptic spectra. Cleavage coverage was higher for class I but similar for class II.

**Fig. S11.**
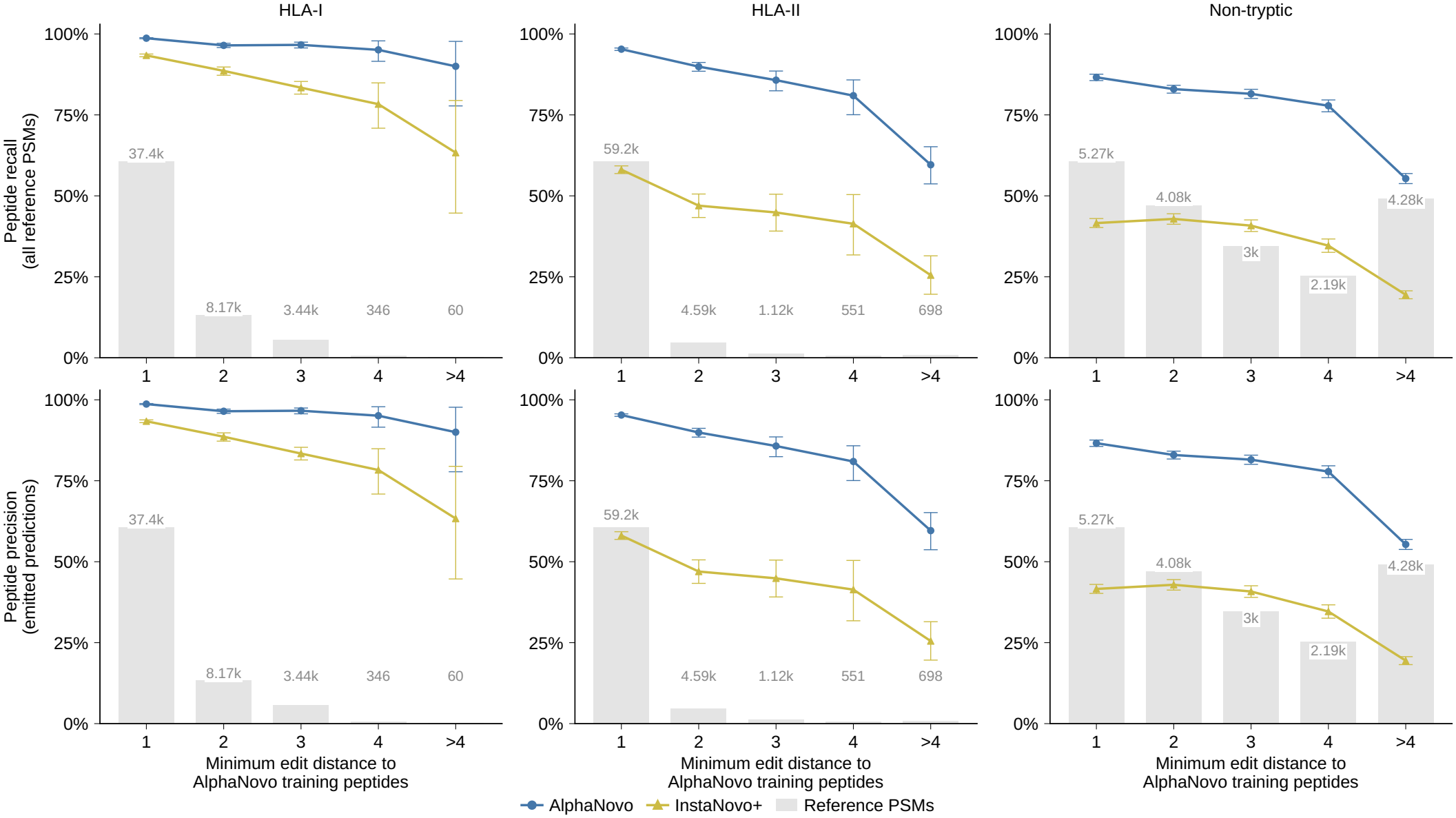
Peptide recall and precision across distance to AlphaNovo training sequences. AlphaNovo (blue circles) and InstaNovo+ (gold triangles) across HLA-I, HLA-II and pooled non-tryptic (*C. velia* and *O. latipes*) cohorts containing 49,444, 66,139 and 18,820 reference PSMs, respectively. The top row shows peptide recall and the bottom row peptide precision, per the ‘Sequencing benchmarks and comparators’ section. Both models emitted predictions for every PSM, so recall and precision coincide. Distance is the minimum unit-cost Levenshtein distance from each reference peptide to any AlphaNovo training backbone, after I/L normalization. Distances 1–4 are separate bins; distances ≥5 (labelled *>* 4) are pooled. Modifications are ignored for distance and retained for mass-based correctness. Grey bars show reference PSM counts on a separate scale within each cohort. Error bars are pointwise 95% intervals as in Supplementary Methods S2.

#### S2.4 Nine-species benchmark with training overlaps

The balanced nine-species release [S20] is a standard test of de novo sequencing, but its peptides overlap the training and validation data of the models compared here. We evaluated 10 models on all 779,879 reference PSMs with these overlaps retained, so the comparison includes peptides that models may have seen in training (Supplementary Fig. S12). Checkpoints and inference settings matched the four-species comparison, including recorded isolation-window bounds for AlphaNovo’s precursor-mismatch scoring penalty. AN ranked AlphaNovo’s predictions by the calibrated confidence head and ANU by the uncalibrated beam score. The confidence-head predictions came from a separate decode with the same weights; their first candidates matched the beam-score decode on 99.5% of spectra, and bars show the confidence-head decode. Precursor *m*/ *z* and charge were checked against all 150 original RAW acquisitions, and no model received reference annotations. Metrics and confidence thresholds followed Methods, with native omissions counted as misses in the full reference denominators. Bar and band intervals followed Supplementary Methods S2, sharing draws across models.

**Fig. S12.**
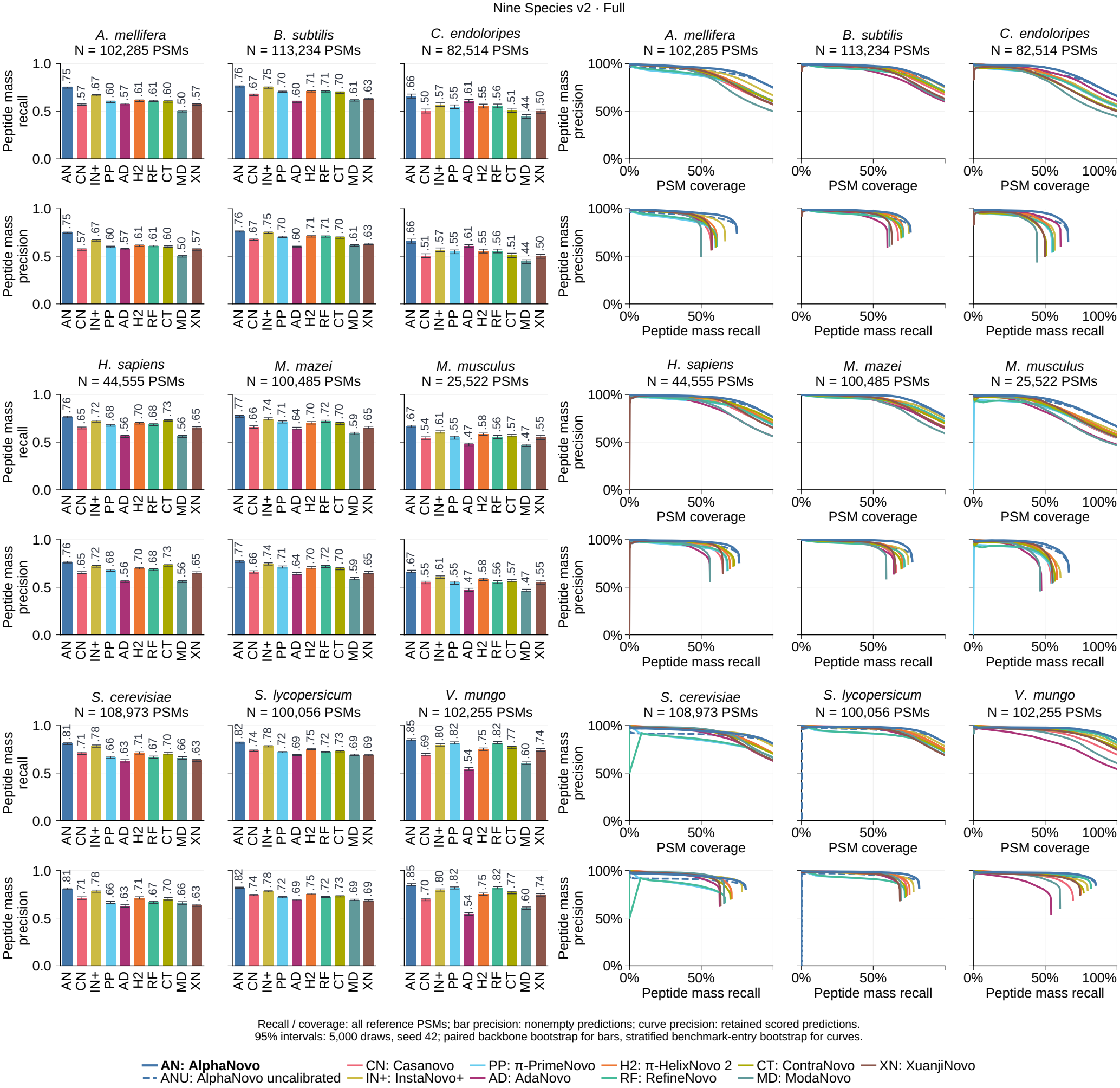
Sequencing performance on the full nine-species benchmark. All 779,879 reference PSMs are included, retaining training and validation peptide overlaps. Left, peptide mass recall (upper) and precision (lower); right, confidence-ranked precision–coverage (upper) and precision–recall (lower) curves, for each species. AN ranks AlphaNovo’s predictions by its calibrated confidence head and ANU (dashed) by the uncalibrated beam score. Recall, precision and coverage follow the ‘Sequencing benchmarks and comparators’ section. Error bars and shading show 95% intervals as in Supplementary Methods S2; evaluation settings are described in Supplementary Methods S2.4.

#### S2.5 ProteoBench de novo sequencing assessment

ProteoBench scores public submissions with one shared procedure [S21], which allows comparison with models that we did not run ourselves. We evaluated AlphaNovo on its full DDA-HCD resource [S20] using 10 beams per decoder and 50 ppm precursor tolerance, without confidence or relative-intensity filtering. We used native ProteoBench 0.18.5 scoring after normalizing equivalent initial-pyroglutamine annotations. Four first candidates placed a terminal modification inside the peptide, which ProForma cannot represent; their spectra were counted as unidentified. Excluding sequences in the recorded union of training and validation lists would leave less than 1% of the labelled spectra, so the comparison kept the full resource with these overlaps. XuanjiNovo, which is not among the public submissions, was scored with the same ProteoBench version on its nine-species predictions (Methods), whose spectra are identical to the resource’s; as it reports no per-residue scores, ProteoBench assigned its peptide score to every residue. Comparison metrics are in Supplementary Table S8 and precision–coverage data in Supplementary Data 3.

**Fig. S13.**
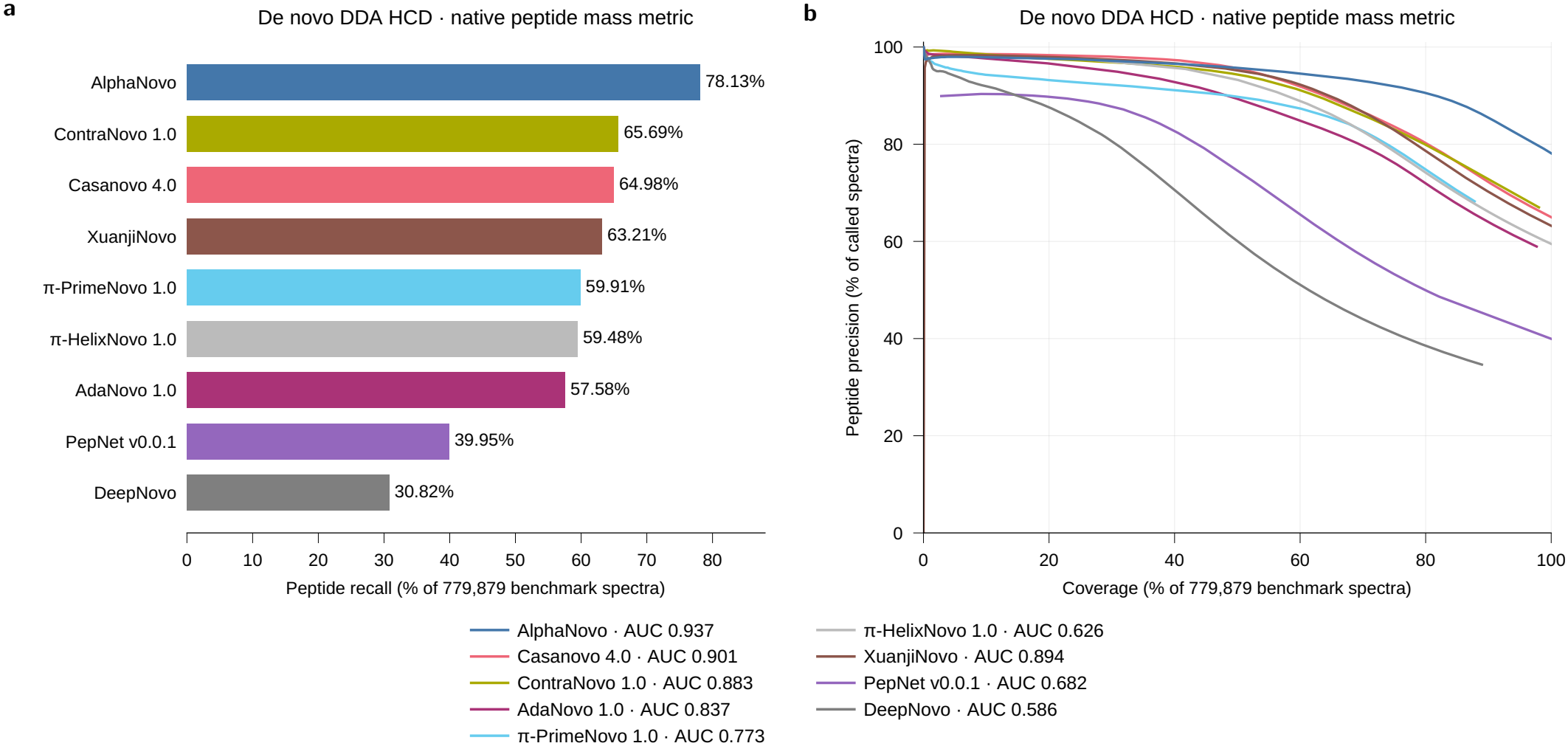
De novo sequencing performance on ProteoBench DDA-HCD. **a**, Peptide mass recall on all 779,879 reference spectra. **b**, Native peptide mass precision–coverage curves for AlphaNovo, XuanjiNovo and seven public submissions; the legend reports the area under each precision–coverage curve (AUC). Run settings are described in Supplementary Methods S2.5; source data are in Supplementary Data 3.

**Supplementary Table S8.** ProteoBench DDA-HCD peptide mass metrics on 779,879 reference spectra.

| Method | Version | Precision (%) | Recall (%) | Coverage (%) | AUC |
|---|---|---|---|---|---|
| AlphaNovo | — | 78.13 | 78.13 | 100.00 | 0.94 |
| Casanovo | 4.0 | 64.98 | 64.98 | 100.00 | 0.90 |
| XuanjiNovo | — | 63.21 | 63.21 | 100.00 | 0.89 |
| ContraNovo | 1.0 | 67.00 | 65.69 | 98.05 | 0.88 |
| AdaNovo | 1.0 | 58.94 | 57.58 | 97.69 | 0.84 |
| *π*-PrimeNovo | 1.0 | 68.24 | 59.91 | 87.80 | 0.77 |
| PepNet | v0.0.1 | 39.95 | 39.95 | 100.00 | 0.68 |
| *π*-HelixNovo | 1.0 | 59.49 | 59.48 | 100.00 | 0.63 |
| DeepNovo | Unspecified | 34.64 | 30.82 | 88.96 | 0.59 |

AlphaNovo and XuanjiNovo were scored locally; the other metrics and software versions come from their public ProteoBench submissions. AUC, area under the peptide mass precision–coverage curve.

### S3 Entrapment analysis and DIA evidence

#### Entrapment sample preparation

The entrapment experiments used tryptic digests retained from the study by Müller et al. [S22], which describes sample origin, lysis and digestion. The nine organisms were *Deinococcus radiodurans, Danio rerio, Drosophila melanogaster, Escherichia coli, Gallus gallus, Granulicella tundricola, Halobacterium* sp., *Oryctolagus cuniculus* and *Phaeodactylum tricornutum*. Peptides were purified on SDB-RPS StageTips and 500 ng was loaded on Evotips (Evosep) per injection.

#### Paired entrapment LC–MS acquisition

Each digest was measured once by DDA and once by DIA on an Evosep Eno coupled to an Orbitrap Astral mass spectrometer (Thermo Fisher Scientific). Both acquisitions used the 60-samples-per-day method (22.4 min). The ion source settings, FAIMS compensation voltage and MS1 settings were as described for the corresponding plasma acquisitions (Supplementary Methods S4). DIA MS2 used 300 isolation windows of 2 Th each over *m*/*z* 380–980. The remaining DIA settings were as described for plasma.

#### Entrapment DIA search settings

Entrapment sequences are expected to be absent from the sample, so each accepted entrapment is a false identification, and their count estimates the false discovery proportion among appended candidates (Methods). Interpreting foreign entrapments assumes no contamination or carry-over. Each run was searched separately, without effective match-between-runs, with the tryptic library settings of Supplementary Methods S1.9. Reports were exported at q value 0.1, and precursor detections were filtered at the plotted q-value cutoffs, with and without PEP ≤ 0.01. Appended candidates and entrapment sequences were included only in the modified forms that AlphaNovo predicted with a score at or above the target species’ cutoff; foreign entrapment forms came from the donor species’ predictions, and shuffled entrapment sequences carried the modifications of their parent residues. Peptidoform scoring and two-pass library generation were enabled; FASTA reannotation and normalization were disabled, and mass accuracy and scan windows were determined separately for each run. For DIA, FDP estimates were calculated for each of the nine experiments at each q-value threshold, with and without filtering accepted precursor detections at PEP ≤ 0.01, and curves show their arithmetic mean. Shaded bands are pointwise 95% percentile intervals of the mean over the nine searches from 20,000 bootstrap replicates (seed 42), each redrawing panel members with replacement (candidate–control pairs for shuffled entrapment) while keeping the reported scores.

#### Entrapment counting scope

Entrapment counts matched accepted sequences to screened input parents after I/L normalization; counts and *r* were restricted to parents of 9–30 residues, because longer parents were absent from the library. Counts are distinct accepted I/L-normalized screened parent peptides of 9–30 residues, excluding reference-shared assignments, and *r* is the ratio of screened entrapment to candidate parent sequences. Lower estimates are 100*N*_*E*_ / (*N*_*T*_ + *N*_*E*_) ; combined estimates follow Methods. The implemented *r* counts screened parent sequences (1 for shuffles and 0.949–1.049 for foreign panels), which approximates the ratio of searched hypotheses. Under the entrapment assumptions, the combined estimate bounds the FDR of accepted candidates in expectation; it covers the entrapment search itself, not application searches without entrapments.

#### Entrapment DDA search settings

Entrapment DDA spectra were converted to mzML with ThermoRawFileParser 1.5.0. Entrapment DDA searches used the settings of the metaproteome searches (Supplementary Methods S5): reference proteins, appended candidates and entrapment sequences were digested together, so candidates and entrapments containing more than one internal Lys or Arg were searched as their tryptic pieces. Unlike the DIA libraries, appended sequences were not restricted to their predicted modified forms. Philosopher PSM, ion and peptide FDR thresholds varied jointly. The searched runs were those used to generate the candidates. The additional filter required an accepted PSM with probability ≥ 0.99, and paired peptides were ranked by their best PSM probability. FragPipe reports PSM probability as one minus the Percolator PEP and discards PSMs below 0.5, so this filter equals Percolator PEP ≤ 0.01.

**Supplementary Table S9.** Per-species DIA entrapment counts and combined FDP estimates at q value ≤ 0.01, before and after the precursor PEP ≤ 0.01 filter.

|  |  | q value only |  |  | q value and PEP |  |  |
| Dataset | *r* | *N<sub>T</sub>* | *N<sub>E</sub>* | Combined (%) | *N<sub>T</sub>* | *N<sub>E</sub>* | Combined (%) |
|---|---|---|---|---|---|---|---|
| Foreign entrapments |  |  |  |  |  |  |  |
| D_radiodurans | 1.032 | 1,120 | 6 | 1.049 | 1,052 | 3 | 0.560 |
| D_rerio | 0.991 | 457 | 3 | 1.310 | 436 | 1 | 0.460 |
| Drosophila | 1.012 | 655 | 3 | 0.906 | 629 | 3 | 0.944 |
| E_coli | 1.021 | 854 | 7 | 1.610 | 773 | 1 | 0.256 |
| G_gallus | 1.003 | 1,159 | 6 | 1.028 | 1,123 | 1 | 0.178 |
| G_tundricola | 1.049 | 892 | 5 | 1.089 | 842 | 2 | 0.463 |
| Halobacterium_sp | 1.006 | 560 | 5 | 1.765 | 487 | 0 | 0.000 |
| O_cuniculus | 1.002 | 8,365 | 18 | 0.429 | 8,201 | 2 | 0.049 |
| P_tricornutum | 0.949 | 1,519 | 4 | 0.539 | 1,470 | 1 | 0.140 |
| Shuffled entrapments |  |  |  |  |  |  |  |
| D_radiodurans | 1.000 | 1,102 | 2 | 0.362 | 1,007 | 0 | 0.000 |
| D_rerio | 1.000 | 452 | 1 | 0.442 | 417 | 1 | 0.478 |
| Drosophila | 1.000 | 641 | 0 | 0.000 | 606 | 0 | 0.000 |
| E_coli | 1.000 | 830 | 2 | 0.481 | 738 | 0 | 0.000 |
| G_gallus | 1.000 | 1,134 | 4 | 0.703 | 1,068 | 0 | 0.000 |
| G_tundricola | 1.000 | 876 | 1 | 0.228 | 814 | 0 | 0.000 |
| Halobacterium_sp | 1.000 | 557 | 1 | 0.358 | 481 | 0 | 0.000 |
| O_cuniculus | 1.000 | 8,314 | 5 | 0.120 | 8,038 | 1 | 0.025 |
| P_tricornutum | 1.000 | 1,513 | 2 | 0.264 | 1,447 | 0 | 0.000 |

Counting follows Supplementary Methods S3. Curves average the nine per-species estimates with equal weights; the reported 96% candidate retention pools counts across both constructions. The source reports were exported at q value 0.1; the q-value and PEP filters above were applied to precursor detections before peptide deduplication.

**Supplementary Table S10.** Per-species DDA entrapment counts and combined FDP estimates at the simultaneous 1% PSM, ion and peptide FDR thresholds, before and after requiring an accepted PSM with Percolator probability ≥ 0.99.

|  |  | Search filters only |  |  | With probability filter |  |  |
| Dataset | *r* | *N<sub>T</sub>* | *N<sub>E</sub>* | Combined (%) | *N<sub>T</sub>* | *N<sub>E</sub>* | Combined (%) |
|---|---|---|---|---|---|---|---|
| Foreign entrapments |  |  |  |  |  |  |  |
| D_radiodurans | 1.032 | 1,100 | 3 | 0.536 | 1,052 | 0 | 0.000 |
| D_rerio | 0.991 | 493 | 1 | 0.407 | 463 | 0 | 0.000 |
| Drosophila | 1.012 | 664 | 2 | 0.597 | 629 | 0 | 0.000 |
| E_coli | 1.021 | 898 | 5 | 1.096 | 855 | 0 | 0.000 |
| G_gallus | 1.003 | 1,209 | 0 | 0.000 | 1,177 | 0 | 0.000 |
| G_tundricola | 1.049 | 896 | 1 | 0.218 | 858 | 0 | 0.000 |
| Halobacterium_sp | 1.006 | 594 | 4 | 1.334 | 581 | 0 | 0.000 |
| O_cuniculus | 1.002 | 8,364 | 6 | 0.143 | 8,155 | 1 | 0.024 |
| P_tricornutum | 0.949 | 1,509 | 1 | 0.136 | 1,459 | 0 | 0.000 |
| Shuffled entrapments |  |  |  |  |  |  |  |
| D_radiodurans | 1.000 | 1,099 | 1 | 0.182 | 1,045 | 0 | 0.000 |
| D_rerio | 1.000 | 493 | 2 | 0.808 | 461 | 0 | 0.000 |
| Drosophila | 1.000 | 665 | 2 | 0.600 | 625 | 0 | 0.000 |
| E_coli | 1.000 | 897 | 2 | 0.445 | 851 | 0 | 0.000 |
| G_gallus | 1.000 | 1,208 | 2 | 0.331 | 1,178 | 1 | 0.170 |
| G_tundricola | 1.000 | 895 | 1 | 0.223 | 864 | 0 | 0.000 |
| Halobacterium_sp | 1.000 | 592 | 8 | 2.667 | 579 | 0 | 0.000 |
| O_cuniculus | 1.000 | 8,362 | 9 | 0.215 | 8,100 | 1 | 0.025 |
| P_tricornutum | 1.000 | 1,509 | 4 | 0.529 | 1,454 | 0 | 0.000 |

Counting follows Supplementary Methods S3, as in Supplementary Table S9. Mean combined estimates fall from 0.50% to 0.003% for foreign and from 0.67% to 0.02% for shuffled controls. The probability filter retains 97% of candidates when counts are pooled across both constructions.

**Fig. S14.**
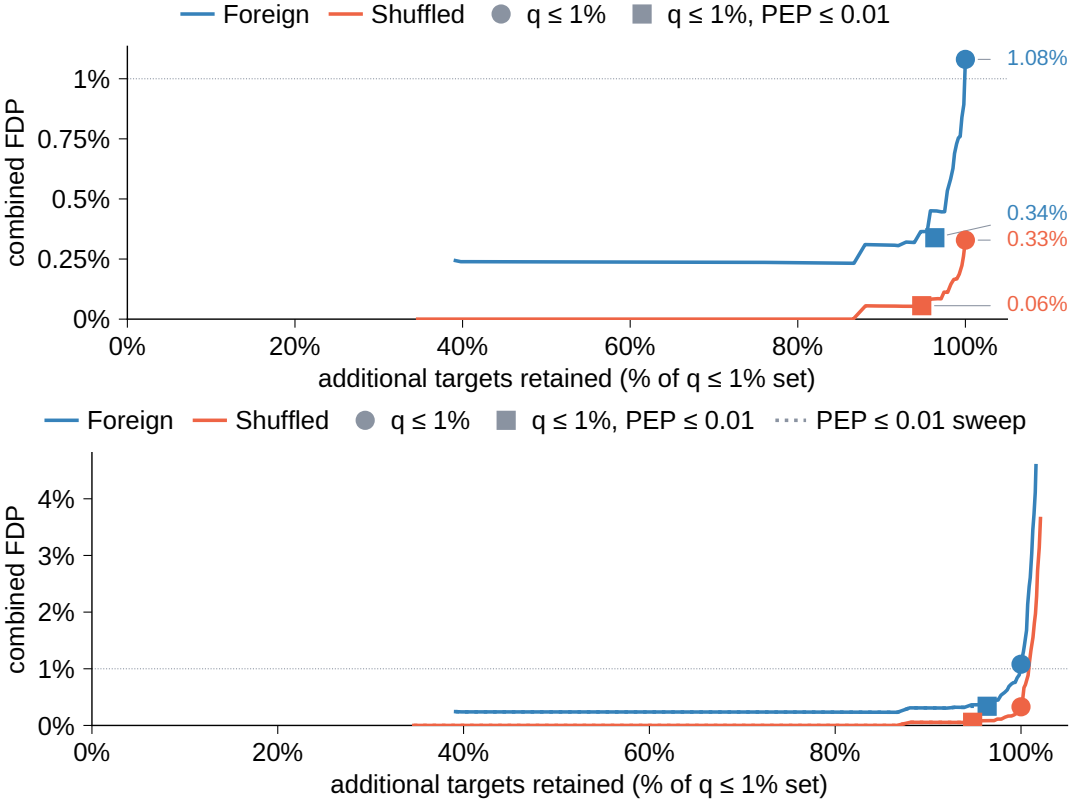
Combined entrapment FDP versus additional target retention. The upper panel shows the nine-species DIA q-cutoff sweep up to q value ≤ 0.01; the lower panel extends up to the exported cap of q value ≤ 0.1. Blue and coral solid curves show foreign and shuffled controls, connecting measured points without smoothing. Circles mark q value ≤ 0.01 without a PEP gate; squares additionally require precursor PEP ≤ 0.01 before peptide deduplication. Thin dotted curves in the lower panel apply the same PEP gate at every q cutoff; in both panels, the horizontal dotted line denotes nominal 1%. Discoveries follow the counting scope of Supplementary Methods S3. Retention pools accepted target counts separately for each control construction and divides by its pooled count at q value ≤ 0.01 without the PEP gate. FDP averages the nine species’ combined entrapment estimates with equal weights. The PEP gate retains 15,013/15,581 target peptides (96.35%) for foreign controls and 14,616/15,419 (94.79%) for shuffled controls (95.58%, reported as 96%, pooled across both constructions). Per-species counts and estimator definitions are in Supplementary Table S9 and Methods.

**Fig. S15.**
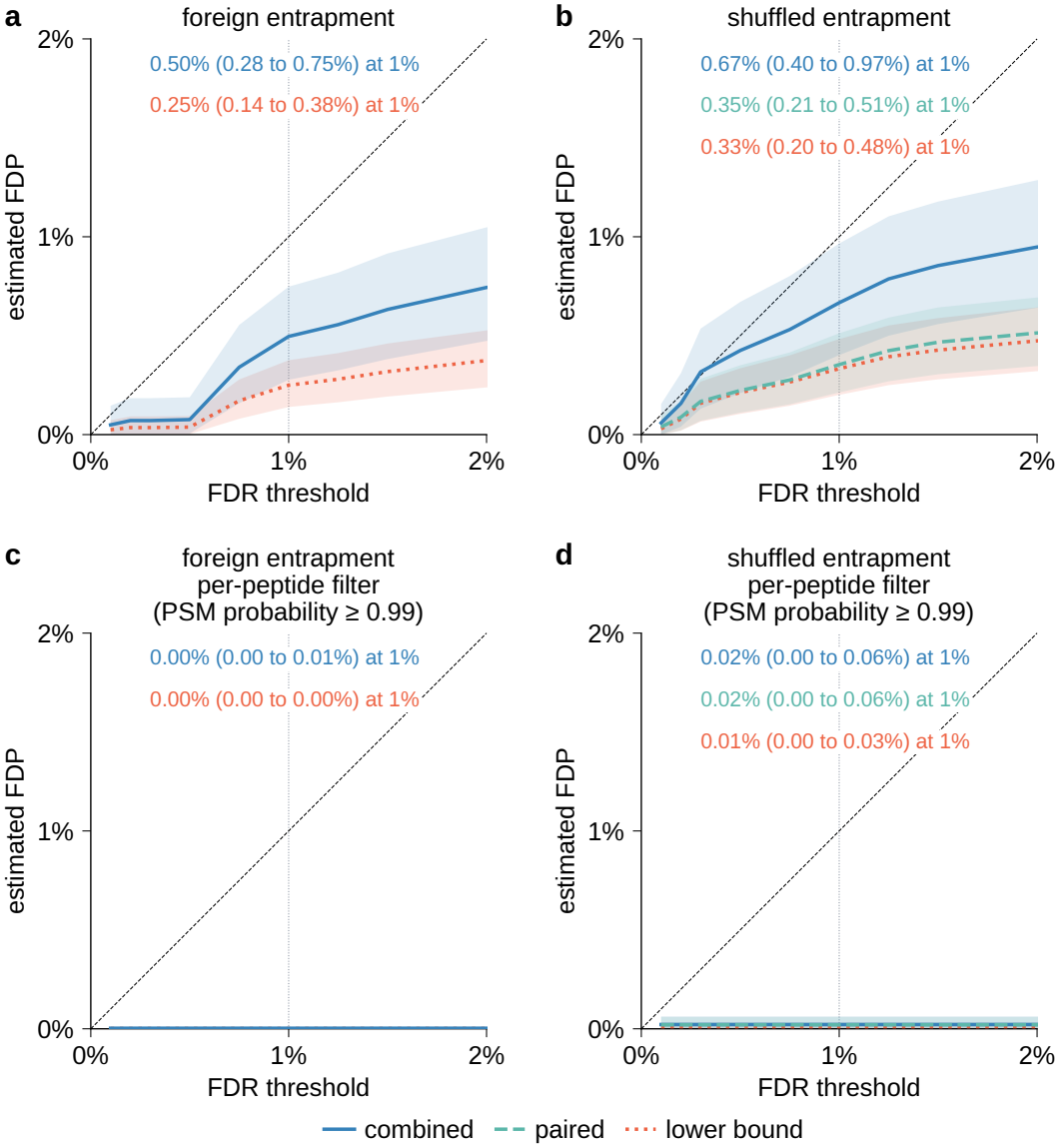
DDA entrapment estimates for the FragPipe workflow. **a**,**b**, Foreign and shuffled entrapment estimates from MSFragger, Percolator and Philosopher searches of each target species’ DDA run against its reference proteome, the appended candidates and the entrapment sequences of Fig. 3, averaged over the nine searches, with 95% within-search bootstrap intervals of the mean as shaded bands and, at 1%, in parentheses. The *x* axis is the Philosopher PSM, ion and peptide FDR level. Combined, paired and lower-bound estimates follow Wen et al. [S23] for distinct peptides in the union of additional and entrapment sets, with lengths of 9–30 residues and reference-shared assignments excluded. Paired estimates use the shuffled candidate–control pairs (**b**,**d**). **c**,**d**, The same evaluation retaining only peptides with an accepted PSM of probability ≥ 0.99. Retention of additional identifications is 97%, pooled across both constructions. Dashed diagonals indicate equality with the nominal threshold.

#### S3.1 Entrapment in application searches

The nine-species estimates cover those searches alone, so each application search included one shuffled control per appended sequence (Methods). Plasma and MPNST searches also paired each reference peptide that explained accepted predictions with a shuffled control in the same modified forms. After the per-detection filters, no control of an appended candidate was accepted in the plasma, stool or MPNST searches, and the combined FDP estimate for appended candidates was 0% in each (Supplementary Tables S11 and S12; Supplementary Data 1). In plasma, the pooled DIA search identified 8,307 distinct target peptides after I/L normalization among 15,078 eligible target–control pairs of appended candidates of length 9–30. FDP was estimated separately for the reference peptides that AlphaNovo added to the library. In plasma, the search identified 2,209 of them in at least one added form from 2,915 eligible pairs and no control, so the combined and paired estimates were 0%. The MPNST search at PEP ≤ 0.01 accepted 5,552 added reference peptides and 2 controls from 7,149 pairs, giving 0.07% (0.21% without the filter; Supplementary Table S11).

#### S3.2 MPNST DIA search settings

MPNST libraries retained 8–14 residues and charges 1–3; DIA-NN searched charges 1–4 with non-specific cleavage and cysteinylation at 119.004099 Da. The 23 runs used precursor/fragment accuracies of 20/7 ppm, scan window radius six, FASTA reannotation, two passes for library generation, match-between-runs and nominal report q value 0.01. Reference library peptides required a predicted HLA binding probability ≥0.9. This requirement applied neither to appended candidates nor to the reference peptides added because they explained predictions (see the ‘Reference screening’ section of the Methods).

**Supplementary Table S11.**
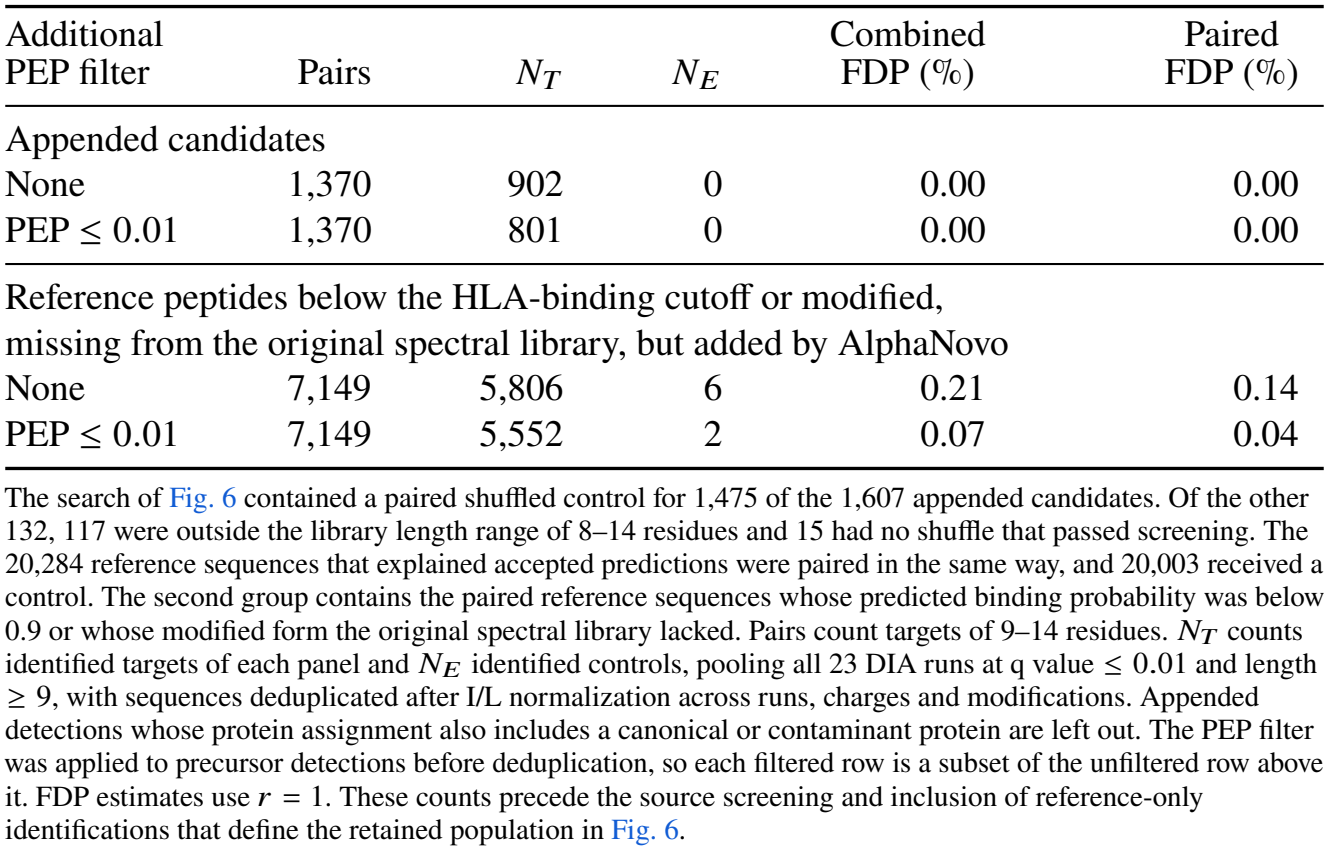
Shuffled entrapment in the MPNST DIA search.

| Additional PEP filter | Pairs | *N<sub>T</sub>* | *N<sub>E</sub>* | Combined FDP (%) | Paired FDP (%) |
|---|---|---|---|---|---|
| Appended candidates |  |  |  |  |  |
| None | 1,370 | 902 | 0 | 0.00 | 0.00 |
| PEP ≤ 0.01 | 1,370 | 801 | 0 | 0.00 | 0.00 |
| Reference peptides below the HLA-binding cutoff or modified, missing from the original spectral library, but added by AlphaNovo |  |  |  |  |  |
| None | 7,149 | 5,806 | 6 | 0.21 | 0.14 |
| PEP ≤ 0.01 | 7,149 | 5,552 | 2 | 0.07 | 0.04 |

The search of Fig. 6 contained a paired shuffled control for 1,475 of the 1,607 appended candidates. Of the other 132, 117 were outside the library length range of 8–14 residues and 15 had no shuffle that passed screening. The 20,284 reference sequences that explained accepted predictions were paired in the same way, and 20,003 received a control. The second group contains the paired reference sequences whose predicted binding probability was below 0.9 or whose modified form the original spectral library lacked. Pairs count targets of 9–14 residues. *N<sub>T</sub>* counts identified targets of each panel and *N<sub>E</sub>* identified controls, pooling all 23 DIA runs at q value ≤ 0.01 and length ≥ 9, with sequences deduplicated after I/L normalization across runs, charges and modifications. Appended detections whose protein assignment also includes a canonical or contaminant protein are left out. The PEP filter was applied to precursor detections before deduplication, so each filtered row is a subset of the unfiltered row above it. FDP estimates use *r* = 1. These counts precede the source screening and inclusion of reference-only identifications that define the retained population in Fig. 6.

#### S3.3 Stool entrapment

**Supplementary Table S12.** Shuffled entrapment in the pooled stool DDA search.

| Filter | Candidates | Controls | Combined FDP (%) |
|---|---|---|---|
| Search thresholds only | 49,639 | 2 | 0.00806 |
| With Percolator probability ≥ 0.99 | 45,900 | 0 | 0 |

Counts are distinct intact I/L-equivalent sequences of 9–30 residues across the same 48 stool acquisitions, excluding reference-shared assignments. The library contained 56,813 candidate–control pairs after 92 unpairable parents were excluded. Partial fragment coverage was allowed. The candidate-plus-control denominators are 49,641 and 45,900, respectively. The probability filter retained 92.5% of candidates accepted at the search thresholds. These counts are restricted to intact candidates and differ from the unique-peptide yield population, which includes digestion products.

#### S3.4 MPNST spectral and quantitative evidence

We compared novel with reference identifications by fragment coverage, agreement with predicted retention times and fragment intensities, and replicate CVs. For each precursor, the observation with the lowest PEP supplied b/y coverage and correlations, and the median observed retention time across accepted runs was compared with uncalibrated predictions.

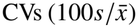 were calculated for each combination of modified sequence (with I/L equivalence), charge, cell line and treatment, requiring positive quantities in three injections and retaining the duplicate with the lowest PEP. Untreated ST88-14 was excluded from CV analysis because it had two injections. Mirror spectra used intensities integrated across chromatograms and mass errors weighted by intensity. Retention time and intensity agreement characterize accepted identifications and contribute to DIA-NN scoring. Residue-class fractions pool detections across peptides and conditions, and treatment fold changes divide treated by untreated fractions.

### S4 Plasma antibody peptides

#### Plasma and B-cell preparation

Whole blood was collected by venepuncture into 9-ml EDTA tubes, gently inverted 10 times immediately after collection and centrifuged at 3,000× *g* for 30 min. The upper two-thirds of the plasma layer was aspirated without disturbing the lowermost plasma or buffy coat to minimize platelet and cell carry-over, and stored at −80 °C.

CD19-positive B cells were positively selected using Dynabeads CD19 Pan B (Invitrogen, Thermo Fisher Scientific) according to the manufacturer’s instructions. Isolation buffer contained Ca/Mg-free PBS, 0.1% BSA and 2 mM EDTA, pH 7.4, and was kept on ice throughout. To remove soluble factors, 5 ml blood was diluted with two volumes of isolation buffer and centrifuged at 600 ×*g* for 10 min at 4 °C; the plasma fraction was discarded and cells were resuspended to 5 ml in isolation buffer. Beads were resuspended by vortexing for 30 s; 125 µl was washed twice with 1 ml isolation buffer using 1-min magnetic separations and resuspended in 125 µl isolation buffer. Washed beads were added to the prepared blood in a 15-ml tube and incubated with gentle tilting on a Thermomixer C for 20 min at 4 °C. Bead-bound cells were separated on a magnet for 2 min and the supernatant was discarded. Cells were washed three times, each by gentle pipetting in 1 ml isolation buffer followed by 2-min magnetic separation and removal of the supernatant.

#### RNA extraction and receptor repertoire sequencing

Cells were lysed directly while bead-bound in 350 µl Buffer RLT (Qiagen), without release from the beads. Beads were removed magnetically and the cleared lysate was transferred to a fresh tube. Total RNA was extracted using the RNeasy Mini Kit (Qiagen, 74104) according to the manufacturer’s instructions and eluted in 30–50 µl RNase-free water. RNA concentration was assessed by NanoDrop One spectrophotometry (Thermo Fisher Scientific) and RNA was stored at −80 °C.

B-cell and T-cell receptor libraries were prepared from 20 ng total RNA using the NEBNext Immune Sequencing Kit (Human) (New England Biolabs, E6320) according to the manufacturer’s instructions, with combined BCR/TCR enrichment (Option 3.1C), 16 cycles of PCR1 and 13 cycles of PCR2. Total RNA and final libraries were quantified using a Qubit Flex Fluorometer (Thermo Fisher Scientific, Q33327), and their quality was assessed using a 4200 TapeStation System (Agilent, G2991BA). All 18 libraries were sequenced together on a single lane of an AVITI system (Element Biosciences) with paired-end 300-nt reads, generating an average of 4 million read pairs per sample. Sequencing data were demultiplexed using bases2fastq v2.2.0 (Element Biosciences).

For each donor, pRESTO assembled all demultiplexed read pairs after reverse-complementing read 2, with a minimum overlap of 8 nt and a maximum assembly error rate of 0.30. We retained assembled reads with a read-level quality score of at least 20. IgBLAST used human V, D and J germline sequences from the archived IMGT/GENE-DB FASTA (file date 20 May 2026) and reported AIRR-format annotations with IMGT domain definitions.

#### Neat-plasma digestion

Plasma (1 µl) was mixed with 24 µl lysis buffer containing 100 mM Tris, pH 8.0, 40 mM chloroacetamide and 10 mM TCEP and heated at 95 °C for 10 min with agitation on a Thermomixer C. After cooling to room temperature, 10 µl digestion buffer containing 8 µl lysis buffer and 1 µl each of trypsin and Lys-C stocks (0.5 µg/µl) was added for digestion at 37 °C for 16 h. Peptides were acidified and 250 ng loaded on Evotip Pure C18 tips (Evosep) according to the manufacturer’s protocol for LC–MS analysis.

#### Paired plasma LC–MS acquisition

An Evosep Eno (EV1500; driver Evosep.EvosepEno 1.1.67.0) separated peptides on an Aurora Rapid XT C18 column (8 cm length, 150 µm inner diameter; IonOpticks) at 50 °C, using water and acetonitrile with 0.1% formic acid. Thermo Scientific SII for Xcalibur (System device Chromeleon version 7.3.1 Build 6556) controlled the LC, and the Orbitrap Astral used Instrument Control Software 2.0 SP1 (2.0-2.0.358.15-SP1-QF-866619; Tune data software version 2.0-2.0.358.15-SP1-QF-866619/2.0.690.17). DIA used the 100-samples-per-day method with preformed gradients (12.95 min total runtime) and narrow isolation windows [S24]; DDA used the 60-samples-per-day method (22.4 min). The Orbitrap Astral source used positive-ion mode, static spray voltage 1,900 V and 280 °C transfer-tube temperature, with FAIMS compensation voltage −40 V in standard-resolution mode and carrier gas flow 3.5 l/min. DIA MS1 scans were acquired in the Orbitrap analyser at resolution 120,000 FWHM, *m* /*z* 380–980, normalized AGC target 500%, 3 ms maximum injection time and RF lens 40%. DIA MS2 used 150 optimized 4-Th isolation windows over the same precursor range, HCD collision-energy setting 25%, normalized AGC target 500%, 7 ms maximum injection time and fragment range *m*/ *z* 150–2,000. MS1 and MS2 were recorded in profile and centroid modes, respectively, with expected chromatographic peak width 5 s and advanced peak determination enabled. DDA MS1 used the same resolution, AGC target and RF lens setting, *m*/ *z* 350–1,050 and 7 ms maximum injection time. Precursor selection used a 0.6-s cycle, peptide monoisotopic selection, charges 2–6 and intensity threshold 5 × 10^3^. Dynamic exclusion lasted 10 s after one occurrence within ±10 ppm, excluding isotopes. DDA MS2 spectra were acquired in the Astral analyser using 1.4-Th isolation, HCD normalized collision energy 30%, normalized AGC target 1,000%, 20 ms maximum injection time and fragment range *m*/*z* 100–2,000; expected peak width was 10 s.

#### S4.1 Plasma antibody repertoires

The plasma library was built from 180,098 accepted top predictions, which contained 25,040 distinct I/L-normalized sequences (Supplementary Table S3). After reference screening, 16,610 candidates remained. Library preparation excluded 43 outside the library length bounds, and every remaining candidate had a supported searchable form. Three further targets lacked an accepted paired shuffle, leaving 16,564 target–control pairs and 16,630 modified forms per side. The 8,624 reference sequences that explained accepted predictions were paired in the same pass. Of these, 6,788 received an accepted shuffle, giving 8,345 modified forms per side, and 1,834 of the 1,836 without one had seven or eight residues. A shuffle was rejected when it matched any returned prediction, including predictions below the score cutoff and their bags. Reference proteins were digested with trypsin allowing one missed cleavage. The search used two-pass library generation, match-between-runs and peptidoform scoring, and accepted non-decoy precursor detections at q value and PEP ≤0.01 and sequence length ≥9. Entrapment results of this search are in Supplementary Methods S3.1.

##### Plasma database searches using sequenced BCR repertoires

Sequencing each donor’s B-cell receptors is another way to give a search the antibody sequences that a reference proteome lacks. For comparison, we searched the same 18 plasma DIA runs against UniProt human UP000005640 and contaminants supplemented with productive annotated V(D)J sequences pooled from all 18 BCR repertoires. Literal sequence deduplication retained 6,835,778 BCR sequences, which were appended to 170,143 reference entries, giving 7,005,921 database entries in total. The repertoire sequences ended at FR4 and did not include variable-to-constant junctions. The database contained no AlphaNovo candidates.

BCR entries were digested as proteins with the tryptic library settings of Supplementary Methods S1.9 and leading methionine removal, using generic AlphaPeptDeep models. DIA-NN loaded 43,873,557 predicted precursors, 5.6 times the 7,838,880 for UniProt and contaminants alone. DIA-NN 2.3.2 used two passes with match-between-runs, peptidoform scoring, calibration for each run and no intensity normalization. No additional global or library q-value filters were applied.

The BCR-extended search identified fewer distinct peptides than the reference alone (2,956 versus 3,953; Supplementary Table S13). A larger search space can reduce statistical power at a fixed false discovery threshold [S14]. In pass one, both BCR searches accepted 8,509 distinct peptides under the same filters, 2,172 of which were absent from the empirical library for pass two. The final yields therefore describe this two-pass workflow, not an upper bound on what repertoire sequencing can recover.

**Supplementary Table S13.** Plasma peptide identifications by search database across 18 donors.

| Database searched | Distinct peptides | DIA observations |
|---|---|---|
| Reference alone | 3,953 | 67,880 |
| Reference + pooled donor B-cell receptor sequences | 2,956 | 41,434 |
| Reference + AlphaNovo peptide predictions | 14,411 | 138,407 |

All three searches used the same 18 DIA runs and relaxed protein inference. The reference was human UniProt plus contaminants. Distinct peptides count each literal unmodified sequence once across runs, including reference peptides and excluding shuffled controls. DIA observations retain repeated run and precursor measurements. Acceptance required non-decoy assignments, q value and PEP ≤ 0.01 and peptide length ≥ 9. Repeating the BCR-extended search with protein inference disabled yielded 4,264 distinct peptides and 41,149 DIA observations.

##### Fragment ion ladders in plasma DDA spectra

A spectrum with a run of fragment peaks spaced by amino-acid residue masses probably comes from a peptide, whether or not a search identifies it. We used such ladders to count the peptide-like spectra that a database search leaves unidentified. For this DDA comparison, we reused the reference and expanded searches of the spectrum reassignment comparison (Supplementary Table S4), whose expanded database included AlphaNovo candidates selected at 5% predicted error from the same 18 acquisitions. Of the 484,256 spectra with at least seven linked peaks, 86.23% lacked an accepted peptide–spectrum match in the reference search and 74.78% in the AlphaNovo-extended search (Supplementary Table S14). Shorter ladders also occurred more often with shifted control masses.

**Supplementary Table S14.** Plasma DDA spectra without an accepted peptide–spectrum match by minimum fragment ion ladder length.

|  |  | Unidentified spectra, *n* (% of ladder spectra) |  |  |
| Minimum peaks | Ladder spectra | Reference | Reference + AlphaNovo | Shifted control, *n* (% of all spectra) |
|---|---|---|---|---|
| 5 | 739,263 | 663,330 (89.73%) | 598,513 (80.96%) | 412,979 (47.49%) |
| 6 | 620,007 | 547,460 (88.30%) | 485,757 (78.35%) | 170,841 (19.65%) |
| 7 | 484,256 | 417,577 (86.23%) | 362,103 (74.78%) | 50,064 (5.76%) |

Counts pool 869,620 MS2 spectra from 18 neat-plasma DDA acquisitions. A ladder of seven peaks contains six consecutive mass differences matching amino-acid residue masses. For each threshold, both FragPipe searches used the same ladder spectra. We counted each acquisition and scan number once per search among target PSMs accepted at Philosopher 1% PSM, ion and peptide FDR and Percolator probability ≥ 0.99. The reference database comprised human UniProt and contaminants. The control applies the same ladder-length threshold to 19 shifted masses across all 869,620 spectra.

#### S4.2 Plasma peptide attribution and framework support

##### Plasma repertoire attribution and spectral evidence

Each peptide was assigned to the first category that explained it, in this order: accepted reference entries, reference compatibility, recorded variants and isoforms of reference proteins, direct BCR matches, NCBI human proteins, partial NCBI/UniRef90 alignments, putative immunoglobulin framework matches or unassigned peptides. Direct matching used productive IGH/IGK/IGL full read translations and aligned V regions from all donors, excluding gaps/stops. ANARCII provided IMGT boundaries [S25]. Peptides without a direct match were tested for partial matches to the framework regions, which are conserved between antibodies and flank the variable CDRs. Putative IG support required at least five resolved framework residues from the same original prediction, excluding bag contents and residues beyond the peptide span supported by the prediction. Bridges across a CDR required at least two supported residues on each side, with both flanks observed together in one repertoire record or numbered NCBI IG domain; single-flank extensions required all five residues on that flank. Compatible mass substitutions preserved the original support for resolved residues; bag contents remained unresolved. Before framework inference, complete original predictions in predicted residue order were searched against NCBI and UniRef90 by MMseqs2 [S26, S27]. Ungapped alignments required at least 95% I/L-equivalent identity and 90% query coverage, without an additional E-value acceptance cutoff. Bags remained symbolic for direct matching and framework inference. Every peptide was compared with every repertoire regardless of attribution.

Peptides in no canonical Swiss-Prot or contaminant entry of the searched FASTA were assigned to variants and isoforms when a reference protein still explained them. Variants had exactly one placement in the canonical entries with one substituted residue that UniProt lists with a dbSNP identifier as likely benign or benign (humsavar, release 2026_04) [S28], isoforms lay in isoform entries assigned by the search, and a peptide that the search assigned to the reference counted only if predictions had added it to the spectral library. The category held 53 variant and 10 isoform peptides outside immunoglobulin, T-cell receptor and HLA genes, all predicted by AlphaNovo. The search had assigned 17 of them to the reference, and the other 46 were variant peptides attributed only to AlphaNovo.

A plasma peptide is private if detected in one donor; repertoire exclusivity requires absence of compatible matches in the other 17 repertoires.

PEP histograms retained every accepted run/precursor observation and used 40 shared equal-width bins from 0 to 0.01. Counts were normalized to percentages within each category: 98,592 reference/shared, 26,499 Donor BCR sequencing and 8,994 putative IG observations. SSQSIFYTSNNK had the median PEP of Donor BCR sequencing observations (0.005330). Its mirror spectrum used the precursor isolation scan nearest the DIA apex, positive 1+/2+ b/y ions within 5 ppm and Pearson correlation with library intensities. Chromatograms used 30 ppm and the reported peak interval.

Attribution pooled the 14,411 distinct unmodified plasma peptide sequences across donors. The reference-compatibility step added no assignments beyond the reference/shared search hits. Direct BCR attribution denotes a compatible match to at least one of the 18 repertoires, after reference evidence had been considered. Matching every peptide independently of source attribution yielded 5,982 peptides with repertoire support and 73,648 distinct peptide–repertoire donor pairs. These pooled repertoire matches differ from own-repertoire matches, which additionally require detection in that donor’s plasma. Supplementary Data 1 contains peptide source assignments, variant and isoform peptides with their recorded substitutions, framework sequences and peptide–framework associations, and per-donor plasma detection and repertoire support.

Of the 323 peptides assigned by alignment in Fig. 4b, 161 matched human immunoglobulin sequences in NCBI and 143 matched other human NCBI sequences, including fibrinogen and serum albumin. For 271 of these 304 peptides, the longest NCBI alignment covered all but one terminal residue. The remaining 19 peptides matched only UniRef90 entries, including Ig-like proteins, globins and bacterial proteases. These short matches leave the species of origin unresolved.

**Fig. S16.**
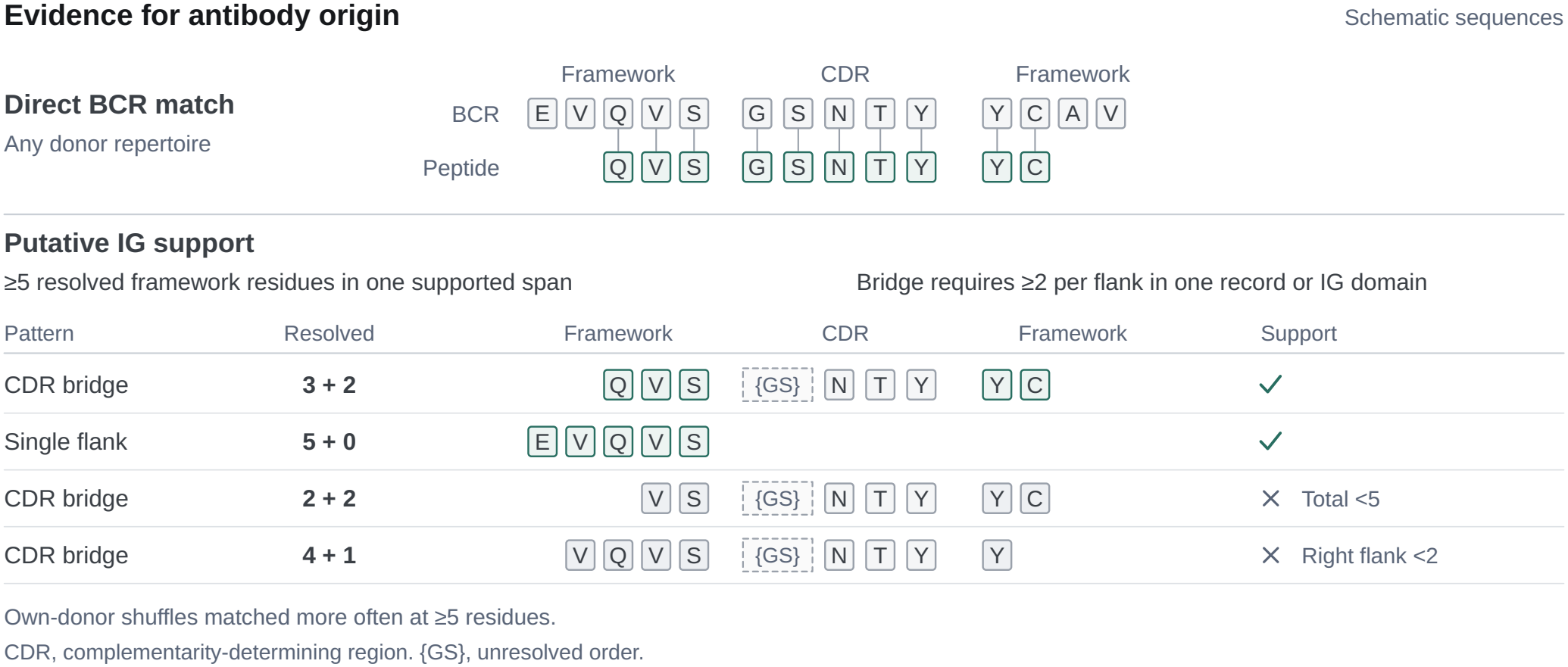
Repertoire matching and framework support for plasma immunoglobulin peptides. Sequences and region boundaries are schematic. Direct B-cell receptor (BCR) matching compared peptides with translations of productive heavy (IGH) and κ (IGK) and λ (IGL) light-chain full reads and aligned V regions from each donor, using the compatibility rules. Putative immunoglobulin (IG) support required at least five resolved framework residues within the supported span of one prediction. A bridge across a complementarity-determining region (CDR) required at least two supported residues on each flank from the same repertoire record or immunoglobulin domain. For a single-flank match, all five residues had to come from that flank. The dashed box around {GS} marks a residue bag with known composition and unresolved order.

**Fig. S17.**
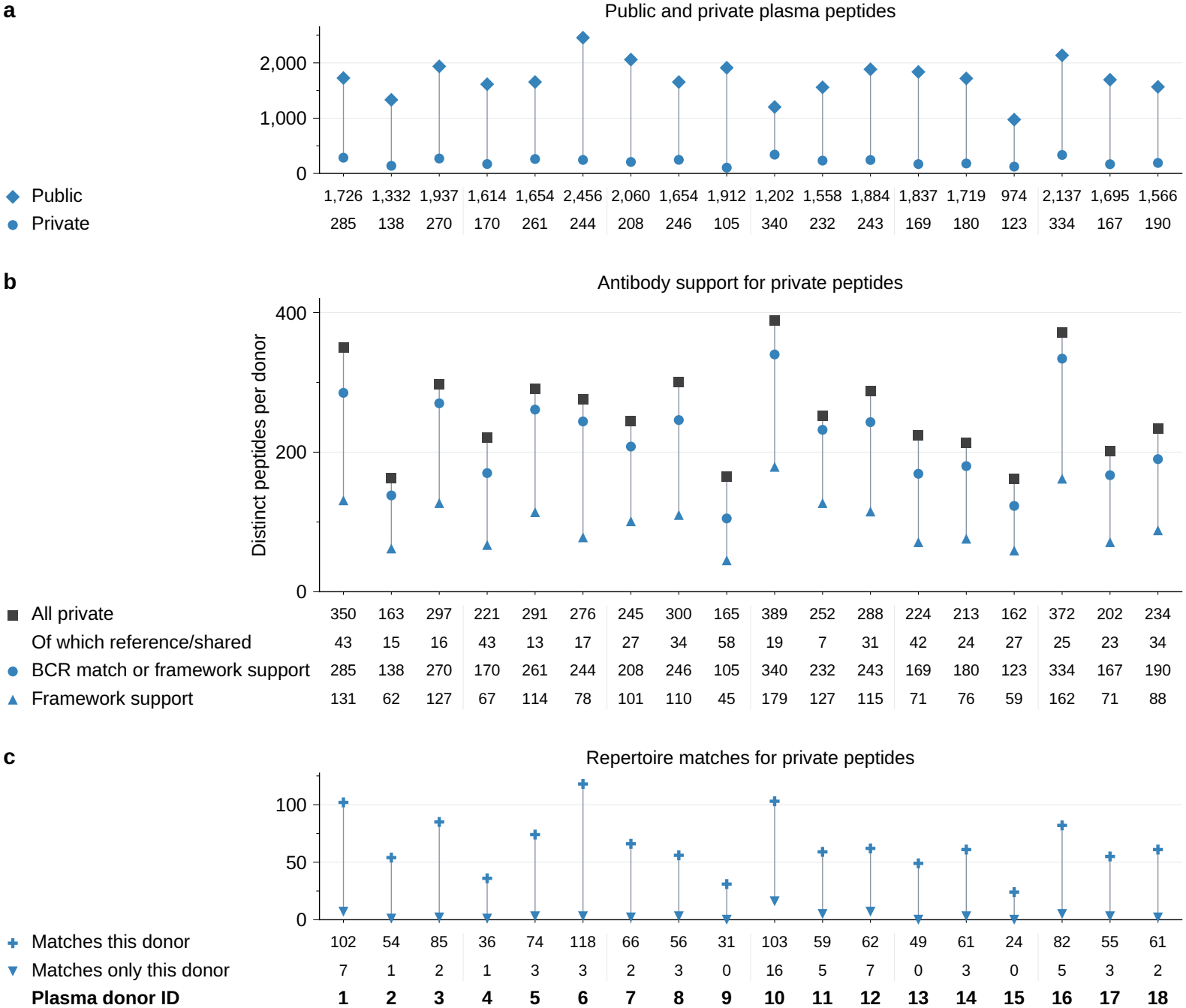
Public and private plasma peptides and their antibody support. Each vertical line connects peptide counts for a single plasma donor. The 18 donors appear in the same order across panels. Symbol shapes match the plotted rows of exact counts below each plot; the unplotted row (‘Of which reference/shared’) in **b** gives the reference/shared subset of all private peptides. Blue marks groups assigned exclusively to AlphaNovo entries. The grey total in **b** also includes reference/shared peptides. Public peptides were detected in at least two donors’ plasma and private peptides in one. **a**, Public and private peptides assigned exclusively to AlphaNovo entries and supported by a direct repertoire match or a framework-based putative immunoglobulin assignment. **b**, Among peptides detected in only one donor’s plasma and assigned exclusively to AlphaNovo entries, we counted those that directly matched a B-cell receptor (BCR) sequence from any of the 18 donors or were classified as putative immunoglobulin peptides from framework matches. The panel also shows all private peptides and the private peptides classified by framework matches. **c**, For supported private peptides, each line connects the count matching that donor’s BCR repertoire to the subset matching only that repertoire among the 18 donors. Each panel uses its own count scale. Acceptance and matching follow Fig. 4.

The 2,435 putative IG peptides were compatible with 17,468 framework sequence records through 31,150 distinct peptide–framework associations. A framework record is defined by its BCR or NCBI source, chain, framework region and literal framework sequence. The 10 records with the most distinct peptide matches are shown in Supplementary Table S15. Of the putative IG peptides, 2,398 matched more than one framework record; each peptide matched between 1 and 36 records.

##### Chance of a framework match after shuffling peptide sequences

To estimate how often a peptide could match an antibody framework by chance, we compared observed peptides with shuffled versions of the same sequences. For each of the 2,460 peptides still unassigned after alignment, we searched the sequenced B-cell receptor repertoire of each donor in whose plasma the peptide was detected, together with the NCBI human immunoglobulin frameworks shared by all donors, yielding 8,709 peptide–donor pairs. The number of distinct framework sequences searched ranged from 133,995 in donor 8 to 465,114 in donor 2, and the shared NCBI library held 124,027 (Supplementary Table S16). We repeated the search 200 times, shuffling the order of residues in the query peptides while keeping the donor and NCBI frameworks fixed. Each shuffle preserved peptide length and composition, the positions of unresolved segments and the original prediction’s constraints on which residues could support a match. We retained shuffles that reproduced the original sequence and counted chance matches under the same rules as observed matches.

At each minimum number of supported framework residues, we counted each peptide–donor pair once if it had a qualifying match. We counted a match spanning a complementarity-determining region (CDR) as a bridge if at least two resolved framework residues matched on each side. A pair counted as a single-flank match if one side met the threshold and no bridge qualified. For each threshold, we divided the number of matching pairs by 8,709 and averaged this percentage across the 200 shuffles to estimate the chance-hit rate. At the five-residue threshold, 79.5% of observed pairs matched, compared with 91.8% after shuffling. Shuffled sequences also matched more often at six residues, but at seven or more residues the observed rate was 18.1% and the shuffled rate was 9.24%. At nine or more residues, 7.70% of observed pairs matched, compared with 0.137% after shuffling (0.0955% CDR bridges and 0.0419% single-flank matches). These rates describe chance matches in the plasma donor’s own repertoire and the shared NCBI frameworks. Estimating the false discovery rate for assignment against the pooled repertoires of all 18 donors would require separate calibration.

**Supplementary Table S15.** Framework sequences with the most putative IG peptide matches.

| Source | Chain | Region | Framework sequence | Distinct peptides |
|---|---|---|---|---|
| BCR | IGH | FR3 | SDSGKFQGRIDIGRDTFATTAYMELSRLRFDDTAEYYF | 80 |
| BCR | IGL | FR4 | CATGTKVTVL | 74 |
| NCBI | IGL | FR1 | QSVLTQPPSVSGAPGQRVIISCIGG | 68 |
| NCBI | IGL | FR2 | VKWYQQLLPGTAPRLLIY | 68 |
| BCR | IGH | FR3 | DYAAPVKGRFTISRDDSKNTLYLQMNSLKTEDTAVYYC | 58 |
| NCBI | IGH | FR3 | DYAAPVKGRFTISRDDSKNTLYLQMNSLKTEDTAVYYC | 56 |
| BCR | IGK | FR4 | VGHGAKV | 49 |
| BCR | IGK | FR3 | SRATGIPDRYSASASGAALTLMIRTREPQDAAVASG | 46 |
| BCR | IGK | FR4 | SVQGRRLEIK | 45 |
| BCR | IGL | FR2 | VKWYQQLPGTAPKLLIY | 42 |

Each peptide is counted once per record; counts overlap across rows. The sequences provide framework context; support is counted from matched residues next to the CDR under the total and per-side requirements in Supplementary Methods S4.2.

**Fig. S18.**
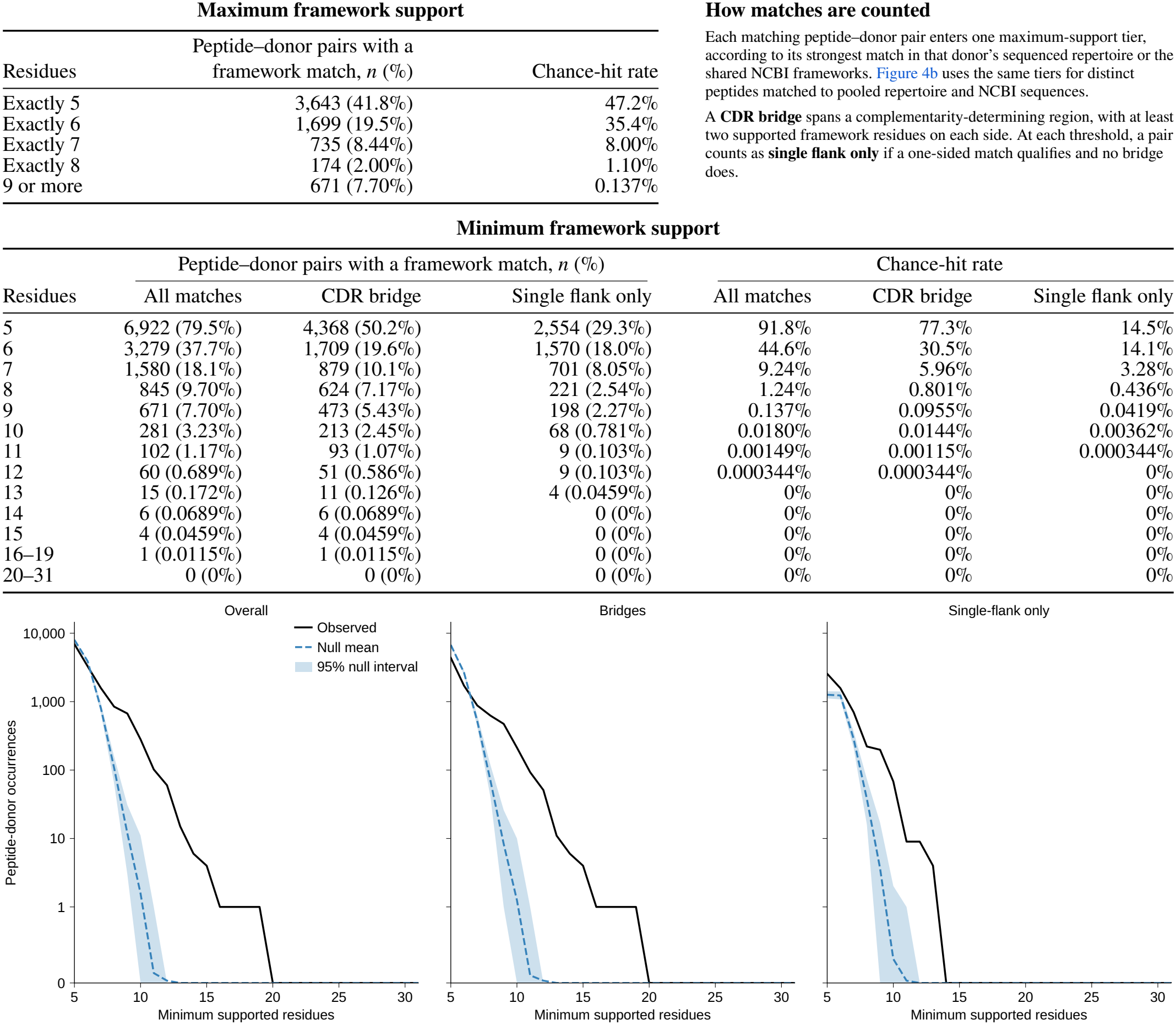
Antibody framework matches before and after shuffling plasma peptide sequences. Percentages use all 8,709 peptide–donor pairs (2,460 peptides in 18 donors). The chance-hit rate is the mean percentage of pairs that matched across 200 shuffles of the peptide sequences. At each minimum threshold, CDR bridges and single-flank-only matches sum to all matches before rounding. Across all 200 shuffles, six bridges in two shuffles reached 12 supported residues and no matches reached 13. The curves show observed counts (black), mean shuffled counts (dashed blue) and the central 95% of shuffled counts (light-blue shading; ‘95% null interval’) at each threshold. The count axis is logarithmic above one and linear below one. Supplementary Data 1 gives the counts, rates and shuffle intervals at every threshold.

**Supplementary Table S16.** Antibody framework sequences searched in each donor’s B-cell repertoire and in NCBI.

|  | Distinct framework sequences |  |  |  |  |  |
| Plasma donor | FR1 | FR2 | FR3 | FR4 | All regions | Distinct flank pairs |
|---|---|---|---|---|---|---|
| 1 | 137,500 | 53,618 | 162,151 | 6,800 | 360,053 | 655,208 |
| 2 | 188,533 | 66,570 | 201,160 | 8,861 | 465,114 | 855,504 |
| 3 | 160,800 | 59,240 | 173,273 | 7,753 | 401,056 | 735,590 |
| 4 | 57,259 | 18,631 | 59,268 | 3,373 | 138,527 | 249,825 |
| 5 | 82,178 | 27,263 | 90,146 | 4,732 | 204,313 | 363,996 |
| 6 | 154,203 | 51,325 | 183,818 | 7,848 | 397,184 | 755,735 |
| 7 | 74,941 | 30,745 | 95,432 | 4,342 | 205,453 | 370,582 |
| 8 | 44,673 | 21,678 | 64,756 | 2,890 | 133,995 | 234,085 |
| 9 | 78,346 | 33,978 | 111,401 | 4,909 | 228,626 | 436,520 |
| 10 | 87,086 | 39,163 | 108,966 | 5,016 | 240,226 | 425,268 |
| 11 | 118,729 | 53,708 | 185,669 | 6,914 | 365,013 | 689,977 |
| 12 | 82,173 | 34,095 | 112,589 | 5,121 | 233,972 | 427,811 |
| 13 | 86,464 | 30,929 | 92,127 | 4,262 | 213,778 | 374,510 |
| 14 | 130,247 | 44,679 | 127,985 | 5,558 | 308,461 | 561,281 |
| 15 | 84,222 | 29,037 | 78,481 | 4,368 | 196,101 | 342,726 |
| 16 | 75,812 | 21,826 | 62,352 | 3,673 | 163,659 | 276,018 |
| 17 | 115,440 | 37,422 | 104,578 | 5,389 | 262,823 | 455,785 |
| 18 | 82,753 | 28,717 | 79,233 | 4,646 | 195,345 | 341,675 |
| NCBI | 29,660 | 22,427 | 66,823 | 5,125 | 124,027 | 220,760 |

FR1–FR4 count distinct amino acid sequences at each framework position, pooling heavy, kappa and lambda chains within each donor. Matching treats isoleucine and leucine as equivalent. Repeated reads and appearances on either side of a complementarity-determining region (CDR) count once within each donor and region. The all-regions column counts a sequence once even if it occurs at several framework positions. Flank pairs count distinct ordered left and right sequences bordering the same CDR. Shared sequences and pairs count in each donor whose repertoire contains them. The NCBI row counts the human immunoglobulin frameworks searched together with every donor’s repertoire. These are the sequences available before peptide matching in Supplementary Fig. S18. Supplementary Data 1 contains the donor counts.

### S5 Gut metaproteomics

#### Metaproteome acquisition identity

The 48 analysed runs are the healthy stool cohort of 58 acquisitions without its 10 spatial acquisitions, matched by run identifier. The 11 longitudinal runs used a second Q Exactive HF-X instrument with the same LC program and MS acquisition settings as the other 37 runs. The technical and preparation series used material from the longitudinal donor, who was also one of the 10 individuals.

#### Metaproteome sample preparation

Stool aliquots (50 mg) were processed without prior pelleting in 200 µl PreOmics LYSE buffer for lysis, reduction and alkylation. Each of two thermal cycles consisted of 10 min at 100 °C followed by 20 min at −80 °C. Bioruptor sonication used 10 cycles of 30 s on and 30 s off. Samples were treated with benzonase and cellulase, then digested overnight with trypsin and Lys-C, each at an enzyme-to-protein ratio of 1:20. NanoDrop absorbance at 280 nm, using the corresponding buffer as a blank, was used to monitor the preparation.

After digestion, samples were centrifuged at 1,000 ×*g* for 10 min. A 200-µl aliquot of the supernatant was transferred to a fresh tube and acidified with 5 µl trifluoroacetic acid (TFA). The acidified fraction was transferred to a fresh tube and mixed with 800 µl of 5% TFA in 2-propanol.

Approximately 100 µl was loaded onto a two-plug styrenedivinylbenzene reversed-phase sulfonate (SDB-RPS) StageTip and centrifuged at 1,200 × *g* for 5 min. StageTips were washed twice with 100 µl of 5% TFA in 2-propanol and once with 100 µl of 0.2% TFA in water. Peptides were eluted with 70 µl of 80% acetonitrile, 19% water and 1% ammonium hydroxide, concentrated by vacuum centrifugation and resuspended in 2% acetonitrile and 0.1% TFA.

#### Metaproteome LC–MS acquisition

The in-house-packed analytical column (40 cm long, 75 µm inner diameter, ReproSil-Pur C18-AQ, 1.9 µm, Dr. Maisch) was maintained at 60 °C [S29]. Both LC buffers contained 0.1% formic acid and 5% DMSO, and buffer B additionally contained 80% acetonitrile. At 350 nl/min, buffer B was set to 2% at the start, 12% at 70 min, 30% at 140 min and 98% at 145 min, with a hold at 98% until 150 min. The programmed injection volume was 2 µl. The analytical column was equilibrated with 6 µl of buffer A at a pressure setting of 980 bar.

Eluting peptides were analysed by positive-mode nanospray on Q Exactive HF-X mass spectrometers (Thermo Fisher Scientific) using top-15 DDA. Survey scans covered *m*/ *z* 300–1,650, and selected precursors were isolated with a 1.4 Th window and fragmented by HCD at a normalized collision energy of 27%. The HF-X instruments reported software version 2.9-290033/2.9.0.2923 and used a spray voltage of 2.4 kV, a capillary temperature of 250 °C and an S-lens RF level of 40. MS1 and MS/MS resolving powers were 60,000 and 15,000, respectively, with AGC targets of 3 × 10^6^ and 5 × 10^4^ and a maximum injection time of 25 ms for both. Up to 15 precursors with charges 2–5 were selected per cycle, with isotope exclusion and a dynamic exclusion duration of 30 s.

#### Metaproteome folds and searches

The searched reference comprised 13,811,247 UHGP-90 v2.0.2 entries, 147,503 human UniProt entries and 116 cRAP entries. For each acquisition, the top prediction of each spectrum was accepted at 5% predicted error (see the ‘Confidence head’ section of the Methods; head-probability cutoffs 0.701–0.773, median 0.748). The 12 repeat injections formed three held-out groups, A (1/4/7/10), B (2/5/8/11) and C (3/6/9/12), and the other eight injections of each group supplied its candidates, selected and screened as described in the ‘Metaproteome search and yield comparison’ section of the Methods (Supplementary Table S18). Eleven searches were rescored independently: the pooled 48 runs with and without the extension, and each held-out group with the reference alone, with the extension from its eight discovery injections and with the extension from all 12. Cutoffs were set per acquisition, so the held-out injections did not influence the discovery extension. Of the 35,935 candidates summed over the three discovery extensions, accepted held-out PSMs recovered 27,944 at full length (77.8%; Supplementary Fig. S20a). Within each fold, a discovery candidate counted as recovered when an accepted PSM from the held-out injections matched its full-length sequence after I/L normalization or with one isobaric substitution, so candidates searched only as digestion products were not recovered (Supplementary Fig. S20a).

Decoys reversed reference proteins whole and appended entries except for their C-terminal residue; decoys identical to an appended target were dropped. The reference targets and decoys were identical across matched conditions, and candidate decoys were fixed before evaluation.

Reference proteins and appended AlphaNovo entries used trypsin/P, two enzymatic termini and one missed cleavage. MSFragger 4.1 therefore searched an appended entry with more than one internal Lys or Arg site only as its digestion products. Appended sequences were restricted to the 20 standard amino acids; reference sequences retained searchable selenocysteine and pyrrolysine residues. Both sources retained lengths of 7–30 residues and a bare residue mass in (500, 5,000] Da, applied once before water and fixed or variable modifications. Removal of initiator methionine and protein N-terminal acetylation were disabled for both sources.

Searches used precursor and fragment tolerances of 20 ppm, isotope errors 0–3, b/y ions with charge ≤2 and charge guessing from 1 to 4, retaining known positive precursor charges. Cysteine carbamidomethylation (+57.02146 Da) was fixed, and methionine oxidation (+15.9949 Da) was variable, with at most one variable modification and 5,000 combinations per peptide. Mass calibration was disabled.

MSBooster supplied features based on predicted spectra and retention times from DIA-NN models for each complete batch of 48 or 4 runs. Percolator fitted each acquisition separately, and Philosopher applied global 1% PSM, peptide and ion filters over the shared batch without protein FDR filtering.

**Supplementary Table S17.** Eligibility before stool reference screening, counted from the saved prediction inputs.

|  | Pooled 48 acquisitions |  | All 12 reinjections |  |
| Stage | Prediction records | Sequences | Prediction records | Sequences |
|---|---|---|---|---|
| Saved predictions | 9,147,406 | — | 2,280,564 | — |
| Accepted at 5% predicted error | 3,996,437 | 471,980 | 934,537 | 110,161 |
| Valid original sequence | 3,996,437 | 471,980 | 934,537 | 110,161 |
| Required fields present | 3,996,433 | 471,977 | 934,537 | 110,161 |
| Length ≥ 9 | 3,152,577 | 353,761 | 742,946 | 80,495 |
| At least nine resolved positions | 2,507,297 | 295,959 | 582,751 | 67,006 |

Sequence counts use distinct original unmodified predictions after I/L normalization; an original sequence survives a stage if at least one of its saved observations survives. Eligibility stages are sequential; reference screening occurs afterwards. The score stage keeps the top predictions accepted at their acquisition’s 5% predicted-error cutoff.

**Supplementary Table S18.**
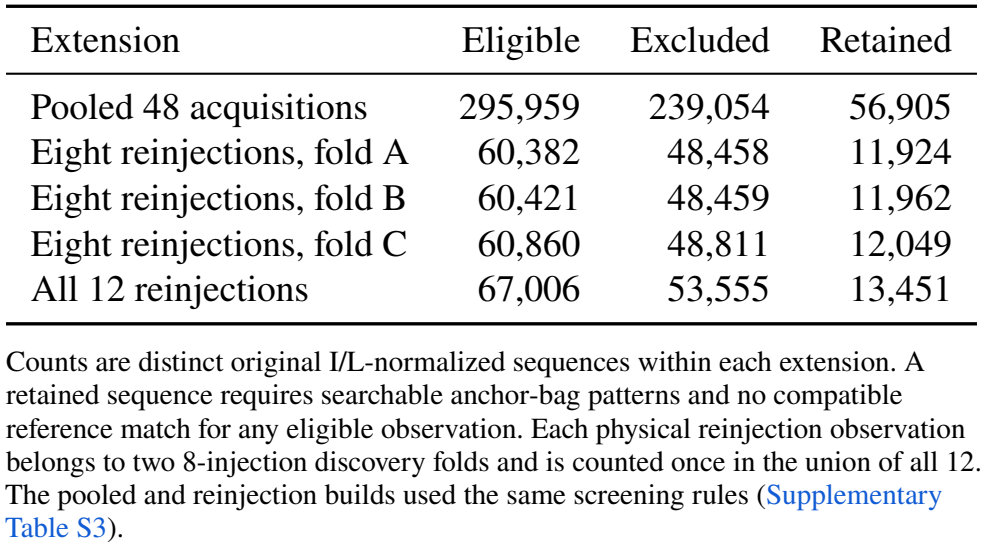
Retention of original sequences in the stool database extensions.

#### Stool counting rules

In every search, only target PSMs with Percolator probability ≥0.99 were counted, and a peptide-report row counted only if the same search had such a PSM for it. In the reinjection searches, an accepted PSM also needed its peptide sequence in the accepted peptide report and its peptide sequence, modified sequence and charge in one entry of the accepted ion report; I/L normalization followed this intersection. A PSM or peptide-report row was credited to AlphaNovo only when every target protein among its primary and mapped accessions was an appended entry, and otherwise to the reference.

Sequences related by isobaric substitutions were counted as separate unique peptides. Because each search was rescored separately, the two sets of yield peptides need not be nested. For reference reproducibility in each fold, accepted PSMs from the pooled reference-only search were split by injection into the four held-out and eight discovery runs, and distinct I/L-normalized peptides present in both sets were divided by those present in the four held-out runs.

Pooled PSM attribution used the same crediting rule. Within each pooled search, attribution of a unique peptide combined the credited sources of its rows in that search’s independently accepted peptide report. Pooled PSMs were counted without additionally requiring membership in the peptide or ion reports. The taxonomy population comprised distinct peptide sequences derived from accepted PSMs across charges, modifications and repeat observations. A sequence was assigned to appended entries when any run had a PSM credited to that source, including sequences also assigned to reference entries.

**Supplementary Table S19.** Distinct accepted stool populations used for yield and attribution.

| Population | Reference only | Expanded |
|---|---|---|
| PSM-derived sequences | 149,326 | 200,638 |
| Independent peptide-report sequences | 149,326 | 200,638 |
| PSM sequences, appended support | — | 47,160 |
| Peptide sequences, appended support | — | 47,160 |

Sequence counts are distinct unmodified sequences after I/L normalization. Acceptance and crediting follow Supplementary Methods S5. Taxonomic attribution uses sequences derived from PSMs; the pooled comparison of unique peptides uses independently accepted peptide reports. Appended support requires at least one accepted row credited to AlphaNovo. None of these sequences was also credited to the reference.

#### S5.1 Sequence resolution and reference support

Among the 47,160 distinct stool peptides credited to AlphaNovo in the yield analysis, 26,528 (56.3%) had at least one accepted spectrum with complete fragment coverage, and 20,632 had only partially resolved accepted spectra. We did not combine residue-order information across spectra. Reference comparisons and the exact UHGP-100 scan found compatible sequences for 31,798 peptides (67.4%); 14,968 had no match after completed comparisons and 394 had no known match with incomplete comparisons. These three groups partition the 47,160 peptides. Among the 14,968 without a match after completed comparisons, 7,869 had at least one fully resolved spectrum and 7,099 had only partially resolved spectra. The reference-support count includes compatible matches to the searched references as well as broader references.

#### S5.2 Catalogue omissions and taxonomic attribution

UHGP-90 keeps one representative for each cluster of similar proteins, so a peptide from another member of the cluster can be absent from the searched catalogue. We tested this on the peptides derived from pooled PSMs and credited to appended entries. Exact matching after I/L normalization retained every peptide occurrence in UHGP-100 and all searched references, including human proteins and contaminants. Eligible peptides required exact UHGP-100 support and exact absence from that full reference. Membership tables for the relevant UHGP release linked each protein containing the peptide to its UHGP-90 representative. Indirect links through another member were retained; omission at the peptide-containing locus required a direct link.

Linked proteins were aligned globally with Biopython 1.86 after I/L normalization, using match/mismatch scores of 2/ −1 and gap opening/extension scores of −10/ −0.5. Interpretable alignments required a unique optimum, at least 80% identity among paired residues and paired coverage of at least 80% of the shorter protein. Local differences required five immediate exact flanking residues on both sides, or on the opposite side of a representative terminal gap. Loci without these exact flanks, unfinished or ambiguous alignments, unresolved links and loci with residues outside the 20 standard amino acids in the peptide or its immediate flanks remained unresolved and were retained in the denominator.

##### Metaproteome taxonomy and food catalogue

A peptide can occur in proteins of many organisms, so each peptide received the lowest common ancestor in the NCBI taxonomy of all UniRef100 proteins that it matched (220,919,788 records), after resolving merged taxon identifiers. Matching against UniRef100, UHGP-90, human and cRAP allowed I/L equivalence, one unmodified substitution of equivalent mass, forms arising from carbamidomethylation and each observation’s original anchor bags. The matching modes ran independently for each observation, without precursor constraints, mass limits for digestion products or a cap on protein hits, and their hits were combined per I/L-normalized peptide. A peptide with an unsearchable query or with deleted, unknown or unresolvable taxon identifiers counted as incomplete, even when another mode supplied a hit. Source groups comprised human, plants, fungi, bacteria/archaea, viruses, other eukaryotes and broader shared ancestry. Taxon counts used distinct NCBI taxonomic identifiers, with appended assignment precedence for phylum and species contributions. Of the 200,638 distinct PSM-derived sequences, 158,811 had completed comparisons with valid taxonomic hits (the taxonomic denominator), 36,651 completed comparisons without hits, 4,338 incomplete searches with known hits, 780 incomplete searches without known hits and 58 incomplete taxonomy. Assignment outside the searched catalogue required UniRef100 support, complete observation coverage and completed comparisons without a compatible UHGP-90, human or cRAP hit under all mapping modes.

Food species were matched by exact species taxid or scientific name, without genus expansion or fuzzy names, and the plant and animal groups excluded fungi and microbial fermentation sources. Fig. 5f shows the 12 species with the most appended peptides among the 16 curated species, eight per group, on one linear count scale. The taxonomic hierarchy of the 112,966 peptides assigned at phylum level is shown in Supplementary Fig. S19.

**Fig. S19.**
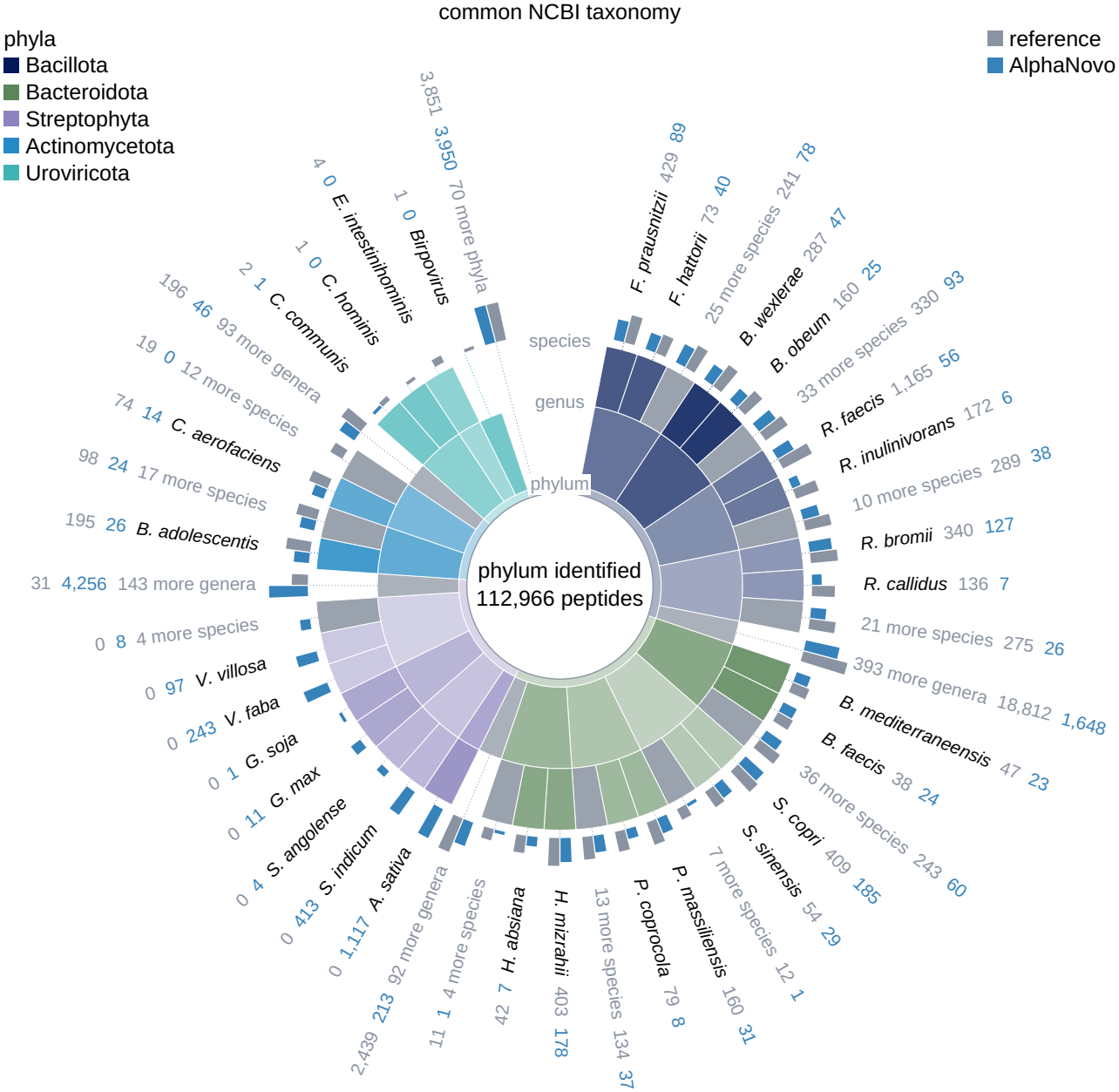
Taxonomic hierarchy of gut metaproteome peptides assigned at phylum level. Distribution of 112,966 distinct I/L-normalized peptides from the pooled expanded search assigned at phylum level by lowest common ancestor of all compatible UniRef100 matches (Fig. 5e). Rings show phylum, genus and species for five displayed phyla (Bacillota, Bacteroidota, Streptophyta, Actinomycetota and Uroviricota), and grey sectors pool the remaining taxa (‘70 more phyla’ and unexpanded lower taxa). Outer bars show leaf-level peptide counts on a log(1 + *n*) scale; rim numbers count distinct expanded-search peptides from reference (grey) and AlphaNovo (blue) entries assigned to each displayed leaf or pooled sector. All searches count PSMs with Percolator probability ≥ 0.99.

##### Genus composition and supplementary attribution

Genus profiles summarize each acquisition by the share of its PSMs assigned to each named genus. We retained peptides with completed UniRef100 comparisons, valid all-hit taxonomy and both a named genus and its positive NCBI taxonomic identifier, then summed every accepted expanded-search target PSM assigned to them by acquisition and genus, without a prevalence or additional confidence threshold. The 56,864 qualifying distinct peptides contributed 527,874 of 2,343,579 accepted PSMs across 48 acquisitions, 16.7–28.9% per acquisition (median 22.7%). For each acquisition *r*, genus counts *c*_*rg*_ were converted to proportions *p*_*rg*_ = *c*_*rg*_*/∑*_*g*_ *c*_*rg*_. *Bray–Curtis distance between two relative profiles is ∑*_*g*_ |*p*_*g*_ − *q*_*g*_|/∑_*g*_*(p*_*g*_ + *q*_*g*_), equivalent to half their L1 distance because each profile sums to one. We retained all 66 technical, 105 preparation, 55 longitudinal and 45 inter-individual acquisition pairs.

A lowest common ancestor places a human peptide that also occurs in other organisms in a broader group. Supplementary Fig. S20f therefore also shows an assignment with human priority, in which a peptide is human if any match supports the supplied human reference, a human UniRef100 lineage or an explicitly human UniRef100 representative, and otherwise keeps its all-hit group. Supplementary Fig. S20b counts a peptide as mapped when UniRef100, UHGP-90, human or cRAP gives a match, even if another comparison is incomplete, and as unmapped only when all four comparisons completed without a hit.

**Fig. S20.**
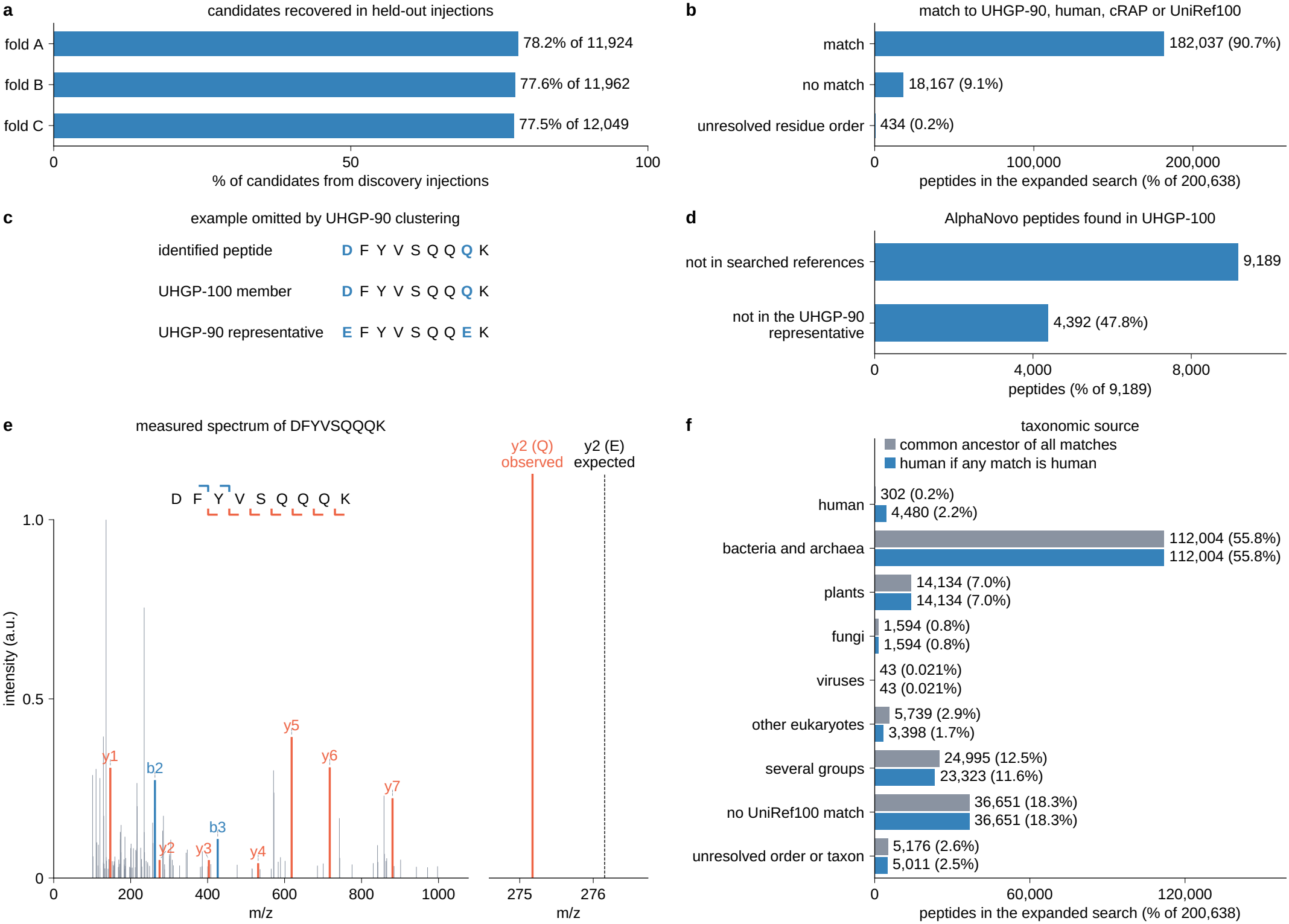
Recovered AlphaNovo candidates include sequence variants omitted by catalogue representatives. **a**, Candidates from the eight discovery injections of each fold, recovered in the search of its four held-out injections (Fig. 5a): an accepted held-out PSM identifies the candidate’s I/L-normalized sequence or differs from it by one isobaric substitution. Percentages are of all candidates per fold; only full-length candidates count as recovered. **b**, Distinct I/L-normalized peptides accepted in the expanded search. Match: the peptide occurs in a UHGP-90, human, cRAP or UniRef100 protein, even if another reference search is incomplete. Unresolved residue order: no match, and the AlphaNovo sequence resolves too few residues in order to search every reference. **c**, DFYVSQQQK, accepted in the pooled expanded search, matches residues 118–126 of the UHGP-100 member MGYG000008498_01143; its UHGP-90 representative MGYG000025434_00520 has E at the two blue positions, so the searched UHGP-90 lacks the peptide. **d**, Among 47,160 peptides assigned to AlphaNovo entries in the pooled expanded search, those found exactly in UHGP-100; each row is a subset of the row above. Not in searched references: the I/L-normalized sequence is absent from every searched reference. Not in the UHGP-90 representative: the UHGP-100 member containing the peptide was clustered under a representative that lacks it. **e**, Spectrum that identified DFYVSQQQK (scan 79445, precursor *m* / *z* 571.7785, 2+), with b (blue) and y (orange) ions marked on the sequence and other measured peaks in grey. Right, the y2 region: the measured y2 matches QK of the identified peptide; the dashed line marks y2 with the representative’s E, where no peak was measured. The representative EFYVSQQEK is also 15 Da heavier than the measured precursor. **f**, Taxonomic source of the same peptides as in **b** by their UniRef100 matches: grey, lowest common ancestor of all matches; blue, human when any match is human, otherwise as grey. Several groups: the matches span more than one group. Unresolved order or taxon: the residue order was too ambiguous to search every match, or the taxonomy was incomplete. Fig. 5 and Supplementary Fig. S19 use the all-match assignment. All searches count PSMs with Percolator probability ≥ 0.99.

### S6 MPNST immunopeptidomics

#### Cell samples

NF1-associated MPNST cell lines ST88-14, ST88-3, NF90-8 and S462 were gifts from the Karen Cichowski laboratory (Brigham and Women’s Hospital) and were supplied for these experiments by the Elledge laboratory. Whole-genome sequencing variant calls confirmed the identity of all four cell lines, including the *NF1* p.Y2285* mutation in S462, and alignment of sequencing reads to the plasmid confirmed full-length proviral integration of the pLenti CMV Puro LUC luciferase construct (w168-1; Addgene #17477) [S30], spanning from the 5′ to the 3′ LTR and encoding firefly luciferase and PuroR, exclusively in the supplied S462 stock. Follow-up with the source laboratory indicated that this stock underwent prior lentiviral transduction with the construct for in vivo bioluminescence imaging. Published studies from the source laboratory do not report transducing S462 with this reporter, but the laboratory used vectors from the same lentiviral series in MPNST studies from 2011 onward [S31, S32]. S462 transduction with pLenti CMV Puro LUC (w168-1) for IVIS imaging is documented in a doctoral thesis from the originating Hamburg laboratory [S33]. Cells were cultured in Dulbecco’s Modified Eagle Medium (DMEM) supplemented with 10% (v/v) fetal bovine serum (Cytiva, SH30088.03), 1 × MEM non-essential amino acids (Gibco, 11140050) and 100 U/ml penicillin–streptomycin (Gibco, 15140122). IFN-γ treatment used 100 ng/ml for 48 h (BioLegend, 570206). Cells were washed once with 1 × Dulbecco’s phosphate-buffered saline (DPBS; Cytiva, SH30028.02), harvested with a cell scraper and resuspended in 100 µl DPBS at 5 ×10^7^ cells/ml for HLA class I immunopeptidomics. Samples were supplied as frozen cell pellets containing approximately 5× 10^6^ cells each. The eight MPNST samples were prepared on a 96-well human cell-line plate (untreated and IFN-γ-treated NF90-8, S462, ST88-14 and ST88-3 in wells C7–C12 and D1–D2). Figure 6 used one HLA DDA run and three HLA DIA runs, repeated measurements of the same sample, per cell line and treatment, except untreated ST88-14 with two DIA runs (23 HLA DIA and 8 HLA DDA runs in total; Methods).

#### Genome sequencing and HLA typing

Genomic DNA was isolated from MPNST cells using the Gentra Puregene Cell Kit (QIAGEN, 158043). Libraries were prepared with the NEBNext Ultra II FS DNA Library Prep Kit for Illumina (NEB, E7805S) according to the manufacturer’s protocol and sequenced on an Illumina NovaSeq X Plus with paired-end 151-nt reads at 30-fold coverage. Cutadapt 5.2 used Phred+33 encoding, NextSeq-specific quality trimming at a threshold of 20 and a minimum read length of 20 nt. The Illumina sequences AGATCGGAAGAGCACACGTCTGAACTCCAGTCA and AGATCGGAAGAGCGTCGTGTAGGGAAAGAGTGT were supplied as 5′ adapters for read 1 and read 2, respectively.

Trimmed reads were aligned to hg38 with BWA-MEM 0.7.18, coordinate-sorted and indexed with SAMtools 1.21, then sorted, deduplicated and indexed with Sambamba 1.0.1. Alignments were retained if they were not flagged as duplicates, had an edit distance (NM tag) ≤2 and mapping quality ≥30. Filtered BAM files were indexed, and read groups were added with GATK 4.6.1.0 AddOrReplaceReadGroups. GATK Mutect2 4.6.1.0 generated unfiltered candidate single-nucleotide variants and small insertions and deletions against hg38 without a matched normal sample, before the downstream variant-proteome filters (Supplementary Methods S6.2).

For HLA class I typing, trimmed reads from each mate were aligned separately to the OptiType HLA DNA reference with BWA-MEM 0.7.18. Mapped reads were extracted with SAMtools 1.21, converted to FASTQ and supplied to OptiType 1.3.1 in DNA mode. The resulting HLA class I allele calls are listed in Supplementary Table S20. ST88-3 and NF90-8 carry HLA-A*02:01, whereas ST88-14 and S462 do not. Of the 34 EpiScan hits matching retained DIA identifications, 32 were detected in ST88-3 or NF90-8, including all 27 hits with NetMHCpan HLA-A*02:01 EL rank *<* 0.5% (Supplementary Data 2).

**Supplementary Table S20.** HLA class I allele calls for the four MPNST cell lines.

| Cell line | HLA-A | HLA-B | HLA-C |
|---|---|---|---|
| ST88-14 | A*02:05, A*02:05 | B*50:01, B*50:01 | C*06:02, C*06:02 |
| ST88-3 | A*02:05, A*02:01 | B*50:01, B*58:01 | C*06:02, C*07:01 |
| NF90-8 | A*24:02, A*02:01 | B*15:01, B*44:02 | C*01:02, C*05:01 |
| S462 | A*29:01, A*01:01 | B*38:01, B*07:05 | C*12:03, C*15:05 |

#### RNA sequencing

RNA was sequenced through the [Plasmidsaurus RNA-seq service](https://plasmidsaurus.com/technical-documentation/rna) using a poly(A)-targeted oligo(dT) protocol for 3′-end counting, with three biological replicates per untreated MPNST cell line (12 samples across ST88-14, ST88-3, NF90-8 and S462) and an Illumina NovaSeq X Plus (20084804) at 30 million reads per sample. In this workflow, mRNA was reverse-transcribed with poly(dT)VN primers incorporating unique molecular identifiers (UMIs), tagmented and amplified with unique dual indices, and sequenced in a forward-stranded, asymmetric paired-end layout yielding approximately 90-nt mRNA reads enriched within approximately the final 400 nt at transcript 3′ ends. STAR 2.7.11b aligned reads to hg38 with GENCODE v42 annotations in two passes, incorporating each sample’s first-pass splice junctions into its second-pass alignment. STAR transcriptome alignments were quantified with RSEM 1.3.1, and gene expression was normalized as counts per million (CPM) rather than TPM or FPKM because 3′-end counting does not scale with transcript length. Genomic alignments were sorted and indexed with SAMtools 1.21, and deepTools bamCoverage generated coverage tracks with counts-per-million normalization and a 1-bp bin size.

#### MPNST HLA ligand isolation

Frozen cell pellets containing approximately 5 × 10^6^ cells were resuspended in 300 µl lysis buffer (50 mM Tris-HCl, pH 8.0, 150 mM NaCl, 0.5% (v/v) Igepal CA-630, 60 mM *n*-octyl-β-D-glucopyranoside and 1 × cOmplete protease inhibitor cocktail; Roche) and kept on ice. For each sample, 120 µl lysate, corresponding to 2 × 10^6^ cells, was transferred to a 96-well plate containing 2 µl in-house benzonase (750 U/µl) per well.

Vendor-biotinylated pan-HLA class I mouse monoclonal antibody (clone W6/32, IgG2a κ, anti-human HLA-A,B,C, purified from ATCC HB-95 hybridoma supernatant; InVivo BioTech Services GmbH, AK3603P, lot AK3603P/03B.4; 10 µg per sample, diluted in PBS) was added, and antibody–HLA complexes were formed overnight at 4 °C with shaking at approximately 2,000 r.p.m. Streptavidin-coated magnetic beads (ReSyn Biosciences; 20 µl per sample) were added and incubated for 2 h at 4 °C.

Beads were washed sequentially with 200 µl of 10 mM Tris-HCl, pH 8.0, and 150 mM NaCl; 100 µl of 10 mM Tris-HCl, pH 8.0, and 450 mM NaCl; and 100 µl of 10 mM Tris-HCl, pH 8.0.

Peptides bound to HLA were eluted with 0.1% (v/v) formic acid (Evosep buffer A) and passed through a filter plate with a molecular weight cutoff of 10 kDa (Merck) to remove the denatured heavy chain and β2-microglobulin. Eluate was collected in two steps of 100 and 50 µl and divided between two Evotips (Evosep; 75 µl each) for separate DIA and DDA acquisition. HLA peptides were analysed intact, without reduction or alkylation.

#### LC–MS instrumentation

HLA peptides were separated on an Evosep Eno system using the Whisper method for 80 samples per day and an Aurora Rapid C18 UHPLC column (5 cm length, 75 µm inner diameter) at 60 °C. Samples were acquired on Orbitrap Astral mass spectrometers (Thermo Fisher Scientific). Peptides were ionized by nano-electrospray using an EASY-Spray source. The mass spectrometers operated in positive-ion mode with a FAIMS Pro Duo interface. FAIMS carrier gas flow was 3.5 l/min, with inner and outer electrode temperatures of 100 °C and 80 °C, respectively. The spray voltage was 1,900 V. Data were acquired with Xcalibur 4.8.56.2 and Tune 2.1.765.17.

#### HLA acquisition settings

For DIA, FAIMS compensation voltages of −20, −40 and −50 V were applied within each acquisition cycle, targeting singly charged peptides at −20 V and doubly charged peptides at the other two voltages. MS1 scans used a resolution of 240,000, a normalized automatic gain control (AGC) target of 500% and a maximum injection time of 50 ms. DIA MS2 scans used variable isolation windows: 24 windows over *m*/*z* 580–1,180 at −20 V and 36 windows over *m*/*z* 380–680 at each of −40 and −50 V. The normalized AGC target was 800%, the maximum injection time was 13 ms per window, and higher-energy collisional dissociation (HCD) used a normalized collision energy of 27%.

For DDA, MS1 scans covered *m*/*z* 400–1,200 at a resolution of 120,000 with a 6-s top-speed cycle. Precursors with charge states 1–3 were selected at a single FAIMS compensation voltage of −40 V. The isolation width was 1.4 Th, the MS2 maximum injection time was 10 ms, and the HCD collision energy was 27%.

#### S6.1 MPNST candidate selection

Exact matching alone would keep predictions that differ from a canonical peptide only in the order of unresolved residues or by a substitution of near-equal mass. To measure how much the bag and isobaric rules remove, we applied each set of rules to the same 45,311 accepted predictions described in the ‘MPNST candidate selection’ section of the Methods, which comprised 25,056 distinct unmodified sequences after I/L normalization. The top prediction of each spectrum was accepted per acquisition at 5% predicted error (see the ‘Confidence head’ section of the Methods, with head-probability cutoffs 0.666–0.750, median 0.719), resulting in 45,311 accepted predictions.

Exact matching excluded 40,357 of the 45,311 accepted spectra, and bag or isobaric matching excluded 1,479 of the remaining 4,954 (29.9%), nearly all through isobaric alternatives (Supplementary Table S22). These rules reduced the appended set from 2,533 to 1,607 peptides, a decrease of 926 (36.6%; Supplementary Table S21). The set selected with all rules omitted 1,008 sequences selected by exact matching alone and included 82 absent from it, which arise when a bag or isobaric match to a non-canonical reference appends the reference spelling instead of the prediction. The DIA overlap column uses one existing expanded library search for all screening rules.

Allowing non-canonical references to resolve anchor bags added 49 candidate sequences compared with requiring every candidate to be fully resolved by fragment evidence. Of these, 24 were identified by DIA as complete sequences after excluding any peptide with a canonical assignment and remained after source screening. The appended FASTA of that comparison contains 1,607 entries, comprising 1,058 unexplained candidates and 549 assignments to non-canonical references (467 first explained by exact matching, 81 by mass-equivalent matching and 1 by anchor matching).

**Supplementary Table S21.** Effect of reference screening on MPNST candidate selection. Counts use the same 45,311 accepted DDA spectra; DIA overlap is measured in the same search with the expanded library.

| Matching rules | Excluded spectra | Selected spectra | Appended peptides | DIA overlap |
|---|---|---|---|---|
| Exact | 40,357 | 4,135 | 2,533 | 787 |
| Exact + bags | 40,437 | 4,124 | 2,527 | 787 |
| Exact + isobaric | 41,849 | 2,972 | 1,608 | 801 |
| All rules | 41,836 | 2,971 | 1,607 | 801 |

Excluded spectra have a canonical or contaminant explanation; selected spectra yield an appended candidate, and the other spectra remain unselected when their prediction has unresolved anchor bags and no reference explanation. With all rules, predictions whose anchor bags are all too short to search skip the isobaric layer, so 14 spectra that isobaric matching alone explains remain unexplained. Nine further spectra from seven predictions remain unexplained because none of their predicted modified forms can be placed on their isobaric reference match. Appended peptides are counted after merging identical sequences; DIA overlap counts complete candidate sequences identified in the same expanded library search, with PEP ≤ 0.01, length ≥ 9 and exclusion of any peptide with a canonical or contaminant assignment. The overlap count is unchanged after adding q value ≤ 0.01.

**Supplementary Table S22.**
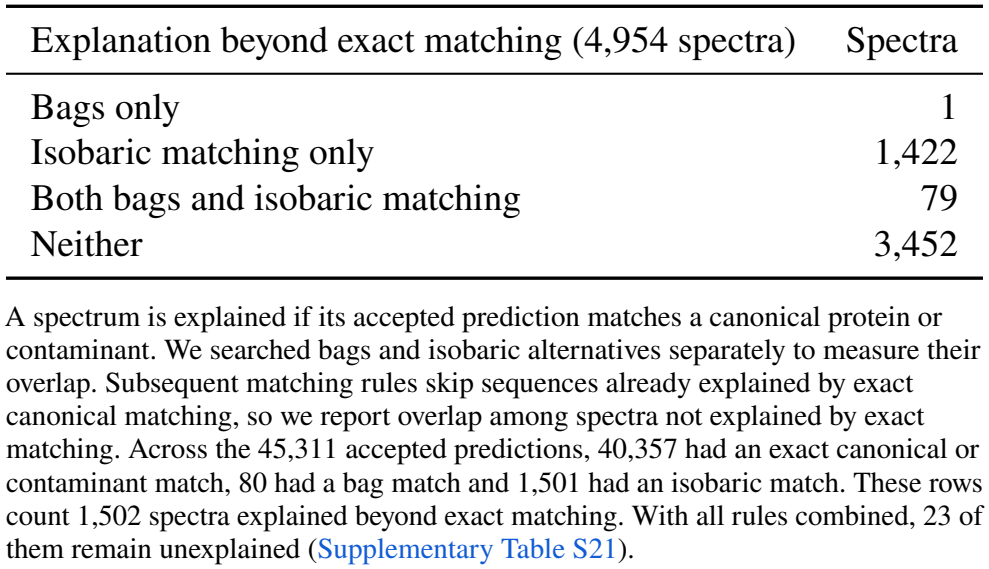
Canonical or contaminant explanations missed by exact matching in 4,954 MPNST spectra. The four rows partition this population.

In the reported search, DIA assigned 818 distinct peptides to appended entries: 801 complete candidate sequences and 17 shorter subsequences. One of the complete candidates matched a canonical protein under the isobaric matching rules and was counted as canonical. A peptide in an HLA eluate need not be human, so these identifications were then screened for non-human sources. Bacterial screening considered all retained full-length UHGP-100 subject hits [S34] assigned to *Phyllobacterium, Bradyrhizobium, Afipia, Microvirga* or *Ralstonia*, using I/L equivalence and up to one mass-equivalent substitution. Bovine and luciferase comparisons allowed up to two mass-equivalent substitutions. The two excluded luciferase peptides were detected only in S462 and matched firefly luciferase exactly after I/L normalization.

These source checks excluded 177 peptides on appended entries from the reported candidate non-canonical population: 161 matched bacterial references, 14 bovine proteins and 2 firefly luciferase. Combining the retained identifications with three peptides assigned only to reference entries and supported by accepted AlphaNovo predictions gave 643 peptides in the final MPNST analysis: 801 + 17 − 1 − 177 + 3 = 643.

#### S6.2 Genome and transcriptome mapping of MPNST peptides

##### MPNST variant and genome mapping

A variant carried by a cell line creates peptides that no reference contains, so we built a variant proteome for each line from its Mutect2 calls with TLOD ≥10, depth ≥10 and allele fraction ≥0.2. GENCODE v42 canonical coding sequences, phase-1 Ribo-seq ORFs and nuORFdb v1.1 ORFs were rebuilt from GRCh38. Alleles aligned to the left were applied singly, in pairs within 45 coding nucleotides and jointly per model, permitting translation after stop loss or frameshift. Matches required I/L equivalence, at most two substitutions, overlap with an altered residue and detection in that cell line. Unaltered explanations took precedence.

The 288 peptides without a protein-reference or variant explanation were matched exactly, after I/L normalization, to six frames of GRCh38 and three frames of GENCODE v42 transcripts. Exact mapping assigned 59 peptides to at least one of these resources, and 229 remained unassigned. To estimate how many such matches arise by chance, each peptide was compared with 1,000 shuffles of all its residues (NumPy PCG64, seed 0), redrawing shuffles that equalled a target or that a screened reference protein explained (Supplementary Table S23). Control sequences were unique across peptides and replicates, and unions counted peptides once.

**Supplementary Table S23.** Exact genome/transcriptome matches among the 288 MPNST peptides without a protein-reference or variant explanation, with composition-preserving shuffled controls.

| Quantity | Value |
|---|---|
| Peptides compared | 288 |
| Peptides matching the genome or transcriptome | 59 |
| Control replicates | 1,000 |
| Control mean matches | 7.81 |
| Control 2.5–97.5% | 3–13 |
| Control maximum | 16 |
| Replicates reaching the observed count | 0 |

Each matching peptide is counted once, and every replicate holds one accepted shuffle per target peptide. Fig. 6a uses these matches for the genome/transcriptome-mapped category.

##### Phase-1 ORF matching

The GENCODE phase-1 catalogue lists 7,264 ORFs whose translation is supported by ribosome profiling [S35], and our peptides matched 98 of them (Fig. 6b). Within the catalogue’s peptide-evidence categories, recovery was 47/607 ORFs in HLA tier 1B, 18/1,045 in HLA tier 2B and 14/80 in Peptidein HLA, with no match among the 122 ORFs with non-HLA evidence only or the 57 Peptidein non-HLA ORFs. The remaining 19 recovered ORFs came from the 5,353 ORFs with no catalogued peptide evidence. Matches allowed I/L equivalence and up to two mass-equivalent substitutions, after excluding canonical and contaminant explanations. We compared all 7,264 catalogue ORFs, without filtering for expression or predicted HLA binding in the four MPNST lines. The 102 peptides recovering these ORFs had one (97 peptides), two (4) or three (1) recorded ORF assignments. After I/L normalization, all 102 peptides matched without substitutions.

#### S6.3 Source-gene RNA support for non-canonical peptides

We used the RSEM gene-level CPM values as provided, without re-normalization. Peptide-to-gene assignments pooled detections across untreated and IFN-γ-treated conditions. We compared three groups: all expressed genes, genes assigned to accepted canonical peptides, and genes with supported source assignments for accepted non-canonical peptides (including out-of-frame ORFs of canonical genes), resolving identifiers against GENCODE v42. Box plots on a logarithmic CPM axis show medians, quartiles and whiskers extending to the most extreme values within 1.5 interquartile ranges. Gene-level CPM cannot resolve source-isoform expression, and the poly(A)-targeted protocol may undercapture non-polyadenylated transcripts. Source-gene RNA support was evaluated for all 643 accepted non-canonical peptides without changing peptide acceptance or classification. A peptide had source-gene RNA support when at least one supported candidate gene had supplied CPM *>* 0 in any of the 12 untreated RNA-seq samples.

**Supplementary Table S24.** Source-gene RNA support among the 643 accepted non-canonical peptides.

| Source-gene RNA status | Peptides |
|---|---|
| At least one expressed source gene | 337 |
| Mapped source genes all have zero CPM | 2 |
| No recorded source enabling gene attribution | 288 |
| Recorded source; gene identifier unresolved | 16 |

Rows count each peptide once and sum to 643. This table records gene assignments for the RNA comparison; translated genome/transcriptome matches without a recorded gene assignment remain unresolved for RNA. For peptides with multiple supported candidate genes, positive CPM for any one gene gives RNA support; the zero-CPM category requires all mapped candidate genes to have zero CPM in every supplied sample.

#### S6.4 EpiScan screen

##### EpiScan cell culture and library construction

HLA-A*02:01-expressing EpiScan 293T cells lacking endogenous HLA class I, TAP1/2, ERAP1/2 and HM13 were described previously [S36]. Cells were cultured in DMEM supplemented with 10% (v/v) fetal bovine serum (Cytiva, SH30088.03), 1 × MEM non-essential amino acids (Gibco, 11140050) and 100 U/ml penicillin–streptomycin (Gibco, 15140122). The 1,704 MPNST peptides nominated from an earlier analysis using AlphaNovo (aligned against three-frame GENCODE transcripts with `darkprofiler`) were screened with three codon-diversified barcodes per peptide as part of a pooled 10,625-peptide lentiviral library (`libHL003`). Oligonucleotides containing the peptide coding sequences and BsmBI restriction sites were cloned into the SwaI-digested pHL084 EpiScan destination vector with the NEBridge BsmBI-v2 Golden Gate Assembly Kit (NEB, E1602L). Products were purified with SPRIselect beads (Beckman Coulter, B23317), electroporated into NEB 10-beta electrocompetent *E. coli* (NEB, C3020K) and purified with the ZymoPURE II Plasmid Midiprep Kit (Zymo Research, D4201). Each peptide was fused to an N-terminal WFDC9 signal peptide, expressed from a UBC promoter and followed by IRES-eGFP-P2A-PuroR for fluorescence detection and selection.

##### EpiScan transduction and sorting

Lentivirus was produced by transfecting Lenti-X 293T cells (Takara, 632180) with the library plasmid, psPAX2 (Addgene, 12260) and pMD2.G (Addgene, 12259). EpiScan cells were transduced at a multiplicity of infection of 0.3 and selected with 1 µg/ml puromycin for 72 h. Cells were harvested by trypsinization six days after transduction; half were retained as input, and half were stained on ice for 1 h with anti-β2-microglobulin–APC (BioLegend, 316312, lot B448111; RRID:AB_10641281; diluted 1:200 in 1× PBS). After two washes with 1 × DPBS, cells were sorted on a Sony MA900. Scatter gates selected the population labelled ‘Live’ and then singlets, followed by an eGFP-positive gate (Supplementary Fig. S21). Within the eGFP-positive population, Bin 1, Bin 2, Bin 3 and Bin 4 selected the top 20%, 10%, 2% and 0.5% of anti-β2-microglobulin–APC signal, respectively. The four populations were sorted separately into six-well plates containing complete DMEM and 5 µg/ml Plasmocin (InvivoGen, ant-mpp). Cells were harvested when each well reached confluence, and genomic DNA was purified with the Gentra Puregene Cell Kit (QIAGEN, 158043). Untransduced HLA-A*02:01-expressing EpiScan 293T cells served as the negative control for the library-expression comparison (Fig. 6g). Post-sort purity was not re-analysed because all sorted cells were expanded and sequenced.

##### EpiScan barcode sequencing and scoring

Sequencing libraries were amplified with IDT primers (Supplementary Table S25). After PCR1 and PCR2, amplification products from input and sorted populations were pooled and sequenced on an Illumina NovaSeq X Plus with single-end 151-nt reads. Cutadapt 5.2 sequentially removed the 5′ flank GTCATGCTGCTTCCGGTCCTAGGG and the 3′ flank TAAGCACGTTACTGGCCGAAGCC. NextSeq-specific quality trimming at threshold 20 was applied during 5′ adapter trimming, and reads lacking either adapter were discarded. Inserts of exactly 33 nt were retained and truncated to their first 20 nt for barcode alignment. Bowtie 1.3.1 aligned these sequences to the barcode reference with up to three mismatches in the 20-nt seed (`-n 3 -l 20 -e 1000 --tryhard --nomaqround --best`). Alignments were converted to BAM, coordinate-sorted and indexed with SAMtools 1.21; SAMtools idxstats supplied per-sample barcode counts. Within each sample, barcode read counts were divided by total mapped reads across all 10,625 library peptides (133,293,484 and 146,592,738 input reads, and 27,739,852–42,328,400 reads per sorted bin across the two replicates). Frequencies of each peptide’s three barcodes were summed within each sample. Individual barcodes occasionally had zero reads, but all 1,704 MPNST peptides had positive summed counts in input and all four bins in both replicates, so scores used no pseudocounts. The weighted log_2_ fold change was calculated as

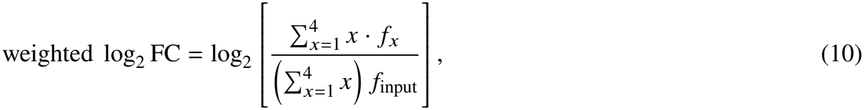

where *f*_*x*_ is the summed peptide frequency in Bin *x* and *f*_input_ is the summed peptide frequency in the input population. Frequencies and scores were calculated in Microsoft Excel. A mean score greater than 0.3 across the two screening replicates defined a positive response.

**Supplementary Table S25.**
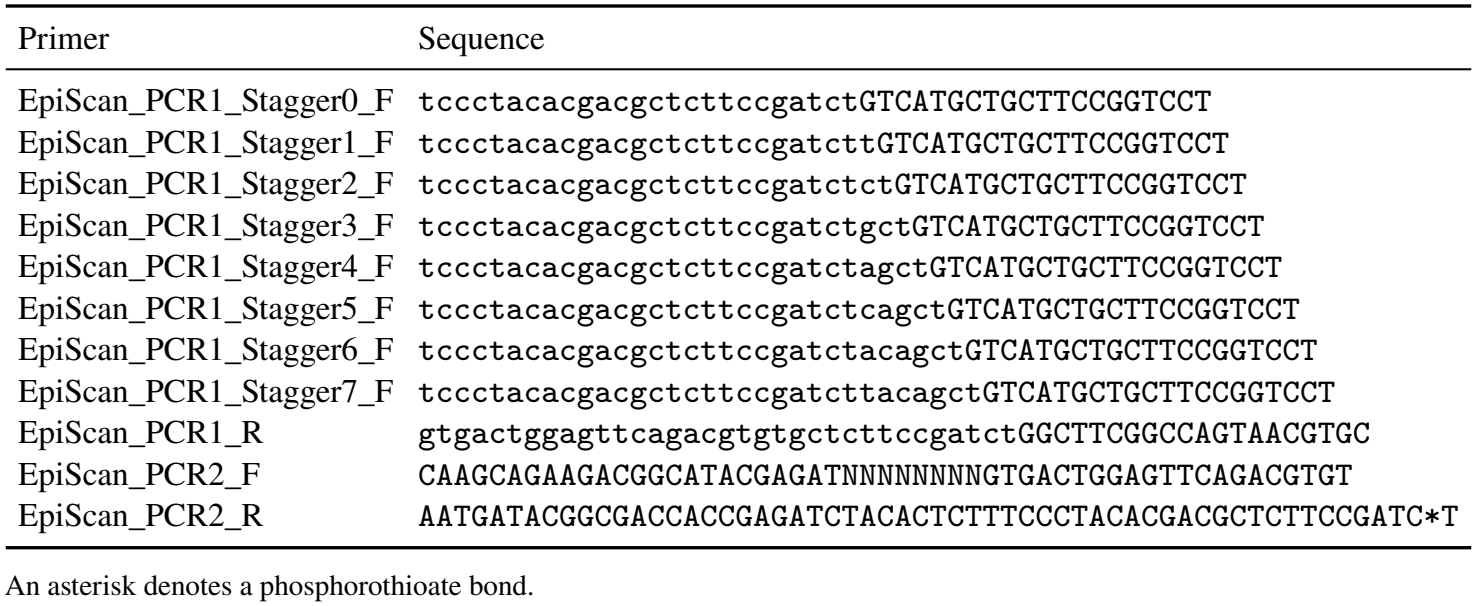
Primers used for EpiScan barcode sequencing, written 5′ to 3′.

##### Synthetic peptide pulsing

`ILWPVEITL` was synthesized by GenScript and dissolved in DMSO at 10 mM. HLA-A*02:01-expressing EpiScan cells were cultured in serum-free DMEM without supplements and pulsed with 100 µM peptide for 24 h. Cells were trypsinized, washed with 1 ×DPBS and stained with anti-β2-microglobulin–APC (BioLegend, 316312; RRID:AB_10641281; diluted 1:200 in 1 × PBS) at room temperature for 30 min. After one DPBS wash, cells were analysed on a Beckman Coulter CytoFLEX LX. Each pulsing experiment used three biological replicates. Scatter gates selected the population labelled ‘Live’ and then singlets for measurement of surface β2-microglobulin (Supplementary Fig. S21). All flow cytometry gating and analysis used FlowJo 10.10.0. The DIA mirror of this peptide uses intensities integrated across chromatograms, with mass errors weighted by intensity across observations and scans. The EpiScan positivity threshold was defined independently of this example.

##### Flow cytometry processing and displays

FlowJo 10.10.0 workspaces defined an FSC-A/SSC-A population gate labelled ‘Live’ without a viability dye, followed by an FSC-A/FSC-H singlet gate. The sorting display also selected events positive for GFP (Supplementary Fig. S21). For this sorting display (Fig. 6f), FlowJo exported 63,201 gated ‘Live’, singlet, GFP-positive events (63.2%) from 100,000 acquired ungated events. The exported data contained two biological replicates per library condition and three biological replicates per condition for peptide pulsing. Flow cytometry replication was defined by the experimental replicate containing each event. Acquisition metadata identified a Sony LE-MA900FP cytometer for the library experiments (acquired with Sony Cell Sorter Software 3.1.2) and a Beckman Coulter CytoFLEX LX for peptide pulsing. Library experiments acquired on the Sony LE-MA900FP recorded scatter, eGFP (FITC-A) and anti-β2-microglobulin (APC-A) channels across 100,000 events for the sorting display and 1,000,000 events per biological replicate for each library condition. Peptide-pulsing experiments acquired on the Beckman Coulter CytoFLEX LX recorded scatter, FITC, PE and anti-β2-microglobulin (APC-A/H) channels across 10,000 events per negative-control replicate and 48,384, 13,975 and 2,762 events across the three `ILWPVEITL` pulsing biological replicates. The acquisition spillover matrix was applied once to the exported fluorescence values. FlowKit 1.3.2 reproduced the workspace transformations. GFP used a biexponential scale with width −10, zero negative decades, five positive decades and maximum 10^6^. APC used a logarithmic scale starting at 10, spanning four decades for the library experiments and six for pulsing.

Histograms used 256 bins of equal width in transformed coordinates. Display curves were smoothed with a Gaussian kernel of standard deviation 0.05 log_10_ intensity units, truncated at four standard deviations and reflected at the display boundaries. All conditions and replicates used the same bandwidth, and each curve was normalized to its own maximum. Events below and above the display range are counted in Supplementary Table S27.

The two-dimensional density calculation used a 256 ×256 grid, Gaussian smoothing with a standard deviation of one bin, contours enclosing 10–90% of integrated density in 10% increments and points outside the outer contour. For the library sorting view in Fig. 6f, the contours and exterior points were placed on the axes of the original sorter display by monotone cubic registration of the workspace GFP biexponential transform to its labelled ticks (10^0^, 10^3^, 10^4^, 10^5^ and 10^6^), separately for each axis. The four gate outlines were traced from the vector paths of that display, so they show where the gates lay on the display, not numerical sorter thresholds.

**Fig. S21.**
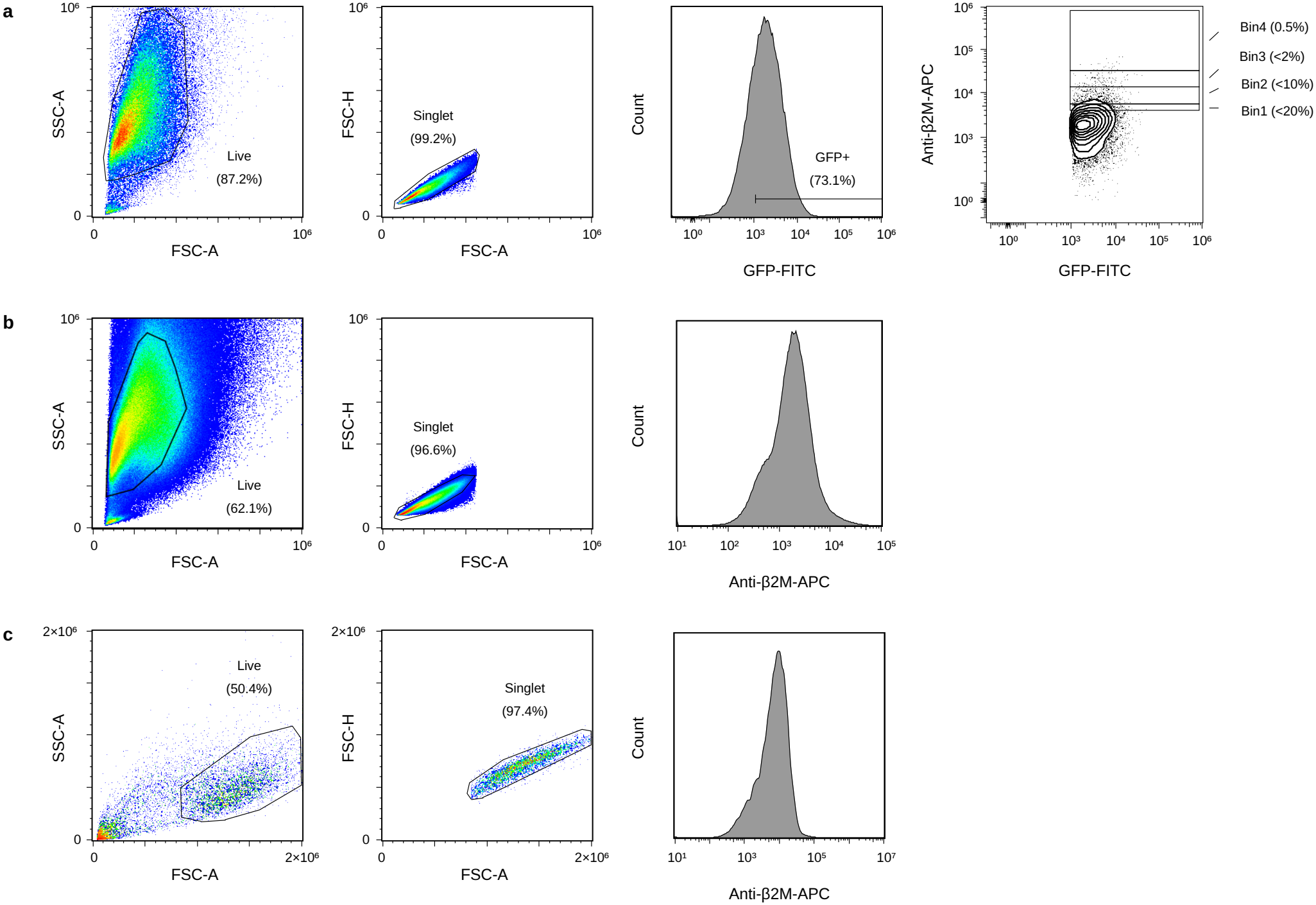
Flow cytometry gating for EpiScan library expression and peptide pulsing. **a**, Sequential scatter-gated ‘Live’ and singlet selection, GFP-positive selection and the original library-sorting display corresponding to Fig. 6f. **b**, Scatter-gated ‘Live’ and singlet selection and a representative anti-β2-microglobulin (β2M)–APC histogram for the library-expression comparison in Fig. 6g. **c**, Scatter-gated ‘Live’ and singlet selection and a representative anti-β2M–APC histogram for the peptide-pulsing comparison in Fig. 6k. Representative gating plots and sorting bin annotations are preserved from the experimental analysis. Percentages beside population gates use the preceding parent population as the denominator; sorting bins selected the top 20%, 10%, 2% and 0.5% of β2M signal within the GFP-positive population. The reproduced histograms in Fig. 6g,k contain all supplied replicates. FSC, forward scatter; SSC, side scatter; A, area; H, height; GFP, green fluorescent protein; FITC, fluorescein isothiocyanate; APC, allophycocyanin.

##### EpiScan sequence motifs

The sequence logo followed the Kullback–Leibler representation of Seq2Logo [S37], implemented in Python. We calculated background frequencies *q*_*a*_ by pooling residue counts across all 1,704 MPNST peptides, including hits and non-hits. We retained isoleucine and leucine as distinct residues throughout counting, clustering and frequency estimation. Positive peptides were separated by length and processed in order of screening rank. Hobohm1 clustering assigned each unassigned peptide to the first representative with sequence identity *>* 0.63. Each peptide was weighted by the reciprocal of its cluster size.

Weighted position frequencies *p*_*ia*_ were calculated without pseudocounts. Information content is *D*_*i*_ = ∑_*a*_ *p*_*ia*_ log_2_(*p*_*ia*_/*q*_*a*_), with signed letter heights *D*_*i*_ *p*_*ia*_ sign [log_2_ (*p*_*ia*_/*q*_*a*_)] . Unobserved residues have zero contribution and height. Fig. 6j shows the 78 EpiScan 9-mer hits with this background and weighting.

##### EpiScan subset accounting

The EpiScan comparison asked which peptides detected in MPNST also stabilized HLA-A*02:01 in the engineered assay. Of 1,704 encoded sequences, 808 met the MPNST-support and canonical-exclusion criteria. We compared these sequences with the retained candidate non-canonical DIA population using I/L normalization and up to two isobaric substitutions. Assay sequences with bacterial, bovine or luciferase matches were excluded from the overlap even when another retained DIA sequence had equivalent mass, preventing a non-human source match from re-entering the human candidate set through mass equivalence. This left 338 DIA-compatible assay sequences, of which 34 gave positive responses under the mean weighted log_2_ fold-change *>* 0.3 criterion. Sequence identity is reported in Supplementary Table S26, and replicate responses are shown in Supplementary Fig. S22b. Supplementary Data 2 contains per-barcode read counts and frequencies for all 1,704 MPNST peptides together with per-sequence responses, predictions and compatible DIA assignments for the 338 matched sequences.

**Supplementary Table S26.** Sequence identity between screened EpiScan peptides and DIA assignments.

| Match to a DIA assignment | Screened | Positive | Non-positive |
|---|---|---|---|
| Identical after I/L normalization | 296 | 29 | 267 |
| Other isobaric substitutions only | 42 | 5 | 37 |
| Total | 338 | 34 | 304 |

Rows partition the screened sequences, retaining the original assay classifications. Each screened sequence had exactly one compatible DIA assignment. I/L identity treats isoleucine and leucine as equivalent. The five isobaric-only positive sequences are KQLDMQLFV, TVMEVTHDL, YLIDPVKGREL, KMFEMGPVFTL and ERVDPNIQA; these matches leave sequence identity unresolved.

##### Interpretation of the screen

The MPNST peptides were eluted from all HLA class I alleles of four cell lines (Supplementary Table S20), whereas EpiScan tested stabilization of HLA-A*02:01 alone in engineered cells. A peptide presented by another allele gives no response, so the 34 positive responses among 338 sequences measure neither identification accuracy nor assay sensitivity. EpiScan also does not test whether a sequence is generated from its proposed native source or recognized by T cells [S36].

##### Predicted HLA-A*02:01 compatibility

If a positive response reports binding to HLA-A*02:01, positive sequences should be predicted ligands of this allele. Among the 338 screened peptides matching retained DIA identifications, positive and non-positive responses had median NetMHCpan EL ranks of 0.055% and 14.6% (Supplementary Fig. S22), and 0.050% for the 29 positive and 14.4% for the 267 non-positive responses of the I/L-identical subset. Predictions used the encoded sequences without a rank cutoff and did not change assay classifications or MS identifications. We ranked all 1,704 MPNST peptides by their mean EpiScan response (Fig. 6h). NetMHCpan 4.2b in EL presentation mode [S18] assigned HLA-A*02:01 percentile ranks to the 1,693 encoded peptides with at least eight residues. The 11 seven-residue peptides had no EL rank. We classified EL ranks below 0.5% as strong predictions and compared hit rates for strong and weaker predictions among all scored peptides and among the 338 DIA matches. We ranked the 51 DIA matches with strong predictions by their mean EpiScan response (Fig. 6i).

**Fig. S22.**
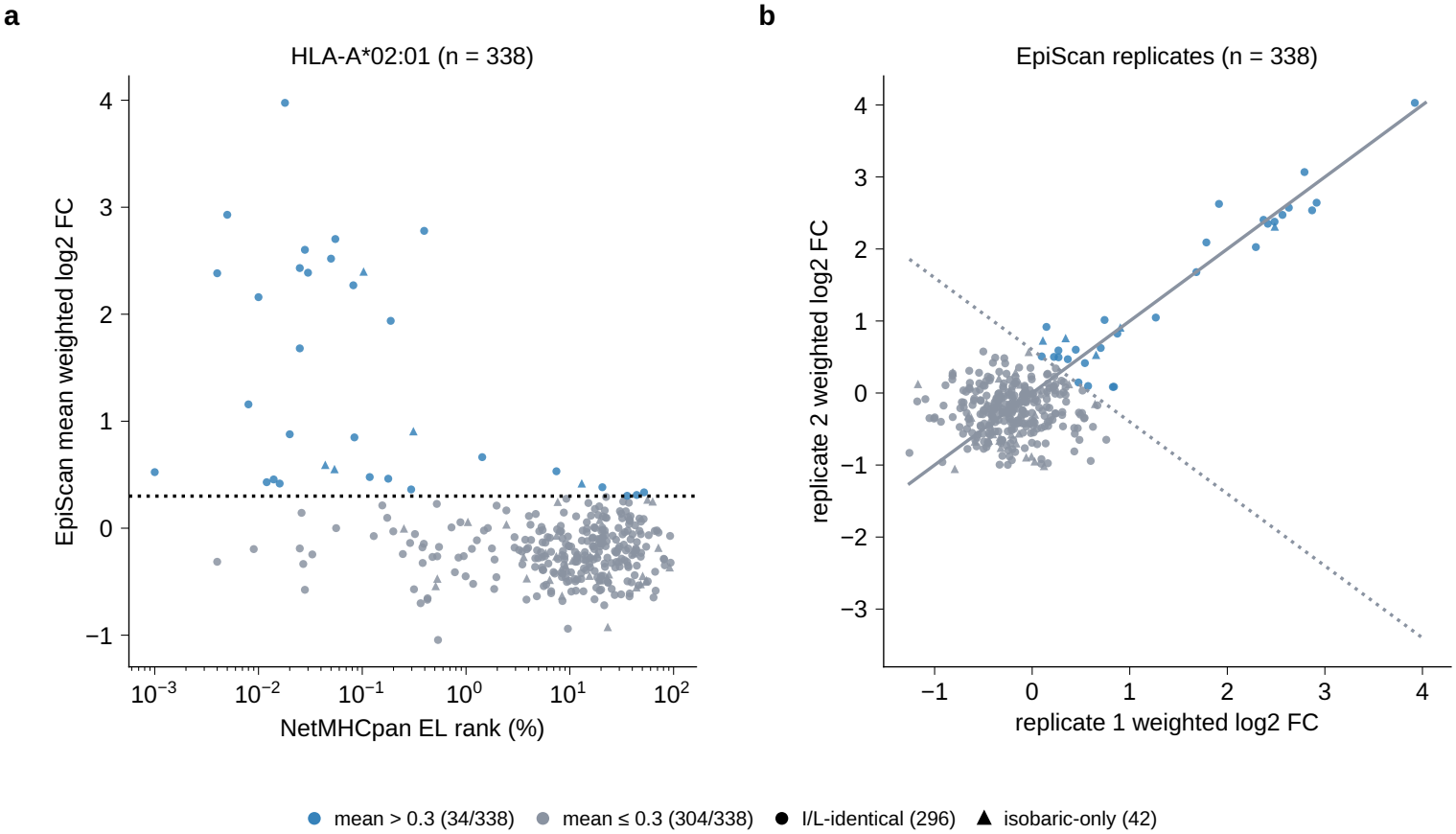
Predicted HLA-A*02:01 presentation and EpiScan responses. **a**, Mean EpiScan response versus NetMHCpan 4.2b eluted-ligand (EL) percentile rank for the 338 screened peptides matching retained non-canonical DIA identifications. Lower ranks indicate stronger predicted presentation (logarithmic scale). The 34 EpiScan enrichment hits had a median EL rank of 0.055%, compared with 14.6% for the 304 peptides that lacked enrichment. **b**, Weighted log_2_ fold changes (FC) in the two biological replicates. The solid line marks equal responses. In **a**,**b**, dotted lines separate hits (blue, mean weighted log_2_ fold change *>* 0.3) from other peptides (grey). Circles mark 296 peptides identical to the DIA assignment after I/L normalization and triangles mark 42 requiring additional isobaric substitutions. Predictions used the encoded sequences, retaining isoleucine and leucine as distinct residues. Supplementary Data 2 lists the responses, predictions and DIA assignments.

#### S6.5 Flow cytometry population and display counts

**Supplementary Table S27.**
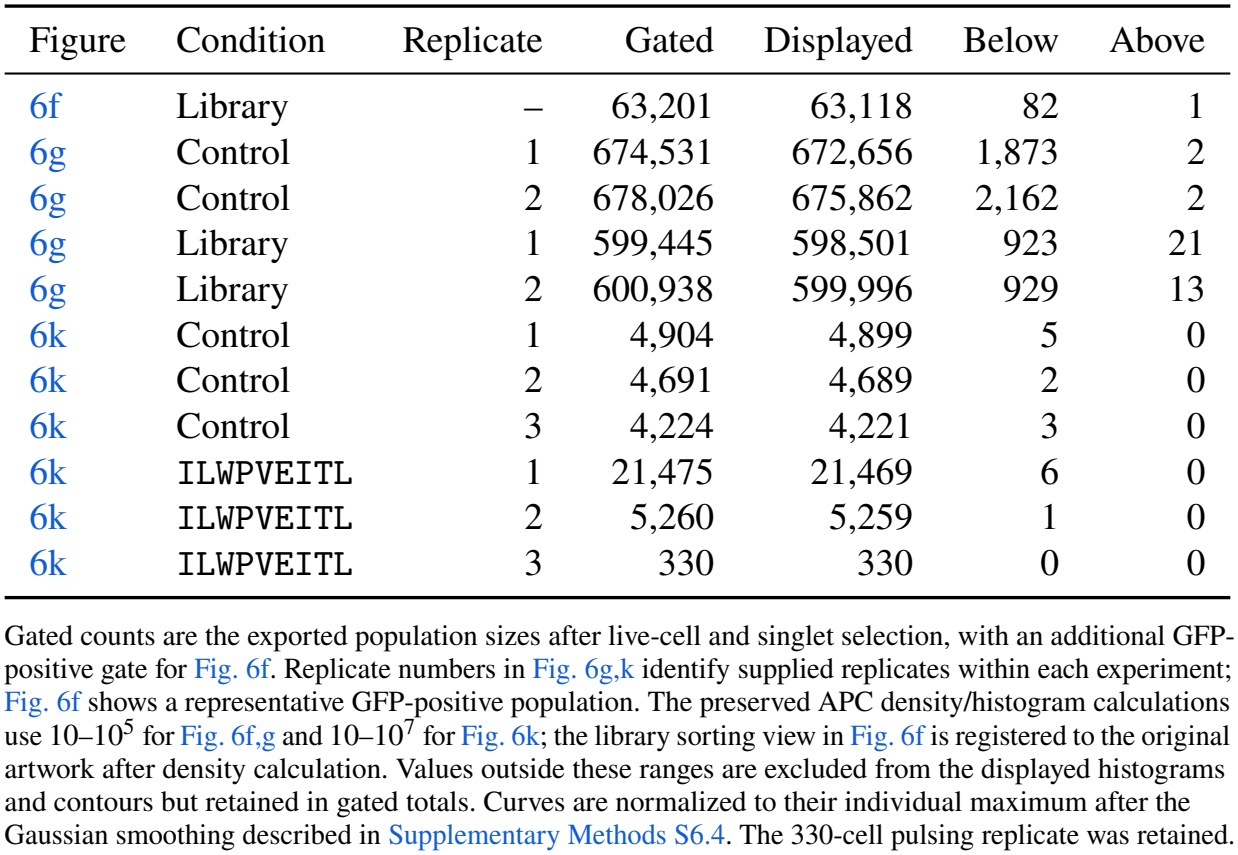
Gated cell counts and events within the anti-β2M–APC display range.

