## Supplementary material for "Revealing the hidden proteome with AlphaNovo": README.md

# Supplementary Data 1

Plasma peptide attribution, donor repertoire evidence and search controls for the 18-donor cohort.

- `peptide_results.tsv` lists each peptide's assigned source category and framework support.
- `variant_and_isoform_peptides.tsv` lists the peptides assigned to variants and isoforms of reference proteins, with the recorded substitution of each variant.
- `framework_sequences.tsv` lists framework records and the number of peptides matched to each record, including counts by support tier.
- `peptide_framework_associations.tsv` lists the individual links between peptides and framework records. A peptide can be associated with multiple records.
- `donor_evidence.tsv` records peptide detection in each donor's plasma and direct support in the donor's repertoire. Read counts from `sequence_aa` and `sequence_alignment_aa` can include the same reads and should not be summed. Blank support fields indicate no recorded match.
- `framework_library_by_donor.tsv` reports the distinct framework sequences and ordered flank pairs searched for each donor and in the shared NCBI human immunoglobulin frameworks.
- `framework_match_rates.tsv` reports observed counts and rates by support tier and match type for comparisons against each plasma donor's repertoire together with the shared NCBI frameworks. Chance-hit rates are the mean rates across 200 peptide-sequence shuffles. The table includes pointwise shuffle intervals.
- `plasma_entrapment_counts.tsv` reports pooled eligible target–control pairs and the distinct target and shuffled control peptides observed in the plasma DIA search.
