## Supplementary material for "Revealing the hidden proteome with AlphaNovo": README.md

# Supplementary Data 2

EpiScan barcode read counts, library-normalized frequencies, per-sequence presentation responses, NetMHCpan 4.2b predictions and DIA sequence correspondences for the MPNST screen.

- `episcan_barcode_count_frequency.xlsx` contains per-barcode mapped read counts (`EpiScan Count (MPNST)`) and library-normalized frequencies (`EpiScan Frequency (MPNST)`) for all 1,704 screened MPNST peptides (5,112 barcodes; three codon-diversified barcodes per peptide) across input and sorted Bins 1–4 in two biological screening replicates split at lentiviral transduction. The `Total Reads` row in the count sheet gives total mapped reads across the full pooled 10,625-peptide library (`libHL003`) in each sample; each frequency equals the barcode read count divided by that sample total. Summing the three barcode frequencies per peptide in each sample without pseudocounts and computing `log2((1*f_1 + 2*f_2 + 3*f_3 + 4*f_4) / (10 * f_input))` yields the per-replicate weighted log2 fold changes.
- `episcan_binding.xlsx` contains three sheets summarizing the 338 screened sequences compatible with retained non-canonical MPNST DIA identifications: `screened_peptides`, `MS_correspondence` and `descriptive_summary`.
- `screened_peptides.tsv`, `screened_to_DIA.tsv` and `group_summary.tsv` provide the same three tables as tab-separated text.
