## Supplementary material for "Revealing the hidden proteome with AlphaNovo": README.md

# Supplementary Data 3: ProteoBench source data

- `denovo.csv`: full-precision comparison metrics for the nine methods in Supplementary Fig. S13 and Supplementary Table S8, ordered by AUC. An empty version field means no software version is reported.
- `precision_coverage.csv`: plotted native curve points; `point` preserves their order within each method.

Precision, recall and coverage are fractions. Recall and coverage use all 779,879 reference spectra; precision uses retained predictions.
The reported AUC values are native statistics computed before curve downsampling; integrating the stored display points need not reproduce them exactly.

AlphaNovo and XuanjiNovo were scored locally with the official ProteoBench DDA-HCD module (commit `cdbbe55`) on the same spectra. The AlphaNovo model described here uses the canonical initial-pyroglutamine annotation. Four of its first candidates place an N-terminal modification after a residue or a residue after a C-terminal modification; they have no ProForma form and were not reported, so their spectra count as unidentified. XuanjiNovo reports no per-residue scores, so ProteoBench assigns its peptide score to every residue. The other seven results retain the public submissions downloaded on 3 October 2026 from the [pinned ProteoBench snapshot](https://github.com/Proteobot/Results_denovo_lfq_DDA_HCD/tree/6d6e1dab90293ebe37d57880968e16d929c16687).
