## Supplementary material for "Revealing the hidden proteome with AlphaNovo": README.md

# Supplementary Data 4: sequencing benchmark source data

These tables support Figure 2, the modification benchmark and the supplementary
InstaNovo checkpoint comparison.
The completed comparison includes RNoVA's native modification discovery and
sequencing workflow, with the UniMod token-lookup compatibility fix described in
Supplementary Methods.

## Species

`species/metrics.csv` contains per-model, per-species mass-matching metrics.
`species/bootstrap_summary.csv` supplies the point estimates and 95% intervals
from 5,000 paired peptide-backbone bootstrap replicates.
`species/nontryptic_pooled_bootstrap.csv` supplies the corresponding pooled
non-tryptic estimates. The four species comprise 45,572 reference PSMs from
45,562 unique spectra: 18,820 non-tryptic, 13,345 phospho-enriched and 13,407
tryptic PSMs. These are the search identifications without a decoy flag and with
a search probability of at least 0.99. In the bootstrap tables, `n_psms` counts reference PSMs and
`n_spectra` unique spectra.

The Figure 2 species source tables contain fourteen model variants; the figure
displays twelve, omitting the earlier InstaNovo and first-generation HelixNovo variants. `AlphaNovo-head`
holds AlphaNovo's predictions ranked by the calibrated confidence head instead of the beam score, so its
recall and precision without a score cutoff equal AlphaNovo's. Recall uses all reference
PSMs; precision uses PSMs with emitted predictions. Each metric entry
represents one model, species or pooled regime, and endpoint. Repeated endpoints
are not additional spectra. Backbone-balanced sensitivity estimates are distinct
from the primary spectrum-weighted estimates. This is the four-species holdout,
separate from the nine-species control with retained training overlaps.

`species/curves.csv` contains the measured precision--coverage and
precision--recall curves, with 13,375 confidence-threshold points across three
regimes and twelve displayed models. Each entry is a threshold point, not an
additional spectrum. Interval limits and bootstrap-support fractions are retained;
missing limits denote unsupported tails. `species/curve_populations.csv` records
the PSM denominators, the species pooled in each regime and the bootstrap settings
for these curves.

## HLA

The `hla/` tables contain distinct reference-backbone recovery, spectrum-level
metrics by peptide length, and the associated labelled-spectrum denominators.
`hla1` and `hla2` denote class I and class II from PXD006939 after training-sequence
exclusion and a PSM probability above 0.99. The plotted class I analysis uses lengths 8–11 (44,974 labelled
spectra; 11,989 distinct backbones). The class II analysis uses 66,139 labelled
spectra and 15,329 distinct backbones. The full class I holdout before the plotted
length restriction contains 49,444 labelled spectra.

Backbone recovery requires at least one completely mass-matched prediction on a
labelled spectrum of that backbone. The legacy `gt_peptides` and
`correctly_assigned_unique_peptides` columns count distinct I/L-normalized
reference backbones. In the length tables, `n_labeled`, `n_predicted` and
`n_matched` count labelled spectra, spectra with predictions and correctly matched
spectra; `peptide_recall` and `peptide_precision` are the plotted recall and
precision. These HLA exports cover thirteen variants, of which eleven are displayed
in Figure 2; model names follow the species tables.

`hla/motif_summary.csv` records the paired spectrum counts, exclusions and
information-content-weighted motif similarities for the four displayed alleles.
`hla/motif_positions.csv` contains the plotted amino-acid frequencies and heights
in bits for search and AlphaNovo observations. Class II positions are relative to
the nine-residue core, with three positions on either flank; gaps do not
contribute to the residue distribution. I and L are combined as L. These motif
populations are paired spectrum observations, not distinct-peptide counts.

## Model vocabularies

- `vocabularies/model_vocabulary_summary.tsv` describes the alphabets used by the eleven general-purpose models and two PTM specialists. A modification token is a distinct decoder output that represents a modification. A site-specific entry identifies one modification at one residue or terminal site. Named types count distinct single modifications across sites, using AlphaBase/UniMod names. RNoVA selects up to ten UniMod candidates per dataset or pool.
- `vocabularies/alphanovo_modifications.tsv` lists all 165 site-specific entries in the AlphaNovo model described here, with their mass shifts and SMILES equivalences. The 87 named modifications use 163 distinct modification tokens. Two entries with equivalent SMILES representations, deamidated Asn and Gln, use the ordinary Asp and Glu tokens, respectively.
- `vocabularies/comparator_modification_tokens.tsv` gives the spelling, mass and site rule of each fixed-vocabulary comparator token for a modification. A compound token for N-terminal carbamylation plus ammonia loss (+25.980 Da) counts as one token. The table records it separately from single named types and preserves each model’s site rule. The π-PrimeNovo-PTM token `B` encodes a phosphorylation mass shift (+79.966331 Da) without specifying a residue. For ModaNovo, Gln-to-pyro-Glu and N-terminal ammonia loss count as distinct named types.

## Modifications

The sampled benchmark has 75 overlapping reference modification groups and
137,527 spectrum-group appearances, after excluding 177 appearances from
acquisitions without isolation widths and counting 2,638 repeated labels of the
same spectrum, peptide, modifications and sites within a group once. A physical
spectrum can occur in several groups. These appearances represent 112,381
distinct physical spectra. RNoVA's predictions come from its shared discovery run
over the 112,039 known-charge spectra sampled before these exclusions. The 706
unknown-charge spectrum-group appearances remain recall misses in every model's
full denominator.

The 58 groups with at least 200 labelled spectra together
contain 136,618 spectrum-group appearances. AlphaNovo's median peptide mass
recall across these groups is 68.8709652590%, and it has the highest recall in
each of them. This evaluates modifications supported by its fixed
vocabulary. RNoVA performs discovery on the mixed population before predictions
are assigned to reference groups for scoring.

- `ptm/plotted_metrics.csv`: recall and precision for the thirteen displayed model
  variants and 58 displayed groups, with counts and interval-availability status.
- `ptm/capabilities.csv`: fixed-vocabulary, mass-only, open-discovery or unsupported
  decoding conditions for each displayed model and group. Capability does not
  establish that a modification was discovered or correctly sequenced.
- `ptm/bootstrap_summary.csv`: point estimates, 95% interval limits and
  backbone-balanced sensitivity estimates for all thirteen scored variants and
  75 groups, from 5,000 paired peptide-backbone bootstrap replicates.
- `ptm/estimand_sensitivity.csv`: the plotted groups under spectrum weighting
  and equal-backbone weighting; `estimand` identifies the calculation.
- `ptm/all_groups_metrics.csv`: residue- and peptide-level mass metrics for all
  thirteen scored variants and 75 groups.

`n_psms` and the legacy `psms_emitted` column count labelled reference PSMs
within a modification group, and `n_spectra` in `ptm/bootstrap_summary.csv`
counts labelled spectra; they differ only in `crotonyl_k`, where one spectrum
carries two reference peptides. `n_backbones` counts distinct I/L-normalized
reference backbones in that group. These counts must not be
summed across models, metrics or overlapping groups to obtain a unique-spectrum
count. Missing confidence intervals retain their explicit status and are not
interpreted as zero-width intervals. Peptide precision uses emitted predictions;
recall uses the full labelled population, including native omissions.

The three `ptm_training_support*` tables support the training-association figure.
The census covers the 117,801,015 training records of the AlphaNovo model described here.
Its legacy `training_psms` column counts training records;
`training_unique_sequences` counts distinct unmodified backbones.
Training counts and current recall match one-to-one by group and modification
label. Descriptive Spearman correlations are 0.6040481098 for training records
and 0.6779968624 for distinct backbones. Modification groups overlap, and this
census does not establish complete checkpoint-linked training history.

## InstaNovo checkpoint comparison

`instanovo/checkpoint_comparison.csv` supports Supplementary Table S5. Its 36 metric
records cover two checkpoints, nine benchmark conditions and two peptide endpoints.
`n_spectra` counts labelled reference spectra; the conditions share some spectra and
must not be summed. `point`, `ci_low` and `ci_high` are fractions; the manuscript
renders them as percentages. Precision uses emitted predictions among those
reference spectra, rather than all blind native HLA acquisition spectra.

Absolute intervals use 5,000 peptide-backbone bootstrap replicates (seed 42).
No paired HLA difference interval is reported. Interval limits are absolute
backbone-bootstrap estimates; species and
nine-species comparisons used shared draws across checkpoints.
The strict nine-species condition has 7,169 spectra after the predefined recorded
training/validation sequence exclusions, including the InstaNovo phospho corpus;
it does not establish complete checkpoint-specific training independence.
The HLA records were recomputed on the re-searched PXD006939 references.

Native spectra, checkpoints, predictions and full execution configurations remain
with the upstream benchmark analysis rather than in these manuscript source data.
