## Supplementary material for "Revealing the hidden proteome with AlphaNovo": README.md

# Supplementary Data 5: public training datasets

`training_datasets.tsv` lists the public datasets whose spectra were re-searched to label training spectra, in addition
to the MetaPTCM projects described in the MetaPTCM publication. It has one row for each of 589 deposits, 557 in
ProteomeXchange, 31 in MassIVE and one on figshare. Together they contribute 70,006,385 labelled training spectra.

## Columns

- `accession`: the ProteomeXchange (PXD) or MassIVE (MSV) identifier, or the DOI of the figshare deposit.
- `repository`: ProteomeXchange, MassIVE or figshare.
- `title`: the dataset title in the repository record.
- `publication_doi` and `publication_pmid`: the publication that describes the dataset, from the repository record or
  from Europe PMC. Several entries are separated by "; ".
- `data_types`: the kinds of peptides the dataset contributed, as described below. A dataset with several kinds lists
  each of them, separated by "; ".
- `acquisition`: DDA, DIA or both. DDA+ marks deposits whose data-dependent spectra were also re-searched in MSFragger's
  DDA+ mode for chimeric spectra.
- `search`: the search engine and the false discovery rate threshold of each search that labelled spectra from the
  dataset.
- `runs`: the number of raw files that contributed training spectra.
- `training_spectra`: the number of labelled spectra in the training split. Spectra predicted for these peptides and
  added to the training set are not counted.

## Data types

The data type of each raw file follows from the search that labelled it.

- `tryptic`: searched with trypsin, alone or combined with Lys-C.
- `non-tryptic, other protease`: searched with any other enzyme or enzyme combination, for example chymotrypsin, Glu-C
  or Asp-N.
- `HLA class I` and `HLA class II`: searched without enzyme specificity for HLA ligands. Dedicated immunopeptidomics
  searches set the class directly. Other searches without enzyme specificity count as class I when they allow at most
  16 residues, and longer searches take the class from the dataset description in the repository record. Two
  exceptions apply. Searches against the MSP-MS peptide library count as non-specific, and PXD031812, a synthetic
  library of predicted class I and class II epitopes of 9, 10 and 15 residues, counts as both classes.
- `non-tryptic, non-specific`: searched without enzyme specificity in samples without HLA enrichment, such as
  endogenous peptidomes, protease substrate profiling with the 14-residue MSP-MS peptide library, or antibody digests.

Data-independent acquisitions take the data type of their spectral library. The libraries were predicted for tryptic and
other enzymatic digests and for HLA class I ligands, and built from the raw files for HLA class II. Synthetic peptide
pools take the type of their pool. Over the 589 deposits, 129 contributed HLA class I ligands, 77 HLA class II ligands,
158 non-tryptic peptides outside HLA and 321 tryptic peptides. Of the 158, 52 contributed peptides from other proteases
and 117 from non-specific digestion, and 11 contributed both. The groups overlap because 95 deposits contributed to more
than one of them.

## Searches

- `MSFragger, 1% PSM and peptide FDR` and `MSFragger, 1% PSM, peptide and protein FDR`: MSFragger in FragPipe with each
  deposit's sequence database, enzyme, peptide length range and modifications, filtered by Philosopher.
- `MSFragger, 3% PSM FDR`: immunopeptidomes of 29 deposits searched without enzyme specificity at 8 to 15 residues and
  charges 1 to 4 for class I and at 9 to 25 or 9 to 30 residues and charges 2 to 5 for class II.
- `MSFragger DDA+, 1% PSM FDR`: chimeric spectra of eight deposits re-searched in DDA+ mode.
- `DIA-NN 2.3.2, 1% run-level precursor q-value`: data-independent acquisitions of 25 deposits.

The synthetic peptide pools of MSV000092456 were each searched against the sequences of their pool.
